# MetaLM: A Specialized Large Language Model and Agentic System for Generating and Executing Metagenomic Pipelines

**DOI:** 10.64898/2026.12.15.774124

**Authors:** Genereux Akotenou, Youssef Lamrabi, Achraf El Allali

**Affiliations:** Bioinformatics Laboratory, College of Computing, University Mohammed VI Polytechnic, Lot 660, Hay Moulay Rachid, Ben Guerir, 43150, Morocco

**Keywords:** Metagenomics, Agentic AI, Domain Fine-tuning, Large Language Models, Bioinformatics Automation, Pipeline Generation, Instruction Tuning, Knowledge Distillation

## Abstract

**Background:** Metagenomic analysis requires specialized knowledge to select tools, configure parameters, coordinate computational workflows, and interpret biological results. Large language model agents offer a means of translating natural-language research objectives into executable analyses. We investigated whether metagenomics-specific instruction tuning can support this process when combined with structured execution and validation.

**Results:** We developed MetaGen-Inst, a curated dataset of 45,156 instruction–response records and used it to create MetaLM, an 8-billion-parameter language model adapted from Apertus. Using MetaLM as the reasoning engine, we developed MetaLM-Agent, a framework integrating workflow planning, tool use, output inspection, iterative error correction, and reproducible cohort-scale execution. On an independent 240-question metagenomics benchmark, MetaLM achieved a ROUGE-L score of 0.2398 and a BERTScore of 0.8690, compared with 0.1291 and 0.8246 for untuned Apertus. Multi-judge evaluation yielded an average score of 3.57/5, exceeding the evaluated general-purpose 8-billion-parameter baselines. We assessed end-to-end performance through independent reanalysis of three published studies. Across five gut-metagenome cohorts comprising 184 samples, MetaLM-Agent recovered the reported direction and significance classification of case–control resistome associations. In genome-resolved analyses of five anammox enrichment cultures, three independent runs each recovered all 14 published metagenome-assembled genomes at ≥99% average nucleotide identity and reproduced the published abundance ranking and key nitrogen-metabolism gene patterns. In long-read analyses of 50 stool libraries from 25 individuals, three independent runs each recovered all 12 reported resistance-gene variants, with genomic localization matching the published assignments for 11 variants. Exploratory comparisons across nine model–prompt configurations held the agent framework constant while varying the reasoning model and prompt detail. With detailed analytical instructions, MetaLM, untuned Apertus, and a frontier model each reproduced the anammox study. With objective-only prompts, MetaLM reproduced the principal findings of both the anammox and long-read studies.

**Conclusions:** MetaLM-Agent translates natural-language objectives into executed metagenomic workflows across short-read profiling, genome reconstruction, and long-read resistance analysis. These results support domain-specialized language models as components of agentic metagenomic analysis. The openly available instruction dataset, model adapters, and execution framework provide resources for reproducible analysis and further methodological development.

## 1 Introduction

Metagenomics has fundamentally transformed microbial ecology by enabling the sequencing and analysis of genetic material directly extracted from environmental samples such as soil, water, or the human gut without prior cultivation, thereby providing unprecedented access to the genomic blueprints of organisms that have resisted laboratory isolation [1]. The rapid democratisation of next-generation sequencing technologies has driven an exponential increase in metagenomic data: the number of metagenomics-focused bioinformatics publications tracked on Google Scholar grew from approximately 6,870 in 2015 to over 23,400 in 2024, reflecting a more than three-fold increase in a single decade [2]. This large volume of data comes from a wide range of environments, including the human gut, soil, deep-sea sediments, and industrial systems, each presenting different challenges with respect to sample composition, sequencing depth, and downstream interpretation [1, 3]. Yet the analytical infrastructure required to transform raw sequencing reads into actionable biological insight remains deeply fragmented. A complete metagenomics workflow typically demands the coordinated execution of dozens of specialised command-line tools covering quality control, host-read removal, taxonomic classification (e.g., Kraken2, MetaPhlAn), functional annotation (e.g., HUMAnN3, eggNOG-mapper), assembly, binning, and diversity analysis, each with its own installation requirements, parameter space, and input/output conventions [1, 4]. This fragmentation creates what has been described as a “bioinformatics bottleneck”: non-specialists face compounding obstacles when integrating different tools, modifying multi-step pipelines, and handling the multiple output formats a single dataset may require [5]. Furthermore, most tools impose substantial memory and processing demands, placing high-performance computing resources out of reach for many research groups, particularly in lower-resourced settings [2]. As a result, there is a growing gap between the amount of sequencing data available and the ability of researchers to analyse it, leaving advanced metagenomic analyses largely restricted to groups that combine bioinformatics expertise with access to computing infrastructure.

The automation of bioinformatics pipelines has been an active area of development for over a decade, yielding a diverse ecosystem of scientific workflow management systems. Among these, Galaxy [6], Nextflow [7], and Snakemake [8] have emerged as the dominant paradigms in bioinformatics [9]. Galaxy distinguishes itself through a graphical web interface and an extensive tool repository, lowering the barrier to entry for non-programmers [6]. Nextflow and Snakemake, in contrast, adopt script-based approaches that offer greater flexibility, reproducibility, and scalability across heterogeneous computing infrastructures, including high-performance computing clusters and cloud platforms, but still require knowledge of their respective domain-specific languages [9]. Despite their flexibility, these systems primarily execute workflows whose tools, dependencies, parameters, and control logic have been specified by developers or users. They do not ordinarily infer an analytical strategy from a biological question or autonomously revise that strategy based on the scientific interpretation of intermediate results.

Large language models (LLMs) have emerged as a compelling means of lowering barriers to scientific code generation by translating natural-language instructions into executable code without requiring users to memorise command-line syntax or software dependencies [10]. General-purpose and code-specialised models, including GPT-4, Claude, Llama, Gemma, and open-source alternatives, have demonstrated strong performance across programming languages, analytical tasks, and broad benchmarks such as HumanEval and MBPP [11–14]. In the biomedical domain, the integration of ChatGPT’s Code Interpreter into ChatGPT-4 represented an early step toward enabling non-programmers to upload data, describe analytical requirements in plain English, and receive executable Python code [10]. Recent work has also begun exploring whether LLMs can assist with the construction of Galaxy and Nextflow workflows from plain-text descriptions, revealing both promising fluency and residual errors in tool selection and parameter configuration [15]. However, general code fluency does not necessarily translate into domain reliability. LLMs remain prone to hallucination, producing syntactically plausible but semantically incorrect code that may invoke non-existent packages or functions, use incorrect parameters, rely on deprecated APIs, or implement logically inconsistent workflows [16–20]. Such failures are especially problematic in bioinformatics, where an incorrect command-line flag or inappropriate analytical tool may silently compromise an entire downstream analysis [4]. General-purpose LLMs also lack direct grounding in the execution environment and therefore cannot inherently verify whether a tool is installed, an output file has been generated correctly, or a runtime error has occurred. These limitations are reflected in BioCoder, a benchmark comprising 2,522 bioinformatics coding problems extracted from GitHub repositories and the Rosalind Project, which shows that even frontier models struggle with cross-file dependencies, class declarations, global variables, and tasks requiring substantial biological knowledge [21]. Collectively, these findings establish a clear ceiling on what general-purpose LLMs without domain specialisation or execution feedback can reliably achieve in metagenomic analysis.

Domain adaptation addresses the first of these limitations, and its effectiveness has been well established in the biomedical literature. BioMedLM [22], BioGPT [23], and PMC-LLaMA [24] demonstrate that models pre-trained or fine-tuned on domain-specific corpora consistently outperform general-purpose models of comparable or larger size on specialised tasks such as medical question answering and biomedical relation extraction. Instruction tuning, the process of fine-tuning a model on curated instruction-following pairs, has proven particularly effective at aligning foundation models with task-specific instructions [25, 26]. In the bioinformatics context, Tran et al. [27] demonstrated that instruction-tuning LLaMA models on a dataset of 25,005 domain-specific biomedical instructions yielded average performance gains of 17.3% on question-answering tasks relative to untuned baselines. More recently, Muneeb and Ascher [28] showed that fine-tuning on domain-specific literature produced locally deployable bioinformatics assistants competitive with general-purpose frontier models, while offering greater methodological detail and accurate source attribution. However, none of these efforts has targeted the metagenomics code-generation niche nor integrated fine-tuned models with active execution environments.

Complementing domain-specific fine-tuning, agentic AI offers a further means of improving the reliability of LLM-based bioinformatics systems by embedding the model within a feedback loop that combines reasoning, tool invocation, and observation of execution outcomes, allowing the model to update its plan before the next step [29, 30]. The seminal ReAct framework demonstrated that this interleaving of reasoning and action substantially reduces hallucination and error propagation relative to single-pass chain-of-thought reasoning [29]. Subsequent orchestration frameworks, most notably LangChain, LangGraph, AutoGPT, and CrewAI, have operationalised this idea for production systems, enabling developers to compose multi-agent systems and multi-step workflows from modular building blocks that include tool registries, stateful memory, and conditional graph-based execution [31–34]. In scientific contexts, agentic systems have been applied to tasks ranging from experimental design to the autonomous execution of chemical syntheses [35, 36]. The metagenomics domain is exceptionally well-suited to this agentic paradigm for several structural reasons. First, metagenomic workflows are largely sequential and verifiable: each stage produces concrete output files whose existence and integrity can be programmatically asserted before the next stage starts, providing natural checkpoints at which an agent can detect and diagnose failures. Second, the space of tools and their canonical invocations, while large, is relatively bounded and well-documented compared to open-ended domains such as creative writing or strategic planning, making it tractable to ground agent behaviour in reliable tool knowledge. Third, the outputs of standard metagenomic tasks such as taxonomic abundance tables, functional pathway coverage files, and alpha- and beta-diversity matrices have well-defined formats that can serve as objective verifiability criteria for agent self-assessment. In this context, domain-specialised LLMs offer a key advantage, as they can better capture the conventions, tool usage patterns, and biological assumptions underlying metagenomic analysis, leading to more reliable decision-making within agentic systems. Despite the clear alignment between agentic architectures and metagenomic workflows, no prior work has combined a domain-specialised, fine-tuned LLM with an agentic execution framework specifically designed for metagenomics, leaving a significant and practically important gap in the current landscape of bioinformatics automation.

In this paper, we present MetaLM, an end-to-end agentic bioinformatics system that directly addresses this gap. Our contributions are fivefold:

1. MetaGen-Inst: a curated instruction dataset drawn from peer-reviewed literature, bioinformatics community forums, and GitHub issue trackers, together with frontier-model-generated pairs, spanning the full analytical spectrum of metagenomics, from quality control and taxonomic profiling to assembly, binning, and comparative analysis.
2. MetaLM: a metagenomics-specialised language model obtained by fine-tuning the open-source Apertus foundation model [37] on MetaGen-Inst using Low-Rank Adaptation (LoRA) [38], designed to support domain-specific reasoning and metagenomic workflow generation.
3. MetaLM-Agent: a LangGraph-based agentic execution framework that translates natural-language research questions into multi-step workflows, invokes metagenomics-specific tools within a sandboxed environment, monitors execution outcomes, and autonomously diagnoses and corrects runtime errors through iterative feedback.
4. A multi-stage comparative benchmark: evaluating dataset quality, fine-tuned model performance, and end-to-end agent task completion, with the model and the agent compared against both similarly sized and substantially larger general-purpose models, testing whether domain specialisation combined with agentic grounding can offset a large parameter-count disadvantage.
5. Fully open and reproducible research artifacts: full release of the dataset, model weights, and execution framework under an open-source license, to support reproducibility and community extension.

## 2 Methods

### 2.1 Dataset construction and assembly

Training a specialized language model for metagenomic workflow automation requires a corpus that is broad in topical coverage, technically precise in domain-specific vocabulary, and representative of the heterogeneous reasoning tasks encountered in practice. General-purpose instruction datasets are not sufficient for this purpose, as they lack the tool-specific invocation patterns, parameter-level technical knowledge, and multi-step procedural reasoning that characterize authentic metagenomic analysis workflows [21, 27]. Moreover, the execution-grounded nature of MetaLM, which must generate not merely plausible but syntactically correct and runnable code, places stronger demands on answer quality than standard biomedical question-answering tasks.

We therefore constructed a heterogeneous training corpus from three primary sources: peer-reviewed scientific literature, practitioner-level bioinformatics community forums, and software issue trackers. These sources provide complementary forms of domain knowledge. Scientific publications contribute factual, conceptual and methodological information; community forums document practical questions and troubleshooting experience; and software issue trackers capture errors encountered during real-world analyses and their resolutions. To address the limited representation of workflow-design and troubleshooting examples in the collected data, we generated additional instructions using a frontier model, focusing on procedural and diagnostic tasks.

The four sources together yielded a curated corpus of 45,156 records (Figure 1), comprising 29,210 records from scientific literature (64.7%), 8,879 from bioinformatics community forums (19.7%), 5,027 from frontier-model-generated data (11.1%), and 2,040 from software issue trackers (4.5%). Across the unified corpus, factual items represented 51.9% of records, followed by technical troubleshooting (18.19%), conceptual questions (17.29%), and workflow-design tasks (12.55%). The corpus covers 28 bioinformatics topic categories spanning read preprocessing, sequence alignment, taxonomic classification, functional annotation, assembly, binning, quantification, and visualization. Within the literature-derived subset, alignment (17.3%), quantification (11.2%), and sequencing (10.6%) were the most represented categories, together accounting for more than 39% of records; Biostars contributed 83.9% of the forum-derived subset, which primarily comprised technical troubleshooting (51.7%) and workflow-design questions (29.4%); and within the issue-tracker subset, MultiQC (35.3%), Samtools (21.1%), and MetaSPAdes (17.0%) together accounted for nearly three quarters of the records. Figure 1 summarizes the corpus construction, composition, task distribution, and topic coverage. More detailed source-specific collection and processing procedures are provided in Supplementary Methods S1.

**Fig. 1.**
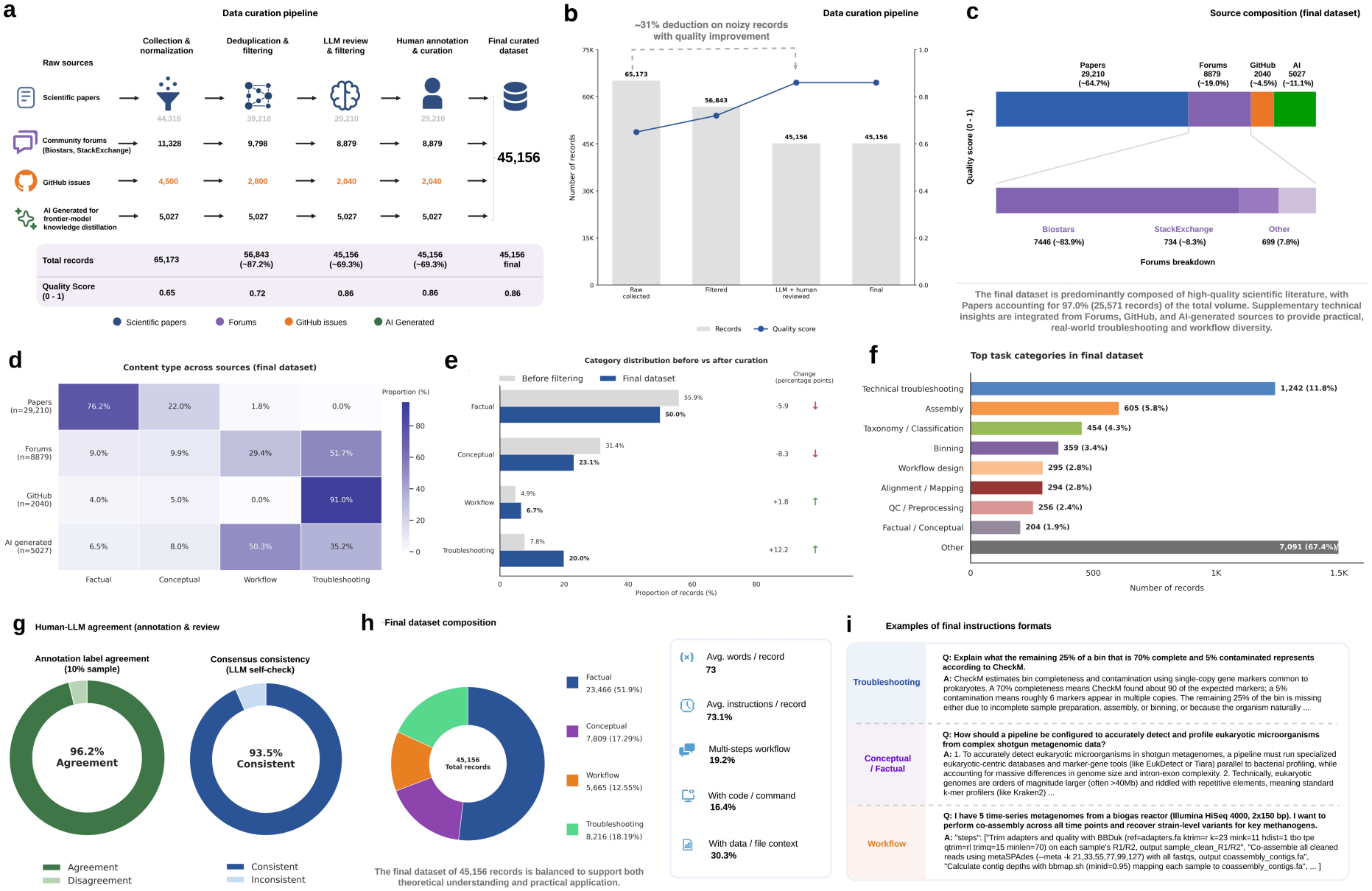
Dataset composition and distribution overview. (A) Data curation pipeline and record filtering across four primary sources, resulting in a final curated dataset of 45,156 records with an improved quality score of 0.86. (B) Longitudinal view of record reduction vs. quality improvement, showing a 31% total deduction of noisy records. (C) Source composition of the final dataset: scientific papers (29,210; 64.7%), forums (8,879; 19.7%), GitHub issues (2,040; 4.5%), and AI-generated distillation (5,027; 11.1%); forums are dominated by Biostars (83.9%). (D) Heatmap of content type distribution, highlighting that GitHub sources are predominantly troubleshooting (91.0%) while papers focus on factual and conceptual content. (E) Category distribution shift before and after curation, showing a significant increase in troubleshooting (+12.8%) and workflow (+1.8%) density. (F) Top task categories in the final dataset, led by Technical Troubleshooting (1,242 records) and Assembly (605 records). (G) Human-LLM validation metrics showing 96.2% annotation agreement and 93.5% LLM consensus consistency. (H) Final dataset breakdown by content type: Factual (51.9%), Conceptual (17.29%), Workflow (12.55%), and Troubleshooting (18.19%), with an average of 73 words per record. (I) Representative examples of instruction formats for the three primary functional categories.

### 2.2 Dataset curation and quality control

To obtain a training corpus that was not only domain-relevant but also sufficiently reliable for execution-grounded instruction tuning, we subjected the collected records to a multi-stage curation and quality-control pipeline (Figure 1a). Of the 65,173 initially collected records, duplicates, malformed or incomplete entries, and low-information samples were removed through structural filtering. Source-specific labels were then standardized into a common taxonomy of 28 bioinformatics categories. Records that could not be assigned a category through label harmonization were classified using an LLM restricted to the 28 predefined categories. This approach was selected after evaluating embedding-based methods, which showed limited ability to distinguish closely related bioinformatics categories (Supplementary Methods S2.1–S2.2). Overall, the curation process reduced the corpus by approximately 31%, yielding 45,156 records while increasing the aggregate quality score from 0.65 to 0.86 (Figure 1a,b).

Beyond structural and topical filtering, we assessed the semantic quality of individual records using GPT-OSS-20B as an LLM judge, following the single-answer grading framework of MT-Bench [39]. Each record was independently scored from 0 to 2 along four dimensions: *question faithfulness*, measuring consistency with the source material; *question clarity*, measuring whether the question is self-contained and answerable; *answer faithfulness*, measuring whether the response is supported by the source without unsupported claims; and *answer completeness*, measuring whether all components of the question are adequately addressed. These scores defined three quality tiers: tier 0 retained all records, tier 1 required a score of at least 1 on every dimension, and tier 2 required the maximum score on all four dimensions. Retention varied across content types, so applying the same quality threshold to all records would remove much more data from some categories than others. We therefore used different quality tiers across content types when constructing the training variants described in Section 2.3. Full scoring criteria, prompts, and per-content-type retention statistics are provided in Supplementary Methods S2.3.

Finally, we assessed the reliability of the automated curation procedure through human review and repeated LLM evaluation. On a randomly selected 10% subset, automated annotations agreed with human assessments in 96.2% of cases, while repeated LLM evaluations were consistent for 93.5% of records (Figure 1g). The human-validation protocol and additional reproducibility analyses across filtering stages are provided in Supplementary Methods S2.4.

### 2.3 Domain adaptation for a metagenomic-specialized language model

General-purpose language models are trained across broad domains and may therefore lack the specialized knowledge and procedural understanding required for metagenomic analysis. We investigate whether targeted domain adaptation can improve these capabilities by fine-tuning an open-source foundation model on the curated metagenomic instruction corpus described above. Rather than assuming that additional domain-specific training is sufficient, we evaluate how data quality, training composition, and adaptation strategy affect downstream performance across different metagenomic tasks. This section describes the base model selection, fine-tuning strategy, training variants, and evaluation protocol used to develop and assess MetaLM. The model produced through this process, which we refer to as MetaLM, represents a first step toward a metagenomic-native language model capable of supporting autonomous metagenomic workflow reasoning.

#### Base model selection

We considered model size, instruction-following performance, licensing, and pretraining coverage when selecting the base model. We screened four open instruction-tuned models in the 7–8B range: Llama-3.1-8B-Instruct, Mistral-7B-Instruct, Qwen2.5-7B-Instruct, and Apertus-8B-Instruct. Each model was evaluated zero-shot on 18 held-out metagenomics tasks covering question answering, code generation, and multi-step reasoning, with responses scored by a domain expert (Supplementary Methods S3). The models performed similarly overall, with Apertus-8B-Instruct achieving the highest score on bioinformatics code-generation tasks. Considering its competitive performance, permissive licensing, transparent pretraining ecosystem, and feasibility of parameter-efficient fine-tuning on a single GPU with 24 GB of VRAM, we selected swiss-ai/Apertus-8B-Instruct-2509 [37] as the base model for MetaLM.

#### Fine-tuning methodology

Fine-tuning was performed using Low-Rank Adaptation (LoRA) [38], a parameter-efficient technique that injects trainable rank-decomposition matrices in parallel to the frozen weight matrices of the pretrained model. The core intuition is that weight updates during domain adaptation have a low intrinsic rank [38]: rather than updating a full weight matrix *W*_0_ *∈* R*^d×k^* directly, the update Δ*W* is constrained to a low-rank factorization:

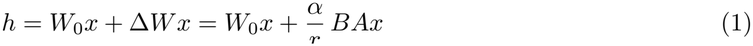

where *A ∈* R*^r×k^* and *B ∈* R*^d×r^*, with rank *r ≪* min(*d, k*). During training, *W*_0_ remains frozen and receives no gradient updates. Only the low-rank matrices *A* and *B* are trainable. *A* is initialized with a random Gaussian, *B* is initialized to zero so that Δ*W* = *BA* = 0 at the start of training, preserving the original model behavior. The update is scaled by *α*/*r*, where *α* is a fixed constant, which reduces the need to retune hyperparameters when varying *r*. At inference time, the model weights are merged back into the base model (*W* = *W*_0_ + (*α*/*r*)*BA*), introducing no additional latency.

Figure 2 illustrates this parameter-efficient adaptation scheme. For a weight matrix of dimensions *d×k*, LoRA introduces *r*(*d*+*k*) trainable parameters instead of the *dk* parameters updated during full fine-tuning. For a square *d×d* matrix, this reduces to 2*rd* trainable parameters, corresponding to a reduction factor of *d*/(2*r*). The total number of trainable parameters therefore depends on the dimensions and number of adapted projection matrices.

**Fig. 2.**
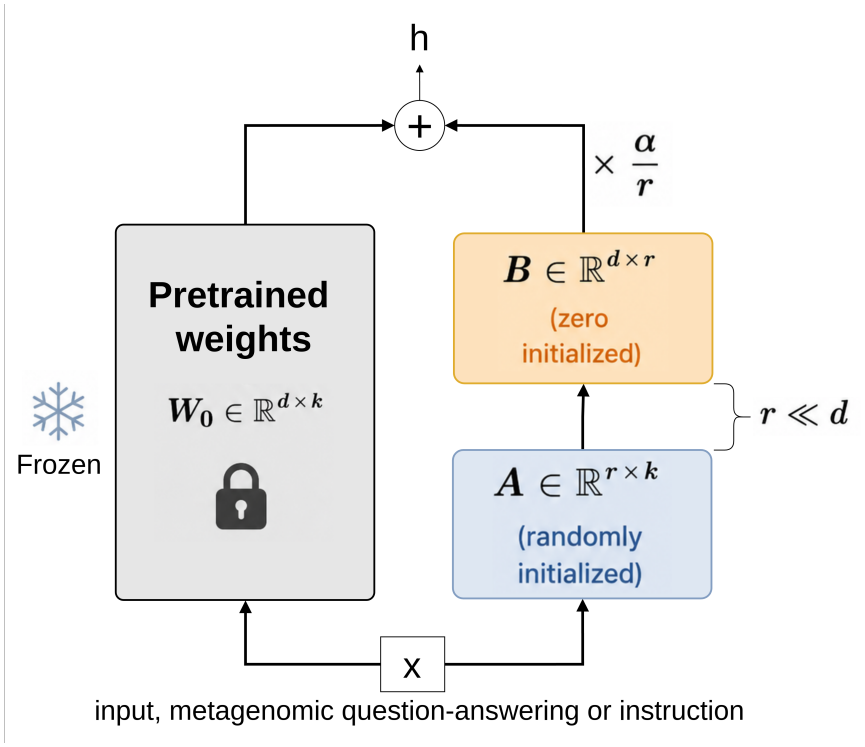
LoRA adapter architecture. The frozen pre-trained weight *W*_0_ is augmented with a low-rank update Δ*W* = *BA*, where only *A* and *B* are trained.

This substantial reduction in trainable parameters makes adaptation of an 8B-parameter model feasible on a single 24 GB GPU. We apply LoRA to all linear projection layers (query, key, value, output, and MLP projections) unless otherwise specified in the variant configuration. Only the resulting model weights are persisted at the end of each run.

All training examples were formatted using the system–user–assistant chat template of the base model, with the complete prompt and formatting details provided in Supplementary Methods S4. The system prompt defines the model as a metagenomics expert, the user turn contains the instruction or question, and the assistant turn provides the reference response. Model selection was based on the lowest validation loss, with early stopping used to prevent overfitting. MetaLM was fine-tuned from Apertus-8B-Instruct-2509 using LoRA with a scaling factor of *α* = 2*r* and a maximum sequence length of 4,096 tokens. Training was configured for up to three epochs, with a per-device batch size of one and gradient accumulation over four or eight steps, depending on the training configuration. The dataset was divided into 90% training and 10% validation subsets. We used a cosine learning-rate schedule with warm-up and a minimum learning-rate ratio of 0.1, with early stopping after five consecutive evaluations without improvement in validation loss. Fine-tuning was performed on an NVIDIA RTX A5000 GPU with 24 GB of memory.

#### Training variants

We designed twelve training variants to examine four aspects of domain adaptation: training-data quality, LoRA configuration, content-type-specific filtering, and frontier-model-generated instruction augmentation. Rather than treating the variants as a single hyperparameter search, we organized them into four experimental groups, each addressing a specific question. Table 1 summarizes the complete experimental design, and the rationale for each group is described below.

**Table 1.** Training variants used to evaluate the effects of data quality, content-type-specific filtering, LoRA configuration, and frontier-model-generated instruction augmentation. Quality tiers are denoted as T0 (unfiltered), T1 (all quality scores ≥ 1), and T2 (all scores = 2). For mixed datasets, *t*, *f*, *c*, and *w* denote troubleshooting, factual, conceptual, and workflow records, respectively. Target layers are either all linear projections (All), MLP projections only (MLP), or attention projections only (Attn).

| **Group** | **Variant** | **Training data** | *r* | *α* | **Drop.** | **LR** | **NEFTune** | **Target** |
|---|---|---|---|---|---|---|---|---|
| Quality | V0 | Uniform T0 | 8 | 16 | 0.0 | 2 × 10<sup>−4</sup> | – | All |
|  | V1 | Uniform T1 | 8 | 16 | 0.0 | 2 × 10<sup>−4</sup> | – | All |
|  | V2 | Uniform T2 | 8 | 16 | 0.0 | 2 × 10<sup>−4</sup> | – | All |
| LoRA | V2-e1 | Uniform T2 | 16 | 32 | 0.1 | 1.5 × 10<sup>−4</sup> | – | All |
|  | V2-e2 | Uniform T2 | 32 | 64 | 0.1 | 1.5 × 10<sup>−4</sup> | – | All |
|  | V2-e3 | Uniform T2 | 8 | 16 | 0.1 | 2 × 10<sup>−4</sup> | – | MLP |
|  | V2-e4 | Uniform T2 | 8 | 16 | 0.1 | 2 × 10<sup>−4</sup> | – | Attn |
| Mixed | mixt-t0f1c1 | t0 + f1 + c1 | 8 | 16 | 0.1 | 2 × 10<sup>−4</sup> | – | All |
|  | mixt-t0f1c1w0 | t0 + f1 + c1 + w0 | 8 | 16 | 0.1 | 2 × 10<sup>−4</sup> | – | All |
|  | mixt-t1f1c1w0 | t1 + f1 + c1 + w0 | 16 | 32 | 0.1 | 2 × 10<sup>−4</sup> | – | All |
| Frontier-gen. | V1-kd-32 | V1 + frontier-model-knowledge | 32 | 64 | 0.1 | 1 × 10<sup>−4</sup> | 5 | All |
|  | V1-kd-64 | V1 + frontier-model-knowledge | 64 | 128 | 0.1 | 1 × 10<sup>−4</sup> | 5 | All |

Group 1: Effect of training-data quality. Variants V0, V1, and V2 examine whether stricter quality filtering improves domain adaptation. The three variants use the same training configuration and differ only in the quality threshold applied to the training corpus. V0 uses all records (tier 0), V1 retains records scoring at least 1 on all four quality dimensions (tier 1), and V2 retains only records scoring 2 on every dimension (tier 2) as described in Section 2.2. This group therefore provides a controlled comparison of the trade-off between training-data quantity and quality.

Group 2: Effect of LoRA configuration. Variants V2-e1 through V2-e4 explore how LoRA adapter capacity and placement affect domain adaptation under the tier 2 training setting. V2-e1 and V2-e2 increase the adapter rank and scaling factor, while V2-e3 and V2-e4 restrict adaptation to MLP and attention projections, respectively. Dropout and learning rate are also adjusted across selected configurations, as detailed in Table 1. Together, these variants evaluate alternative LoRA adaptation configurations, including increased adapter capacity and adaptation restricted to specific transformer components.

Group 3: Effect of content-type-specific filtering. This group examines whether different content types benefit from different quality thresholds rather than a single threshold applied to the entire corpus. Mixed configurations are denoted by *t*, *f*, *c*, and *w*, representing troubleshooting, factual, conceptual, and workflow records, respectively, followed by the quality tier applied to each subset. For example, mixt-t0f1c1w0 combines unfiltered troubleshooting and workflow records (t0 and w0) with tier 1 factual and conceptual records (f1 and c1). This strategy is motivated by the unequal effect of quality filtering across content types: tier 2 retains only 8–15% of troubleshooting records (Table 1, Supplementary Table S2), while workflow examples are already comparatively scarce. Content-type-specific filtering therefore aims to improve data quality while preserving scarce workflow and troubleshooting examples.

Group 4: Augmented training configurations. The final group evaluates training configurations incorporating additional instruction–response pairs generated by a larger frontier model. Claude Sonnet 4.6 was used to generate metagenomics instruction–response pairs focused primarily on workflow design and troubleshooting, complementing the naturally collected data with additional examples of procedural and diagnostic reasoning. These generated records were added to the selected training corpus to construct the V1-kd-32 and V1-kd-64 variants, which additionally explore increased adapter capacity and NEFTune noisy embedding training [40]. Their complete configurations are reported in Table 1.

#### Benchmark construction and model evaluation

The validation split used during fine-tuning measures optimization performance but does not provide an independent assessment of downstream model performance. We therefore constructed a separate benchmark to evaluate MetaLM variants on unseen metagenomic questions and tasks. The benchmark was kept independent of the fine-tuning corpus to minimize evaluation leakage and was designed to span different types and levels of metagenomic reasoning.

##### Benchmark construction

Benchmark candidates were collected from scientific literature, bioinformatics community forums and software issue trackers using source documents, threads and issues excluded from the fine-tuning corpus. Additional candidates were generated using frontier language models to extend the coverage of metagenomic tasks and difficulty levels. Each candidate was assigned to one of four task categories: factual, conceptual, troubleshooting, or workflow design. During initial processing, an LLM-based curation agent assigned each candidate a difficulty level (easy, medium, or hard) according to the reasoning required to answer the question. Easy items required direct domain knowledge or standard procedures; medium items required comparison, diagnosis, or multiple reasoning; and hard items required specialized knowledge, resolution of ambiguous troubleshooting scenarios, or workflow design under multiple constraints. Following the consensus-based quality-control procedure described below, 20 items were retained for each task–difficulty combination, yielding a balanced benchmark of 240 questions (4 task types × 3 difficulty levels × 20 questions). Source composition and independence checks are detailed in Supplementary Methods S5.

##### Benchmark quality control

To ensure that benchmark performance reflects model capability rather than poorly specified questions, each candidate was independently reviewed by three LLM judges from different model families: Claude (Anthropic), Gemini (Google), and GPT (OpenAI). Judges assessed the quality and answerability of each question and its reference answer and returned an *approve*, *improve*, or *reject* decision with a brief justification; only items receiving unanimous approval were retained. As an additional validation step, a domain expert independently reviewed five items from each task–difficulty combination to assess the reliability of the automated curation procedure. The expert judgments were consistent with the LLM consensus in the large majority of cases.

##### Evaluation protocol

All fine-tuned variants were evaluated on the same 240-item benchmark using identical prompting and generation settings. We first measured similarity to the reference answers using ROUGE-L [41], BERTScore [42], BLEU, and token-level F1. Because benchmark responses are open-ended and may admit multiple scientifically valid formulations, these metrics are used as complementary indicators of answer similarity rather than direct measures of scientific correctness.

To complement reference-based metrics, we performed a reference-guided LLM-as-a-judge evaluation adapted from the pointwise MT-Bench framework [39]. Each generated response was independently evaluated by three judge models (GPT-4o, DeepSeek-V3 and Claude Sonnet 4.6), with access to the benchmark question and reference answer. The complete evaluation prompt and scoring rubrics are provided in Supplementary Methods S6. Responses were scored from 1 to 5 on five dimensions, each evaluated separately: *scientific accuracy*, the factual correctness of the response, without hallucinated content and with correct biological and bioinformatic terminology; *coverage*, how completely the response addresses the scientifically important aspects of the question; *coherence*, the logical structure, internal consistency and clarity of the response for a bioinformatician; *succinctness*, whether the response is complete without unnecessary repetition or filler; and *practical utility*, how directly the response can be used to solve a real metagenomics problem, including pipeline guidance, debugging and methodological advice. Scores were averaged across judges to obtain the final qualitative score for each response, and agreement between judges was assessed using Spearman rank correlation on model-level mean scores.

Together, reference-based and judge-based evaluations provide complementary measures of model performance: the former quantify alignment with reference answers across the full benchmark, whereas the latter assess scientific accuracy, completeness, coherence, succinctness, and practical utility.

### 2.4 MetaLM-Agent: from questions to executable metagenomic workflows

Fine-tuning provides MetaLM with domain-specific knowledge, but answering a metagenomic research question often requires more than proposing an analysis pipeline. A complete analysis must select appropriate tools, resolve dependencies, execute commands, inspect outputs, recover from failures, and scale a validated workflow across multiple samples. We therefore developed MetaLM-Agent, an agentic execution framework that connects MetaLM’s domain reasoning to a controlled bioinformatics execution environment.

MetaLM-Agent is implemented as a Python framework with LangGraph [32] and organizes an analysis as a stateful sequence of planning, execution, validation, correction, and reporting operations. MetaLM serves as the domain-reasoning backbone throughout this process, while deterministic components handle tool execution, output validation, and workflow state to support reproducible execution. For cohort-scale analyses, validated pipelines are compiled into Snakemake workflows, separating the reasoning used to construct a pipeline from the deterministic engine used to execute it at scale. The overall architecture is shown in Figure 3. A detailed representation of the MetaLM-Agent execution graph and its state transitions is provided in Supplementary Section S7.

**Fig. 3.**
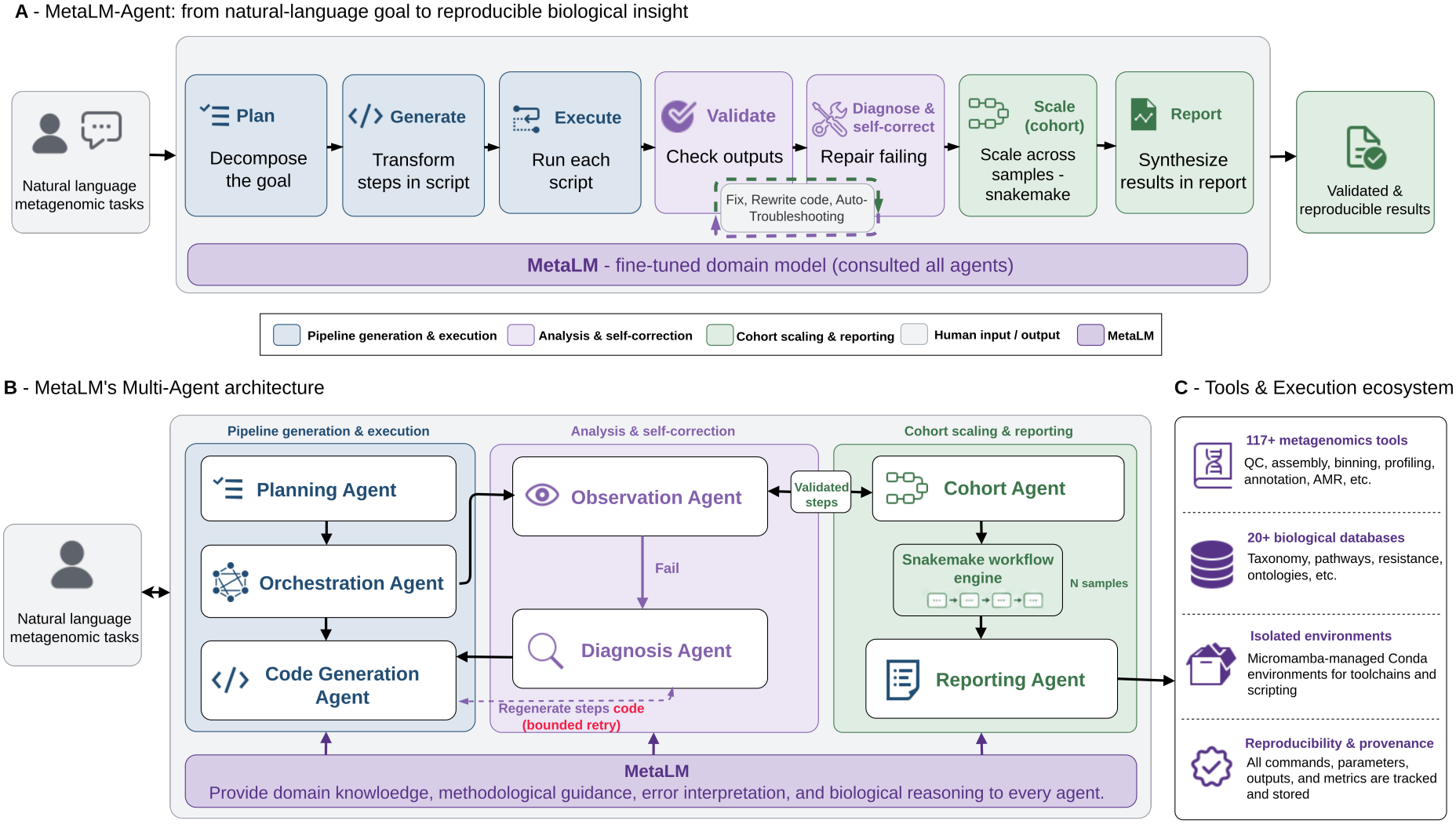
MetaLM-Agent architecture and execution framework. **(a)** End-to-end analysis lifecycle. A natural-language analysis goal is decomposed into an executable metagenomic workflow that proceeds through planning, generation, execution, validation, iterative diagnosis and self-correction, cohort-scale execution, and reporting. MetaLM provides domain-specific reasoning throughout the workflow, while execution and validation are handled by controlled components. **(b)** Multi-agent architecture. Specialized agents coordinate pipeline planning, orchestration, code and command generation, output inspection, failure diagnosis, cohort scaling, and final reporting. Failed steps are returned to the generation stage for correction, whereas validated workflows proceed to Snakemake-based execution across multiple samples. **(c)** Tool and execution ecosystem. Agents operate through a curated bioinformatics tool registry and biological databases within isolated micromamba-managed environments, with commands, parameters, outputs, and execution metadata recorded to support reproducibility and provenance.

#### System overview and agent collaboration

MetaLM-Agent organizes an analysis as a collaboration between specialized agents that operate on a shared typed state rather than through unconstrained agent-to-agent conversations. The state records the analysis plan, current step, generated commands, input and output artifacts, execution status, validation results, error traces, and provenance, providing a persistent representation of the workflow across agent transitions. Agents consult MetaLM when domain-specific reasoning is required, whereas workflow progression is governed by explicit execution and validation states.

#### Agent roles and execution lifecycle

The execution lifecycle is coordinated by seven specialized agents, each with a defined responsibility within the shared workflow state:

1. *Planning Agent:* Converts the research question into an ordered set of testable analysis steps, specifying the biological objective and expected inputs and outputs of each step. Simple knowledge questions can be answered directly, while analysis requests are passed to the execution workflow.
2. *Orchestration Agent:* Maintains the workflow state, determines which operation should run next, and routes each step to the appropriate agent. The workflow advances only after the current step satisfies its validation criteria.
3. *Generation Agent:* Translates each analysis step into executable Python, R, Bash, or command-line operations. Generation is guided by the biological objective and relevant documentation retrieved from the tool registry, reducing reliance on tool syntax recalled by the language model.
4. *Observation Agent:* Inspects execution outputs, error traces, generated artifacts, and step-specific quality signals. Deterministic checks verify expected files, formats, exit status, and tool-specific requirements, while MetaLM supports the interpretation of domain-specific indicators such as read quality, mapping or classification rates, and assembly statistics.
5. *Diagnosis Agent:* Handles steps that fail execution or validation. The framework first attempts a targeted repair using the generated code, execution trace, and validation feedback. If targeted repair fails after a maximum of three attempts, the agent performs a deeper diagnosis to distinguish failures related to code, tool configuration, dependencies, input data, or the execution environment.
6. *Cohort Agent:* Handles multi-sample analyses once the pipeline has been validated through a canary run. The validated tools, parameters, inputs, outputs, and dependencies are converted into a Snakemake workflow and applied consistently across the full cohort.
7. *Finalizing Agent:* Aggregates validated outputs and execution metadata, uses MetaLM to support biological interpretation, and produces a structured report linking results to their computational provenance.

#### Tool ecosystem, controlled execution, and cohort scaling

MetaLM-Agent provides a curated registry of more than 117 metagenomics tools and 39 biological databases spanning data acquisition, quality control, read mapping, assembly, taxonomic profiling, binning, genome-quality assessment, functional annotation, and antimicrobial-resistance analysis. For each planned step, the framework retrieves only the relevant tools together with their documented interfaces and execution requirements. This grounding reduces reliance on the model’s internal memory of command syntax and provides the Generation Agent with explicit information about the available computational operations.

Generated operations are executed in isolated micromamba-managed environments with explicit timeouts and capture of standard output, error streams, exit status, and generated artifacts. Separate environments support Python and R scripting and specialized metagenomic command-line tools, reducing conflicts between heterogeneous software dependencies. Required dependencies are resolved within these environments and can be reused across subsequent executions. A complete description of the implemented bioinformatics tools, biological databases, and execution environments is provided in Supplementary Section S8.

For cohort analyses, MetaLM-Agent separates pipeline reasoning from large-scale execution. The pipeline is first executed and validated on a single sample in a *canary* run. Once validated, the workflow is frozen into a reproducible specification and compiled into Snakemake. Snakemake then manages dependencies, parallelization, intermediate files, and execution across all samples. The model therefore does not regenerate the pipeline independently for each sample: the workflow is constructed and validated during the canary run, after which the same computational specification is applied consistently across the cohort.

#### Interaction, reporting, and provenance

MetaLM-Agent supports both autonomous and researcher-guided execution. In autonomous mode, the system proceeds from planning through generation, execution, validation, self-correction, cohort scaling, and reporting without intermediate intervention. In interactive mode, the researcher can inspect and modify the proposed plan, generated operations, or execution outputs before allowing the workflow to continue. Both modes use the same underlying execution and validation mechanisms.

Throughout an analysis, the framework records the tools, parameters, commands, input and output artifacts, validation results, and execution status associated with each workflow step. These records are assembled into a machine-readable execution manifest and used by the Finalizing Agent to produce a structured report. The framework is accessible through a Python interface and an interactive user interface providing real-time access to workflow state, execution logs, generated artifacts, and session history. The user interface and its principal components are illustrated in Supplementary Section S9.

## 3 Results

We evaluated the framework at two levels. We first measured how domain adaptation changes the behaviour of the underlying language model on a 240-item metagenomics benchmark. We then investigated whether these model-level improvements translate into successful end-to-end metagenomic analyses when MetaLM is integrated into MetaLM-Agent. This evaluation involved three published studies spanning distinct sequencing technologies and analytical objectives, repeated independent executions, and controlled comparisons of language-model backbones under different levels of methodological guidance. Throughout, we distinguish four claims that are easily conflated: that a computational workflow ran to completion (execution), that its output met predefined publication-anchored criteria (reproduction), that independent and repeated runs reached the same correct conclusions (reliability), and that domain adaptation caused an improvement under controlled conditions (attribution).

### 3.1 Domain adaptation improves metagenomics-specific language model performance

We evaluated several domain-adaptation strategies to develop MetaLM from the Apertus-8B backbone, using our 240-item metagenomics benchmark. Training configurations differed in data quality filtering, content-specific sampling and LoRA capacity (Methods). Their effects were not uniform. The initial V0 and V1 configurations achieved similar ROUGE-L scores (0.179 and 0.178), whereas more stringent filtering reduced performance to 0.168 (V2). Increasing adapter capacity partly recovered this loss, and content-specific mixing further improved ROUGE-L to 0.190. The largest improvement followed the addition of frontier-model-generated instruction data, with V1-kd-32 reaching 0.240 and V1-kd-64 reaching 0.232 (Fig. 4a; Supplementary Section S10.1). These comparisons suggest that the composition and instructional content of the training data contributed more to reference-answer alignment than increasingly stringent quality filtering alone.

**Fig. 4.**
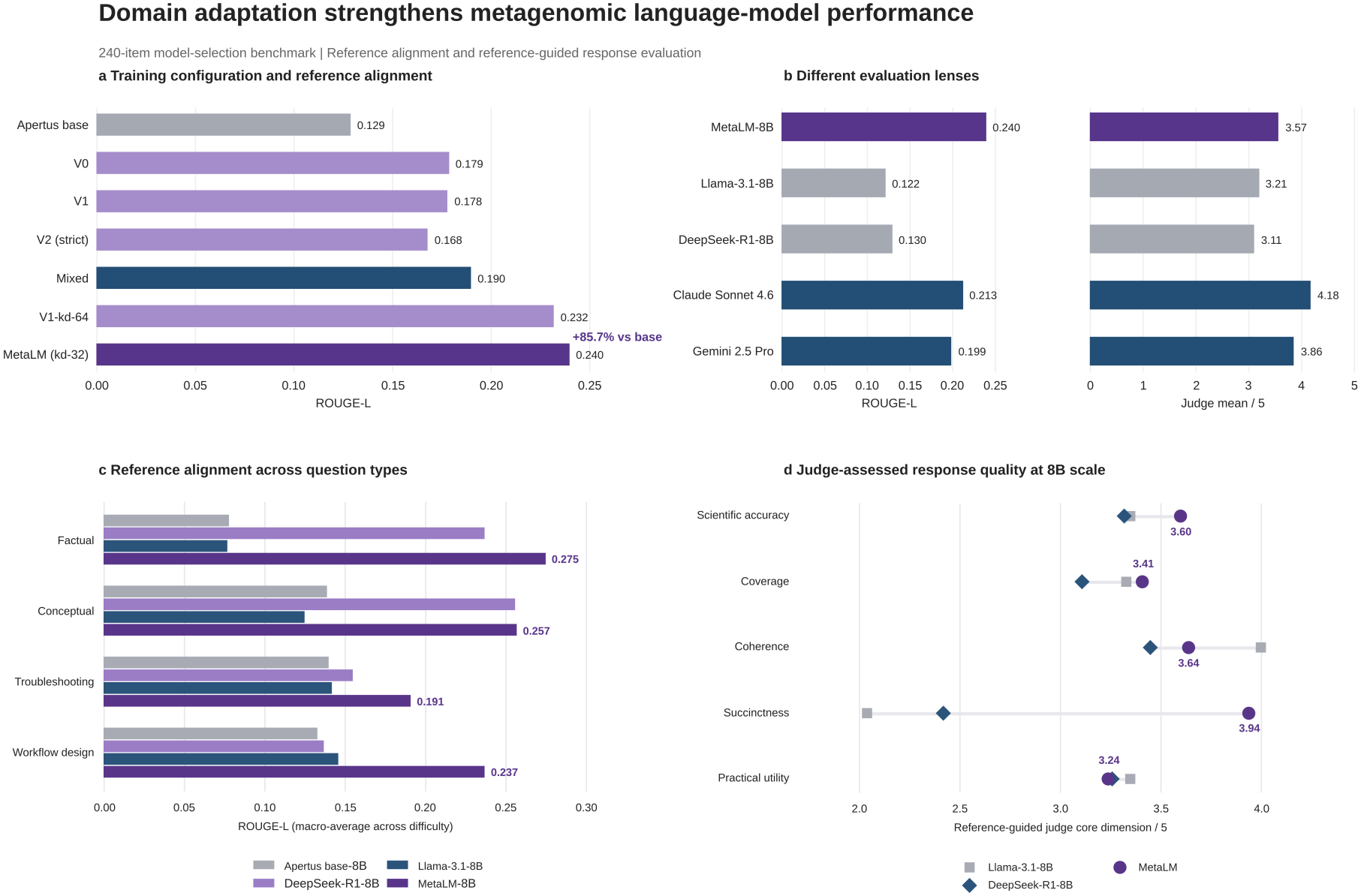
Domain adaptation improves metagenomics-specific language model performance. **a**, ROUGE-L across selected Apertus-8B training configurations, illustrating the effects of quality filtering, content-specific mixing and knowledge distillation. MetaLM (V1-kd-32) achieved an 85.7% relative improvement over the untuned model. **b**, Reference-based ROUGE-L and reference-guided LLM core score mean for MetaLM, general-purpose 8B baselines and frontier models. **c**, ROUGE-L stratified by question type, reported as macro-averages across difficulty levels. **d**, Reference-guided judge scores across five response-quality dimensions for MetaLM and two general-purpose 8B models. Judge scores range from 1 to 5 and were averaged across three evaluators. Detailed results are provided in Supplementary Tables S9-S12.

The best-performing configuration, V1-kd-32, improved ROUGE-L from 0.129 to 0.240, BERTScore from 0.825 to 0.869 and token-level F1 from 0.112 to 0.235 relative to untuned Apertus-8B. It also exceeded the evaluated general-purpose 8B models across all reference-based metrics and achieved higher ROUGE-L than Claude Sonnet 4.6 (0.213) and Gemini 2.5 Pro (0.199; Fig. 4b). These comparisons, however, were influenced by substantial differences in response length: V1-kd-32 generated an average of 92 tokens per answer, compared with 147 for Claude and more than 300 for several other models (Supplementary Section S10.1). The reference-based results therefore demonstrate improved agreement with the benchmark reference answers.

We further assessed response quality using three LLM judges, which scored scientific accuracy, coverage, coherence, succinctness and practical utility on a five-point scale, following the benchmark evaluation protocol previously described in Section 2.3. V1-kd-32 achieved a mean score of 3.57, compared with 3.21 for Llama-3.1-8B and 3.11 for DeepSeek-R1-8B (Fig. 4b; Supplementary Section S10.3). Its advantage over these comparable-scale models was most apparent in scientific accuracy, coverage and succinctness (Fig. 4d), although Llama-3.1-8B received higher scores for coherence (4.00 versus 3.64) and practical utility (3.35 versus 3.24). In contrast to the reference-based comparisons, the frontier models received higher aggregate judge scores, led by Claude Sonnet 4.6 (4.18), followed by Gemini 2.5 Pro and DeepSeek-V3 (both 3.86). Thus, the relative ranking of specialized and frontier models depended on whether responses were evaluated for similarity to reference answers or by LLM-based assessments of response quality.

The benefits of specialization also varied across question types. In the reference-based evaluation, V1-kd-32 achieved its highest average ROUGE-L on factual (0.275) and conceptual (0.257) questions, compared with 0.078 and 0.139 for untuned Apertus-8B (Fig. 4c; Supplementary Section S10.2). Improvements were also observed for troubleshooting (0.191 versus 0.140) and workflow design (0.237 versus 0.133). To complement these reference-based findings, we examined the LLM-as-a-judge scores across task types and difficulty levels (Supplementary Section S10.3). On conceptual questions, V1-kd-32 maintained judge scores between 3.94 and 4.05, compared with 3.49–3.55 for Llama-3.1-8B. Differences were more pronounced for workflow design: on medium- and high-difficulty questions, V1-kd-32 scored 3.30 and 3.26, respectively, compared with 2.17 and 1.72 for Llama-3.1-8B. The advantage over DeepSeek-R1-8B was smaller, particularly for high-difficulty workflows (3.26 versus 3.24), while Claude remained ahead across all task categories. Judge rankings also varied across evaluators, with pairwise Spearman correlations ranging from 0.321 to 0.857. Together, these results indicate that domain specialization improves metagenomics-specific performance over comparable-scale general-purpose models, with particularly pronounced gains in conceptual reasoning and workflow design, although the magnitude of improvement varies across tasks and evaluation methods.

Based on its benchmark performance, V1-kd-32 was selected as the final MetaLM configuration for subsequent agent evaluations. To assess the practical impact of domain specialization beyond question-answering benchmarks, we integrated MetaLM into the execution-grounded MetaLM-Agent framework and evaluated its ability to generate and execute metagenomic workflows that reproduce findings from published studies.

### 3.2 MetaLM-Agent reproduces published findings across distinct metagenomic analyses

We next examined whether MetaLM-Agent could recover published biological findings across three metagenomic studies spanning distinct sequencing technologies and analytical objectives. These comprised a short-read gut resistome meta-analysis involving read-level quantification and statistical comparison [43], a genome-resolved analysis of anammox enrichment cultures requiring assembly, binning and functional annotation [44], and a Nanopore study investigating resistance gene detection and genomic localization [45]. Rather than re-executing the original authors’ computational pipelines, MetaLM-Agent analyzed the original sequencing data using workflows generated within its execution framework. We therefore evaluated reproduction of the principal published findings rather than exact computational replication. The study characteristics, evaluation criteria and detailed reproduction outcomes are detailed in Supplementary Section S11.

#### Reproduction of case–control resistome associations

We first evaluated whether MetaLM-Agent could recover the resistome associations reported by Fredriksen et al. [43]. We selected five gut metagenomic cohorts from the original study, comprising 184 shotgun metagenomes. Four cohorts had shown significantly higher antibiotic-resistance gene (ARG) abundance in cases than in controls, whereas the fifth, HallAB_2017, showed no significant association. Given the sequencing accessions and a prompt describing the scientific objective and expected outputs, MetaLM-Agent constructed and executed the computational workflow for each cohort. The resulting analyses recovered the direction and significance classification of the published associations in all five cohorts as illustrated in Figure. 5a.

**Fig. 5.**
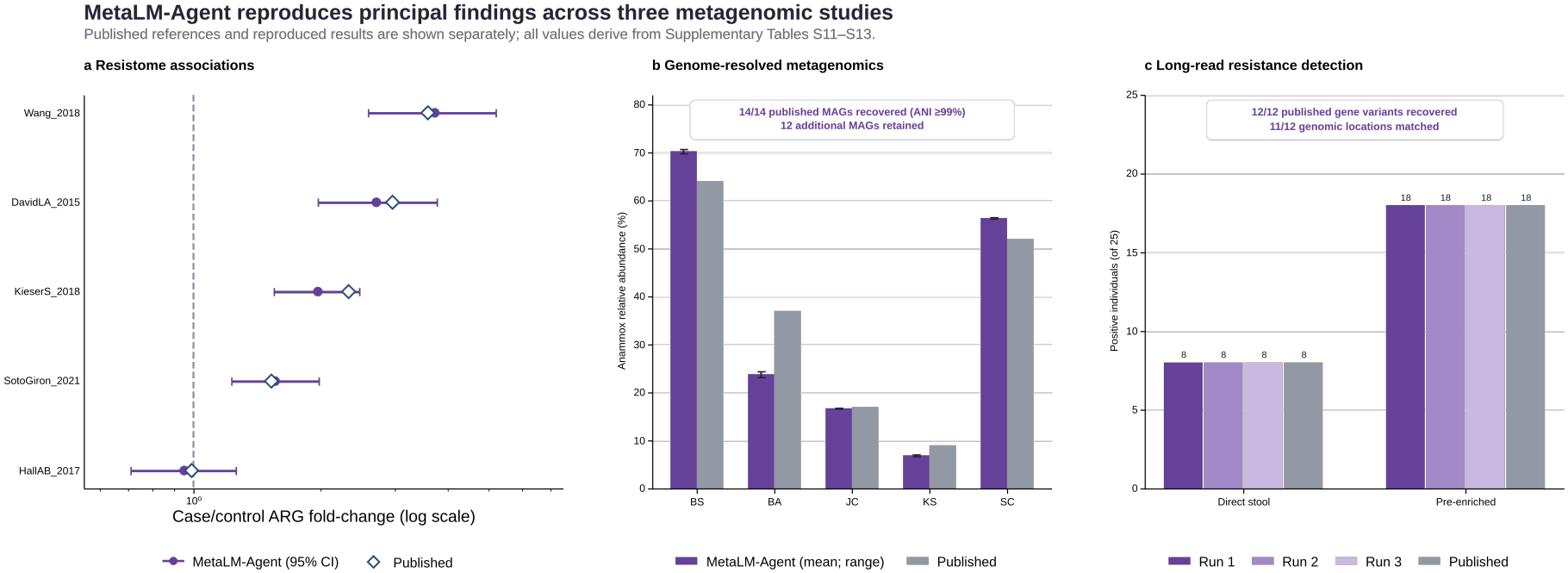
MetaLM-Agent reproduces principal findings across three published metagenomic studies. **a**, Antibiotic-resistance gene (ARG) fold-changes across five gut metagenomic cohorts. Purple circles and intervals show MetaLM-Agent estimates and bootstrap 95% confidence intervals; diamonds indicate published values. The dashed line marks fold-change = 1. **b**, Dominant anammox genome abundance across five enrichment cultures. Purple bars show estimates from three independent runs (error bars: observed range); grey bars indicate published values. All 14 reference MAGs and 12 additional MAGs were recovered. **c**, Individuals positive for *bla*_CTX-M_ or *bla*_DHA_ before and after stool pre-enrichment. Purple shades represent three independent runs; grey bars show published values. All 12 gene variants were recovered.

Across the four positive cohorts, the reproduced case-to-control fold-changes ranged from 1.56 to 3.73, with two-sided Wilcoxon *p* values ranging from 1.1 × 10*^−^*^5^ to 0.0019. The estimated fold-changes differed from the published values by 1.96–15.45%, with the largest deviation observed in KieserS_2018. In HallAB_2017, MetaLM-Agent estimated a fold-change of 0.95 (95% CI, 0.71–1.26; *p* = 0.83), compared with 0.99 in the original study. These results reproduce the reported increase in ARG abundance in the four positive cohorts and the absence of a statistically significant association in HallAB_2017 (Table 2). The corresponding per-sample ARG abundance distributions from MetaLM-Agent and Fredriksen et al. show consistent case–control patterns across the five cohorts (Supplementary Section S11.1).

**Table 2.** Reproduction of case–control resistome associations across five cohorts. MetaLM-Agent fold-changes represent ratios of mean ARG abundance in cases to controls, with percentile bootstrap 95% confidence intervals (2,000 resamples). Both analyses used two-sided Wilcoxon rank-sum tests, and the table reports the *p* values. Published values displayed as 0.00 in Fredriksen et al. [43] are reported as *<* 0.005 owing to rounding. Relative deviation was calculated as 100 *× |*FC_MetaLM_ *−* FC_published_*|/*FC_published_ using the displayed fold-changes. Concordance indicates agreement in the direction and statistical significance classification of the associations.

|  | **MetaLM-Agent** |  | **Fredriksen et al.** [43] |  |  |  |
| **Cohort** | **Fold-change [95% CI]** | *p* **(Wilcoxon)** | **Fold-change** | *p* **(Wilcoxon)** | **Deviation** | **Concordant** |
|---|---|---|---|---|---|---|
| Wang_2018 | 3.73 [2.59, 5.20] | 1.1 × 10<sup>−5</sup> | 3.59 | < 0.005 | 3.90% | ✓ |
| DavidLA_2015 | 2.71 [1.97, 3.77] | 6.7 × 10<sup>−4</sup> | 2.96 | < 0.005 | 8.45% | ✓ |
| KieserS_2018 | 1.97 [1.55, 2.47] | 0.0019 | 2.33 | < 0.005 | 15.45% | ✓ |
| SotoGiron_2021 | 1.56 [1.23, 1.98] | 0.0016 | 1.53 | 0.01 | 1.96% | ✓ |
| HallAB_2017 | 0.95 [0.71, 1.26] | 0.83 (n.s.) | 0.99 | 0.86 | 4.04% | ✓ |

A post hoc taxonomic analysis identified higher relative abundances of *Escherichia coli*, *Shigella* spp. and *Salmonella enterica* in cases across the three diarrhoea cohorts, consistent with the Enterobacteriaceae-associated patterns reported by Fredriksen et al. [43]. The agent also proposed antibiotic selective pressure as a possible explanation for these associations, while recognizing that the observational data do not establish causality. Although both analyses quantified ARG abundance using reads per kilobase per million reads (RPKM) and compared cases and controls using the Wilcoxon rank-sum test, their computational procedures differed. MetaLM-Agent used bowtie2 against an unclustered ResFinder database, whereas Fredriksen et al. used MMseqs2 against ResFinder sequences clustered at 90% identity. Despite these methodological differences, MetaLM-Agent recovered the published direction and statistical significance classification of the associations across all five cohorts.

#### Recovery of microbial genomes and functional markers from anammox enrichment cultures

We next evaluated MetaLM-Agent on the genome-resolved metagenomic analysis of five anammox enrichment cultures reported by Oshiki et al. [44]. Unlike the resistome analysis, this task required the reconstruction and characterization of microbial genomes from short-read sequencing data, including assembly, binning, genome quality assessment, taxonomic classification, abundance estimation and functional annotation. The agent generated and executed its own computational workflows using different assembly and binning tools from those employed in the original study. Across three independent runs, MetaLM-Agent recovered all 14 published metagenome-assembled genomes (MAGs) at an average nucleotide identity (ANI) of at least 99%. The dominant anammox genome was identified in each culture, with ANI values ranging from 99.55% to 99.99% relative to the corresponding reference genomes (Table 3; Fig. 5b).

**Table 3.**
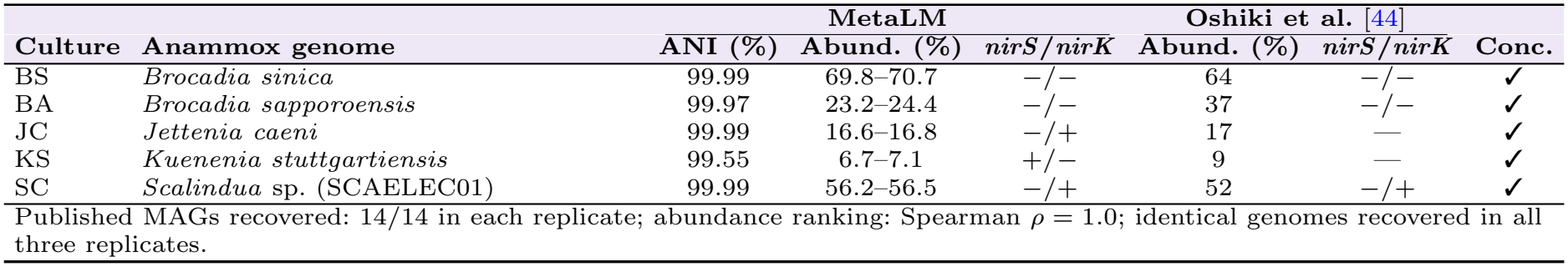
Reproduction of genome-resolved metagenomic findings across five anammox enrichment cultures. Each row represents the dominant anammox genome recovered in one culture and compares its average nucleotide identity (ANI), relative abundance (range across three independent runs) and *nirS* /*nirK* gene presence (+) or absence (*−*) with the findings of Oshiki et al. [44]. A dash (—) indicates gene annotations not reported in the original study. Concordance (Conc.) indicates recovery of the corresponding reference genome and agreement with published *nirS* /*nirK* annotations where available. For *Jettenia caeni* and *Kuenenia stuttgartiensis*, gene-level concordance was not assessed because corresponding reference annotations were not explicitly reported. Abundance agreement was evaluated by ranking across cultures rather than exact numerical values. Across all five cultures, MetaLM-Agent recovered all 14 published metagenome-assembled genomes (MAGs) in each of three independent runs at ≥ 99% ANI.

|  |  | **MetaLM** |  |  | **Oshiki et al.** [44] |  |  |
| **Culture** | **Anammox genome** | **ANI (%)** | **Abund. (%)** | ***nirS/nirK*** | **Abund. (%)** | ***nirS/nirK*** | **Conc.** |
|---|---|---|---|---|---|---|---|
| BS | *Brocadia sinica* | 99.99 | 69.8–70.7 | −/− | 64 | −/− | ✓ |
| BA | *Brocadia sapporoensis* | 99.97 | 23.2–24.4 | −/− | 37 | −/− | ✓ |
| JC | *Jettenia caeni* | 99.99 | 16.6–16.8 | −/+ | 17 | — | ✓ |
| KS | *Kuenenia stuttgartiensis* | 99.55 | 6.7–7.1 | +/− | 9 | — | ✓ |
| SC | *Scalindua* sp. (SCAELEC01) | 99.99 | 56.2–56.5 | −/+ | 52 | −/+ | ✓ |
| Published MAGs recovered: 14/14 in each replicate; abundance ranking: Spearman *ρ* = 1.0; identical genomes recovered in all three replicates. |  |  |  |  |  |  |  |

The estimated abundances of the dominant anammox populations preserved the ranking reported by Oshiki et al. across the five cultures (Spearman’s *ρ* = 1.0). The agent also recovered the reported nitrite reductase gene pattern, including the absence of *nirS* and *nirK* in the two *Brocadia* genomes and the presence of *nirK* in the *Scalindua* genome. All three runs recovered identical sets of MAGs (pairwise Jaccard index, 1.0).

Beyond recovering all 14 published MAGs, MetaLM-Agent identified 12 additional low-abundance MAGs consistently across the three independent runs. The agent also detected *nirK* in the *Jettenia caeni* genome and *nirS* in the *Kuenenia stuttgartiensis* genome, for which corresponding gene-level annotations were not explicitly reported by Oshiki et al. Quantitative abundance estimates showed some differences from the original study, most notably for *Brocadia sapporoensis*, whose estimated relative abundance ranged from 23.2% to 24.4%, compared with 37% in the published analysis (Supplementary Section S11.2). Overall, MetaLM-Agent consistently recovered the published genomes and key functional markers while preserving the reported abundance ranking across the five cultures.

#### Long-read detection and genomic localization of resistance genes

Finally, we evaluated MetaLM-Agent on the long-read metagenomic study of Campos-Madueno et al. [45], which compared direct and culture pre-enriched stool samples from 25 individuals. This experiment extended the evaluation to the detection of closely related *β*-lactamase gene variants from Nanopore reads and the determination of their plasmid or chromosomal location. Given the sequencing data and a prompt specifying the expected outputs, MetaLM-Agent processed all 50 libraries separately in each of three independent runs. The generated workflows included read-level resistance gene detection, assembly of positive pre-enriched libraries and classification of gene-carrying contigs.

All three runs reproduced the increased detection of *bla*_CTX-M_ and *bla*_DHA_ following culture pre-enrichment, with the number of positive individuals increasing from 8 in direct stool to 18 after pre-enrichment, matching the original study (Fig. 5c). The agent reproduced the published positive and negative detection calls for all 25 individuals under both conditions. Sensitivity and specificity relative to the culture-based reference also matched the published values, reaching 0.36 and 1.00 for direct stool and 0.77 and 0.67 after pre-enrichment, respectively. All 12 published resistance gene variants were recovered in each run.

Genomic localization was also largely reproduced. MetaLM-Agent correctly assigned the plasmid or chromosomal location of all 11 genes represented on assembled contigs and recovered the published replicon types for seven assembled plasmids. The remaining gene, detected in sample S1-NGR-02, was supported by only one to two reads and was absent from the assemblies. Whereas the original study inferred its plasmid location and IncFIB(H89) replicon from read-level evidence, MetaLM-Agent reported the location as unresolved. Thus, the agent consistently reproduced the published detection and variant-level findings across all three runs. Detailed reproduction results and workflow configurations are provided in Supplementary Section S11.3.

Across the three studies, MetaLM-Agent successfully reproduced the principal published findings spanning short-read resistome profiling, genome-resolved metagenomics and long-read resistance gene analysis (Fig. 5). These results establish the framework’s ability to autonomously construct and execute distinct metagenomic workflows while recovering key biological findings from the original sequencing data. We next investigated the consistency of these findings across independent executions, examining variations in workflow implementation and the framework’s ability to detect and correct execution and methodological errors.

### 3.3 Repeated analyses demonstrate consistent biological findings across independently generated workflows

To examine the consistency of MetaLM-Agent beyond individual successful executions, we compared three independent reproductions of the anammox and long-read studies, resetting the agent memory before each run. We assessed agreement in the principal biological findings, variation in the computational workflows and the occurrence of execution and methodological faults. Although the runs used the same inputs and evaluation conditions, the agent could select different analytical procedures, allowing us to examine whether these differences affected the resulting scientific conclusions.

The principal findings were consistent across the three runs of each study, despite differences in workflow implementation. In the anammox analysis, all runs recovered the same set of MAGs (pairwise Jaccard index, 1.0), and the estimated abundances of the five reported anammox populations varied by no more than 1.2 percentage points between runs (Table 3). The core workflows were similar, but abundance estimation differed between mapped-read counting and CoverM, while functional annotation used Prokka-derived gene names in one run and eggNOG-mapper in the other two. In the long-read analysis, the three runs recovered all 12 published resistance gene variants and identified 18 positive individuals after pre-enrichment, with identical sensitivity and specificity against the culture-based reference. Direct-stool detection identified 8 positive individuals in every replicate. The contig annotation step also varied, using ResFinder in two runs and ABRicate in one. These observations indicate that variation in the selected computational procedures did not substantially alter the principal biological outcomes (Table 4).

**Table 4.** Reproducibility and execution reliability of MetaLM-Agent across independent runs. Each study was reproduced three times with agent memory reset between runs. The table reports biological outcome consistency, workflow variability and logged execution failures, excluding methodological errors. Deviations from published results are distinguished from inter-run variability.

| **Evaluation** | **Anammox cultures** | **Long-read stool** |
|---|---|---|
| Replicates | 3 | 3 |
| Reference recovery | 14/14 MAGs in every replicate | 12/12 gene variants and 25/25 per-person calls in every replicate |
| Cross-run consistency | Identical MAG sets (Jaccard = 1.0) | Identical positive sets in both conditions (Jac-card = 1.0) |
| Quantitative variation | ≤1.2 percentage points in reported anammox abundances | None in positive calls (8 direct, 18 pre-enriched in every replicate) |
| Workflow variation | Abundance estimation; functional annotation | Contig annotation |
| Execution faults | 2 across three replicates | 2 across three replicates |
| Residual discrepancy | *B. sapporoensis*: 23.2–24.4% versus 37% pub-lished | 11/11 contig-based locations matched; 1 read-only location not resolved |

Beyond the consistency observed across independent runs, the analyses revealed differences in specific outputs relative to the published studies. In the anammox analysis, the estimated abundance of *Brocadia sapporoensis* ranged from 23.2% to 24.4%, compared with 37% in the original study. MetaLM-Agent also consistently recovered 12 additional MAGs beyond the published inventory, alongside all 14 reference MAGs. In the long-read analysis, all three runs reproduced the plasmid or chromosomal locations of the 11 genes represented on assembled contigs, while the location of one gene supported only by read-level evidence remained unresolved. Overall, these results demonstrate consistent recovery of the principal biological findings across independent executions, with specific quantitative and genomic localization differences relative to the published analyses (Tables 4 and 3).

MetaLM-Agent also demonstrated its ability to detect and recover from execution and methodological errors. Across the six repeated anammox and long-read analyses, four execution faults were recorded, including assembly time-limit violations and a failed genome-quality assessment script, all of which were resolved through the agent’s correction loop. In the second anammox replicate, the agent additionally detected and automatically corrected an incorrect KEGG identifier used for *nirS* annotation, recovering the expected nitrite reductase gene pattern. In the resistome analysis, the framework handled 69 recorded faults across five cohorts, including execution failures, parameter errors, time-limit violations and methodological errors. Together, these findings demonstrate the framework’s capacity for automated error recovery and methodological correction while maintaining consistent recovery of the principal biological findings across independent executions.

### 3.4 Domain specialization matters most when methodological guidance is reduced

The preceding analyses established that MetaLM-Agent could reproduce published findings across distinct metagenomic applications, but did not isolate the contribution of its specialized language model. We therefore compared MetaLM with its untuned parent model, Apertus-8B, and a general-purpose frontier model, DeepSeek-V4-Pro, while keeping the agent architecture, available tools, execution environment, validation procedures and retry limits unchanged. The anammox study was evaluated under two levels of methodological guidance: a detailed prompt specifying the principal analysis steps and tools, and a reduced-guidance prompt providing the research objective, sequencing data and expected outputs without prescribing an analytical workflow. The long-read study was evaluated under reduced guidance. The complete prompts are provided in Supplementary Sections S13.1–S13.3.

All nine configurations completed their computational pipelines and produced the requested outputs. Scientific reproduction, however, differed between models and prompting conditions (Supplementary Section S13.6). Under detailed guidance, all three models reproduced the principal findings of the anammox study. When methodological guidance was reduced, MetaLM and DeepSeek-V4-Pro recovered the published anammox findings, whereas untuned Apertus-8B did not recover the reference genomes required to reproduce the reported abundance and functional profiles. In the long-read analysis, MetaLM recovered the principal published findings, while both comparison models failed to meet the reproduction criteria.

The long-read failures arose from different decisions concerning reads aligned to closely related *bla*_CTX-M_ alleles. DeepSeek-V4-Pro discarded ambiguously aligned reads when determining gene-family presence, despite the prompt specifying that such reads should contribute to family-level detection, leading to missed positive samples. Untuned Apertus-8B correctly detected the gene families but aggregated alignment scores across near-identical alleles supported by the same noisy reads, favouring incorrect variant assignments and recovering only 3 of the 12 published variants. In the anammox analysis, the failure of untuned Apertus-8B occurred during genome recovery, preventing the subsequent abundance and functional comparisons. Thus, although all configurations completed execution, differences in methodological decision-making determined whether the generated workflows met the predefined reproduction criteria. The executed workflows and detailed analysis of these failures are provided in Supplementary Section 13.4 and Supplementary Section S13.6.

The comparison between MetaLM and untuned Apertus-8B provides the most direct evidence for the contribution of domain adaptation, as the two models share the same architecture and differ in their metagenomics-specific fine-tuning. Both reproduced the anammox study when the analytical procedure was specified, whereas only MetaLM succeeded under reduced guidance. MetaLM also reproduced the long-read study, for which the base model failed at allele resolution. Together, these comparisons support the contribution of domain adaptation to the selection and application of metagenomic methods, particularly when less procedural guidance is provided. Under reduced guidance in the anammox study, MetaLM used 2.12 million input tokens and 27 model calls, compared with 4.69 million tokens and 33 calls for DeepSeek-V4-Pro, which also reproduced the published findings. Runtime, model calls and token consumption are reported in Supplementary Section S14.

## 4 Discussion

The development of scientific agents offers new opportunities to translate research questions into executable computational analyses, particularly in domains such as metagenomics, where workflow construction requires specialized methodological knowledge. Our findings demonstrate that domain-specific language-model adaptation can improve the performance of a relatively small model, while integration with an execution-grounded agentic framework enables the autonomous generation and execution of metagenomic workflows. Across three published studies spanning distinct sequencing technologies and analytical objectives, MetaLM-Agent consistently recovered the principal biological findings using independently generated workflows. These results highlight the potential of combining domain specialization with agentic execution to advance the automation, accessibility and reproducibility of metagenomic analysis.

The model-level results highlight the importance of training-data composition. Increasing the stringency of instruction filtering did not consistently improve performance, whereas configurations incorporating frontier-model-generated instruction data achieved the strongest reference-based scores. This suggests that the diversity and instructional content of the training examples may be more important than increasingly restrictive quality selection alone. Metagenomic reasoning encompasses heterogeneous tasks, including conceptual explanation, tool selection, troubleshooting and multi-step workflow design, for which useful examples may not conform to a single measure of instruction quality. However, the training configurations also differed in adapter capacity and data composition, making it difficult to determine how much of the improvement came from knowledge distillation alone. The results therefore support the value of targeted instruction-data design without establishing an optimal strategy for domain adaptation.

The distinction between reference-based similarity metrics and LLM-as-a-judge evaluations was also evident in the model performance rankings. Using reference-based similarity metrics, MetaLM outperformed comparable-scale models and all larger general-purpose models. However, in the LLM-as-a-judge evaluation, frontier models received higher overall scores, while MetaLM maintained an advantage over comparable-scale baselines. These differences reflect what each method measures. Reference-based metrics assess how closely a response matches a specific reference answer, whereas LLM judges evaluate broader aspects of response quality. Since scientific questions can have multiple valid answers, differences in wording, length, and level of detail can affect reference-based scores. MetaLM’s shorter responses may also have contributed to its higher similarity scores. Model comparisons are further complicated by differences in model size and pretraining data, particularly for proprietary models whose training data are not fully disclosed. Overall, these findings highlight the importance of combining reference-based metrics, LLM-as-a-judge assessments, and execution-based evaluations to obtain a more complete picture of model performance in scientific applications.

The benefits of domain specialization varied across task types, with MetaLM showing particularly strong improvements over comparable-scale models on conceptual and workflow-design questions. These results are promising for metagenomic analysis, where solving a research problem requires not only domain knowledge but also the ability to select appropriate tools, organize analytical steps, and make methodological decisions that affect biological results. However, strong performance on question-answering benchmarks does not necessarily demonstrate that a model can make these decisions correctly when working with real sequencing data. We therefore extended our evaluation beyond the benchmark by integrating MetaLM into an agentic framework and assessing whether it could independently generate and execute workflows that reproduce findings from published metagenomic studies.

The three reproduction studies extended the evaluation across distinct analytical settings. In the resistome analysis, MetaLM-Agent recovered the direction and significance classification of case–control associations across five cohorts, including the reference-negative cohort. In genome-resolved metagenomics, it recovered the published anammox genomes and principal functional characteristics, while the long-read analysis reproduced the increase in resistance gene detection following culture pre-enrichment and recovered the reported gene variants. These results show that the framework can support workflows spanning read-level quantification, genome reconstruction and resistance gene localization. Across these distinct applications, MetaLM-Agent successfully generated and executed independent analytical workflows while recovering the principal biological findings reported in the original studies. Despite differences in analytical objectives, sequencing technologies, and methodological guidance, the framework successfully adapted its workflows to the requirements of each study. This highlights the potential of agentic systems to support flexible, question-driven metagenomic analysis beyond the execution of predefined pipelines.

Repeated execution provided further evidence of the consistency of MetaLM-Agent across independently generated workflows. The anammox and long-read analyses recovered the principal published findings in all three runs, despite variations in tool selection and analytical procedures. Quantitative differences from the reference studies were observed, notably in the estimated abundance of *Brocadia sapporoensis*, while the genomic location of one resistance gene remained unresolved because of insufficient assembly support. Nevertheless, these differences did not alter the principal biological conclusions, and the framework demonstrated the ability to detect and correct execution and methodological errors, including an incorrect KEGG identifier during functional annotation. Together, these findings demonstrate that MetaLM-Agent can consistently recover principal biological findings across independently generated workflows, even when analytical procedures differ, while detecting and correcting errors during execution.

The controlled backbone comparison provides evidence that domain adaptation contributes to scientific task completion beyond the agent architecture itself. MetaLM and untuned Apertus-8B share the same underlying model architecture, allowing the contribution of metagenomics-specific fine-tuning to be examined while keeping the agent graph, tools and execution conditions fixed. When the anammox workflow was specified in detail, both models reproduced the published findings. Under reduced methodological guidance, MetaLM succeeded whereas the untuned model failed to recover the reference genomes. A similar difference was observed in the long-read analysis, where MetaLM reproduced the principal findings, while the comparison models encountered different methodological difficulties. DeepSeek-V4-Pro excluded ambiguously aligned reads from gene-family detection, leading to missed positive samples. In contrast, untuned Apertus correctly detected the target resistance gene families but misidentified most of the individual gene variants. Together, these findings support the contribution of domain adaptation to methodological decision-making and successful scientific task completion, particularly when analytical workflows are not fully prescribed.

MetaLM-Agent is complementary to established bioinformatics workflow systems rather than a replacement for them. Galaxy, Nextflow and Snakemake provide mature mechanisms for organizing and executing computational analyses [6–8], whereas the principal contribution of the agent is to assist with translating scientific objectives into executable analytical procedures and revising operations in response to execution feedback. Beyond generating and executing workflows, MetaLM-Agent demonstrated the ability to autonomously detect and correct execution and methodological errors through iterative feedback. These findings highlight the importance of integrating automated validation and self-correction mechanisms into agentic bioinformatics systems to improve the reliability of computational analyses. Taken together, these findings demonstrate the potential of combining domain-specialized language models with execution-grounded agentic frameworks to support complex metagenomic analyses. By integrating domain-specific reasoning, automated workflow generation, execution feedback and iterative self-correction, MetaLM-Agent extends conventional workflow automation toward systems capable of translating scientific objectives into executable analyses. This approach offers a promising direction for reducing the technical barriers to metagenomic research while maintaining transparency and researcher oversight of analytical procedures.

## 5 Conclusion

This study provides evidence that domain-specialized language models, when integrated with execution-grounded agentic frameworks, can support metagenomic analysis beyond conventional question answering and code generation. The findings highlight an important distinction between successfully executing a computational workflow and producing scientifically meaningful results. Across diverse metagenomic applications, MetaLM-Agent recovered principal findings from published studies using independently generated workflows, while repeated analyses demonstrated consistency in biological outcomes despite variations in computational procedures. More importantly, comparisons under reduced methodological guidance suggest that domain adaptation can improve the analytical decisions made by an agent, rather than merely its ability to generate technically executable commands. These results open new opportunities for developing domain-specialized agentic systems in bioinformatics. Future work could investigate how to balance system guardrails with the continually expanding range of available tools to ensure the consistency and reproducibility of autonomously generated workflows while preserving the flexibility needed for diverse metagenomic analyses. More broadly, MetaLM represents a step toward a new paradigm of bioinformatics in which researchers can express scientific objectives in natural language while computational agents translate them into traceable, executable analyses. By making the instruction dataset, specialized model, and agentic framework openly available, this work provides a foundation for investigating how domain knowledge, autonomous execution, and scientific validation can be combined to make advanced metagenomic analysis more accessible, reproducible, and reliable.

## Supplementary information

Supplementary information accompanies this article and comprises Supplementary File 1 (Supplementary Material.pdf), containing Sections S1–S14, additional methods, results, tables and figures, and Supplementary File 2 (sources_manifest.csv), documenting the datasets used in this study and their provenance.

## Acknowledgements

We thank Fatima Ezzahra Rekkass for her valuable contribution to the initial data collection.

## Data & Code availability

The MetaGen-Inst dataset, the independent 240-item metagenomics benchmark, MetaLM-Agent source code, model adapter weights, and evaluation scripts and configurations are available at https://github.com/Bioinformatics-UM6P/MetaLM.

