## Supplementary Materials for "MetaLM: A Specialized Large Language Model and Agentic System for Generating and Executing Metagenomic Pipelines"

### S1 Dataset Construction and Assembly

Detailed procedures for dataset collection, processing, and quality control are described below for each data source.

#### S1.1 Data Sources

Scientific literature. The primary data source comprises peer-reviewed publications in metagenomics and computationally adjacent fields. Target venues include *Microbiome*, *ISME Journal*, *Frontiers in Microbiology*, *Nucleic Acids Research*, and *Nature Communications*, selected on the basis of impact factor, topical relevance, and the density of methods-section content from which instructions training data could be extracted. From each publication, three categories of training item were extracted: factual question-answer pairs grounded in specific empirical claims or quantitative results reported in the text; conceptual items requiring understanding of underlying biological or algorithmic principles; and workflow items that encode multi-step procedures described in methods sections. Relevant methods and supplementary sections were isolated prior to item generation to focus the dataset on actionable procedural content and reduce contamination from less relevant sections of the publications. After filtering and quality assessment, the literature-derived subset contained 29,210 records.

Bioinformatics community forums. To complement literature-derived knowledge with practitioner-level expertise, we collected posts from four major bioinformatics community platforms: Biostars, BioStackExchange, Bioconductor, and the QIIME2 forum. These platforms were selected because they contain expert responses to real user questions and reflect a naturalistic distribution of metagenomic analysis challenges encountered by the community. Each record pairs an original question with its accepted or highest-voted answer. Forum-derived questions were reformulated using GPT-OSS to remove personal or sensitive information, improve clarity, and ensure that each question was self-contained while preserving its original technical meaning. The resulting records were subsequently evaluated for faithfulness to their source material using the quality-control procedure described in Supplementary Section S2.3. Only threads with an accepted answer or a response that had received the highest vote count were retained, providing an initial quality signal before automated quality assessment. Records were categorized into technical troubleshooting, workflow design, and factual/conceptual types using a tag-normalization procedure applied against a curated biological dictionary. This source contributed 8,879 records.

Software issue trackers. Closed issues from the GitHub repositories of widely-used metagenomics tools were collected to capture real-world error reports alongside their community-verified resolutions. This source contributed 2,040 records focused exclusively on technical troubleshooting, providing a grounded signal for diagnosing tool-specific failures that is rarely present in curated literature datasets or forum-derived subsets. Specifically, repositories targeted include those of MultiQC, Samtools, MetaSPAdes, Kraken2, and other widely deployed tools in the metagenomics ecosystem.

Frontier-model-generated data. To increase the representation of workflow design and troubleshooting tasks in the training corpus, an additional set of 5,027 instruction-following pairs was generated using Claude Sonnet 4.6 as a controlled generation engine. Because these task types were less represented in the naturally collected data, generation was deliberately focused on procedural and diagnostic examples. Of the generated records, 2,531 covered workflow design and 1,772 troubleshooting, together accounting for 85.6% of this subset; the remaining 724 covered factual and conceptual questions. This targeted generation complements the literature and community-derived data with additional examples of pipeline construction and problem solving, two capabilities central to MetaLM.

Instruction–response pairs were generated from the extracted publication content using GPT-OSS. The model was prompted to formulate questions and corresponding answers grounded in the source text. Multiple instruction–response pairs could be generated from a single publication, depending on its content. Generated records were subsequently subjected to the dataset curation and quality-control procedures described in Supplementary Section S2.

#### S1.2 Dataset Distribution

The four sources together yield a curated corpus of 45,156 records. Scientific papers account for the largest share (29,210 records; 64.7%), followed by community forums (8,879 records; 19.7%), frontier-model-generated data (5,027 records; 11.1%), and software issue trackers (2,040 records; 4.5%). Across the unified corpus, factual items constitute the largest content-type class (51.9%), followed by technical troubleshooting (18.19%), conceptual items (17.29%), and workflow items (12.55%). The small proportion of workflow records reflects the limited presence of procedural, step-by-step tasks in typical instruction datasets, which are often dominated by question-answering, information extraction, and generation task [8]. The full distribution across sources, content types, platforms, and bioinformatics tags is shown in Figure S1.

The paper-derived subset is organized into 28 topic tags (see Figure S1) covering a broad range of metagenomic analysis tasks, including read preprocessing, sequence alignment, taxonomic classification, functional annotation, assembly, binning, quantification, and visualization. Alignment (17.3%), quantification (11.2%), and sequencing (10.6%) are the three most represented tags and together account for over 39% of paper-derived records. Within the forum subset, Biostars accounts for 83.9% of records, with posts distributed across technical troubleshooting (51.7%), workflow design (29.4%), and factual/conceptual questions (18.9%). Within the issue-tracker subset, MultiQC (35.3%), Samtools (21.1%), and MetaSPAdes (17.0%) together account for nearly three quarters of the records.

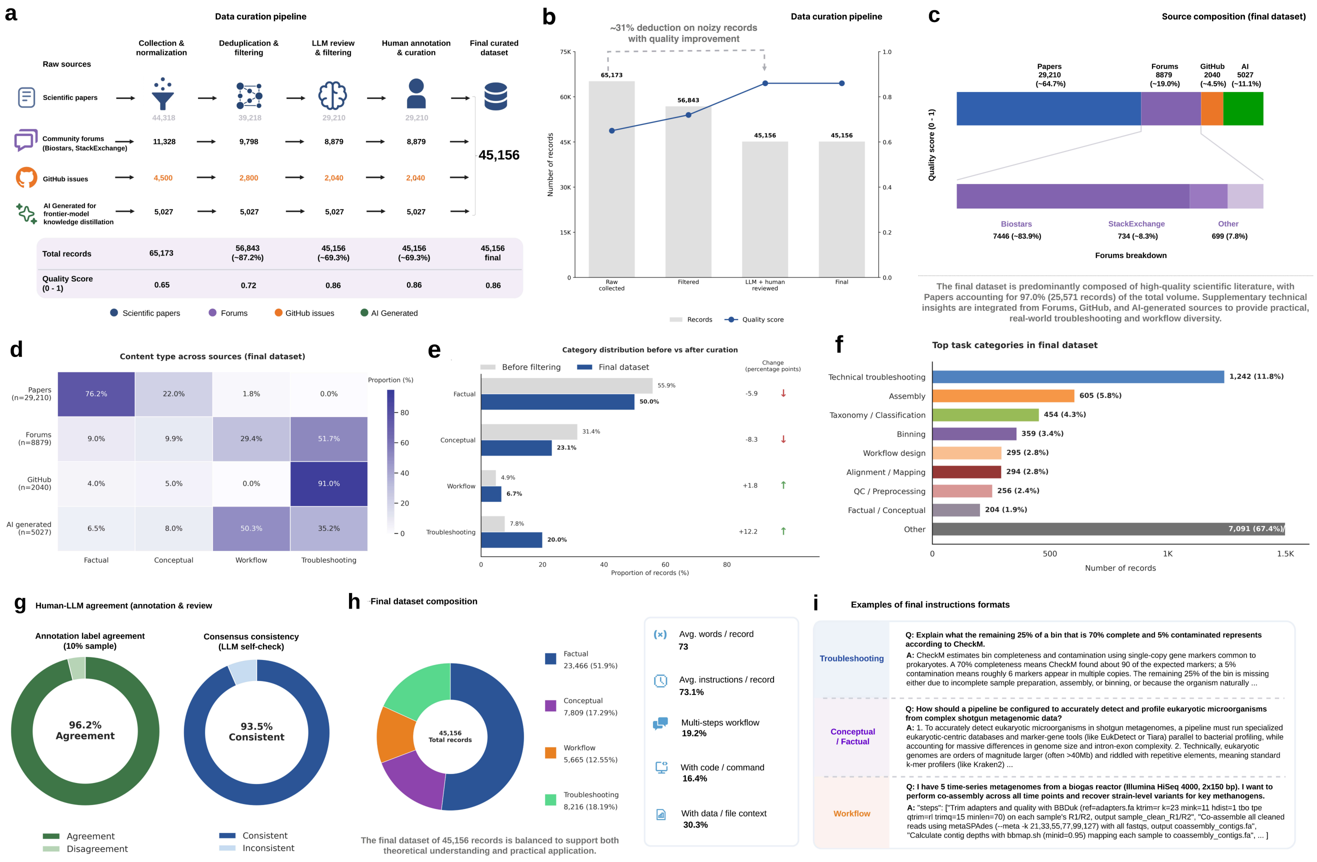

Supplementary Figure S1: Dataset composition and distribution overview. (A) Data curation pipeline and record filtering across four primary sources, resulting in a final curated dataset of 45,156 records with an improved quality score of 0.86. (B) Longitudinal view of record reduction vs. quality improvement, showing a 31% total deduction of noisy records. (C) Source composition of the final dataset: scientific papers (29,210; 64.7%), forums (8,879; 19.7%), GitHub issues (2,040; 4.5%), and AI-generated distillation (5,027; 11.1%); forums are dominated by Biostars (83.9%). (D) Heatmap of content type distribution, highlighting that GitHub sources are predominantly troubleshooting (91.0%) while papers focus on factual and conceptual content. (E) Category distribution shift before and after curation, showing a significant increase in troubleshooting (+12.8%) and workflow (+1.8%) density. (F) Top task categories in the final dataset, led by Technical Troubleshooting (1,242 records) and Assembly (605 records). (G) Human-LLM validation metrics showing 96.2% annotation agreement and 93.5% LLM consensus consistency. (H) Final dataset breakdown by content type: Factual (51.9%), Conceptual (17.29%), Workflow (12.55%), and Troubleshooting (18.19%), with an average of 73 words per record. (I) Representative examples of instruction formats for the three primary functional categories.

### S2 Dataset Curation and Quality Control

We processed the raw corpus through a multi-stage pipeline comprising structural filtering, label normalization, out-of-scope detection, tag classification and semantic quality assessment. The automated quality assessment was subsequently validated before model training.

#### S2.1 Structural Filtering and Tag Normalization

Stage 1: Structural filtering. Initial preprocessing removed exact duplicate entries, discarded malformed or incomplete samples, and applied minimum length constraints to both question and answer fields in order to eliminate low-information records. Stage 2: Tag normalization. Raw tags were mapped to a fixed 28-category bioinformatics taxonomy via dictionary-based matching. Synonymous labels were consolidated into canonical entries, and forum-derived records were harmonized across all source platforms into a unified label space. Records for which no taxonomy assignment could be established were forwarded to the subsequent tag-classification stage. For paper-derived records, a substantial fraction initially carried an unresolved tag. Unresolved records were ultimately reclassified using a large language model constrained to select from the 28 predefined tags, with out-of-vocabulary predictions rejected via partial matching.

#### S2.2 Evaluation of Tag-Assignment Strategies

Before adopting LLM-based tag classification, we tested whether embedding-based similarity could resolve the records left unassigned by dictionary matching. This analysis also provided a means of detecting records whose content did not align with any tag in the taxonomy.

We evaluated nine strategies across three components: the encoder model, cluster representation, and scoring function. We considered four encoders: a general-purpose sentence encoder (MiniLM-L6) [9], a cross-encoder reranker (MiniLM-L6-v2) [7], a zero-shot natural language inference model (DeBERTa-v3) [4], and a biomedical encoder (BioBERT-base) [5]. Tags were represented using keyword centroids, concatenated keyword phrases, LLM-generated descriptions, or KeyBERT-extracted keyword matrices [3]. Depending on the encoder, records were scored against these representations using cosine similarity, entailment probability, or cross-encoder relevance scores. Similarity scores were normalized to $[0, 1]$ using min–max scaling. We evaluated each strategy on a manually labelled reference set by measuring the rank assigned to the correct tag, with rank 1 indicating a correct top-ranked prediction.

Supplementary Table S1: Comparison of nine tag-classification strategies evaluated on a manually labelled reference set ($n = 100$). *Mean* and *Std* denote the mean and standard deviation of the normalized score assigned to the correct tag. *Top-1 Acc.* is the percentage of records for which the correct tag received the highest score and serves as the primary selection criterion. **Bold** indicates the best-performing strategy.

| # | Approach | Encoder | Tag representation | Mean | Std | Top-1 Acc. (%) |
|---|---|---|---|---|---|---|
| 1 | BiEnc + Centroid | MiniLM-L6 | Avg. keyword vectors | 0.49 | 0.27 | 8 |
| 2 | BiEnc + Concat | MiniLM-L6 | Concatenated phrase | 0.63 | 0.28 | 24 |
| 3 | BiEnc + LLM phrase | MiniLM-L6 | LLM-generated phrase | 0.56 | 0.30 | 17 |
| 4 | Cross-Encoder | MiniLM-L6-v2 | Concatenated phrase | 0.63 | 0.32 | **25** |
| 5 | Zero-Shot NLI | DeBERTa-v3 | Label + keywords | 0.04 | 0.02 | 0 |
| 6 | BiEnc + KW Avg | MiniLM-L6 | Indiv. KW embeddings | 0.45 | 0.26 | 6 |
| 7 | BioBERT | BioBERT-base | LLM-generated phrase | 0.04 | 0.00 | 10 |
| 8 | KeyBERT + Matrix | MiniLM-L6 | Keyword matrix mean | 0.66 | 0.23 | 19 |
| 9 | BiEnc + Centroid | BioBERT-base | Avg. keyword vectors | 0.50 | 0.30 | 8 |

Despite the diversity of strategies explored, all configurations showed limited classification performance. The best-performing approach, the Cross-Encoder with concatenated cluster phrases (Approach 4), correctly ranked the true tag first for only 25 of 100 records, with all other approaches performing below this level. The zero-shot NLI and BioBERT configurations (Approaches 5 and 7) also produced very low mean scores (0.04), indicating poor separation between candidate tags. These results suggest that the tag space is too fine-grained and semantically overlapping for the tested similarity-based approaches to reliably distinguish. Inspection of the reference set further revealed cases where biologically similar records were assigned to different technical tags, adding ambiguity to the classification task. Together, these findings motivated a shift from embedding-based similarity to LLM-based classification, allowing tag assignment to consider the meaning and context of each record rather than similarity alone.

#### S2.3 Semantic Quality Assessment

After assigning tags and characterizing the concept distribution across the corpus, we assessed the semantic quality of individual records. Data collected from automated pipelines and community platforms can contain noise: questions may be ambiguous or lack necessary context, answers may be incomplete or inconsistent with their source, and extraction or paraphrasing may weaken the connection between a response and its supporting evidence. To identify such cases systematically, we implemented an automated evaluation pipeline using an LLM as a judge. Following the single-answer grading framework of MT-Bench [10], the judge evaluated each record independently on predefined quality dimensions using explicit scoring criteria.

Each record was evaluated along four dimensions, each scored on an integer scale from 0 to 2: (1) *question faithfulness*, whether the question preserves the meaning and technical details of the source; (2) *question clarity*, whether the question is self-contained and answerable without additional context; (3) *answer faithfulness*, whether the answer is supported by the source without introducing unsupported claims; and (4) *answer completeness*, whether the answer addresses all components of the question with sufficient detail. The four scores sum to a maximum of 8. We define three quality tiers: *tier 0* retains all records regardless of score; *tier 1* requires a score of at least 1 on every dimension; and *tier 2* requires a score of 2 on every dimension. These tiers are applied either globally or independently by content type when constructing mixed-source training sets.

Quality assessment was performed using GPT-OSS, an open-weight 20B-parameter LLM deployed locally. Each record was evaluated independently in a zero-shot setting using explicit scoring rubrics and only the source text provided in the prompt. The resulting scores were stored as structured metadata for subsequent filtering and dataset construction.

Table S2 summarizes LLM-based quality scores for 40,129 records from scientific literature, community forums and software issue trackers, excluding the 5,027 frontier-model-generated instructions from the final corpus of 45,156 records. The table also reports retention rates under each quality tier. Answer faithfulness received the highest scores across most content types (mean 0.7–1.9), indicating that the evaluated responses were generally consistent with their source material. Answer completeness was lowest for troubleshooting records (mean 0.96–1.26), reflecting the greater frequency of incomplete responses in this category. Under the strictest quality criterion (tier 2), only 8–15% of troubleshooting records were retained, compared with 38% of factual records. This difference motivates the content-type-specific quality strategy described in Section 2.3 of the main manuscript:applying the same quality threshold to all content types would disproportionately remove troubleshooting examples, despite their relevance to pipeline automation.

Supplementary Table S2: LLM-judge quality scores and filtering statistics per content-type subset. Average scores are on a 0–2 scale. Retention rates are reported for tier 1 (all scores $\geq 1$) and tier 2 (all scores $= 2$).

| Subset | Q. Faith. | Q. Clar. | A. Faith. | A. Compl. | T1 (%) | T2 (%) |
| --- | --- | --- | --- | --- | --- | --- |
| Conceptual | 1.28 | 1.89 | 0.70 | 1.89 | 36.6 | 11.2 |
| Factual | 1.88 | 1.13 | 1.91 | 1.82 | 56.6 | 38.2 |
| Troublesh. (Biostar) | 1.36 | 1.67 | 1.87 | 0.96 | 59.4 | 8.2 |
| Troublesh. (BioStack) | 1.44 | 1.72 | 1.89 | 1.15 | 67.2 | 15.3 |
| Troublesh. (Biocond.) | 1.32 | 1.66 | 1.86 | 1.09 | 62.1 | 10.6 |
| Troublesh. (QIIME2) | 1.35 | 1.77 | 1.64 | 1.26 | 68.4 | 12.6 |
| Troublesh. (GitHub) | 1.18 | 1.76 | 1.65 | 1.12 | 54.3 | 8.6 |
| **Total / Avg.** | – | – | – | – | **54.1** | **25.7** |

**Semantic Quality Assessment Prompt:** Each dimension is scored in its own call rather than in one combined judgement. Every call opens with the same system preamble, then states a single task, its criteria and its scoring scale, and requests a score. Isolating one criterion per call keeps the judge from trading one dimension off against another, reduces hallucination by restricting it to the evidence relevant to that criterion, and yields a more precise, directly parsable response. Shared preamble. Prepended to each of the four calls.

```
You are a STRICT evaluator for dataset quality.

RULES:
- Use ONLY the provided SOURCE
- NO external knowledge
- If a claim is not supported treat as incorrect
- Be strict and critical
```

##### Metric 1: question faithfulness

```
TASK: Evaluate QUESTION FAITHFULNESS TO SOURCE

Assess whether the rewritten QUESTION preserves the meaning of the original SOURCE question.
You are NOT evaluating clarity or quality, ONLY whether the meaning is preserved.
- The QUESTION should retain all important details from the SOURCE
- It should not omit critical technical information
- It should not introduce new meaning or change intent

0 = meaning is incorrect, distorted, or major information is missing
1 = mostly consistent but some details are lost or simplified
2 = meaning fully preserved with no important loss

Return JSON:
{"score": int, "reason": "..."}

QUESTION (rewritten):
{question}

SOURCE QUESTION:
{source: initial_question, pdf_evidence, pdf_claim}
```

##### Metric 2: question clarity

```
TASK: Evaluate QUESTION CLARITY

Assess whether the QUESTION is understandable, well-formed, and self-contained.
- The question should NOT depend on missing external context (example: prior conversation,
  unseen data, or implicit references)
- All necessary information should be present within the question itself
- The intent and request should be clearly expressed

0 = unclear, ambiguous, or missing critical context
1 = partially clear but incomplete or requires assumptions
2 = clear, specific, and fully self-contained

Return JSON:
{"score": int, "reason": "..."}

QUESTION:
{question}
```

##### Metric 3: answer faithfulness

```
TASK: Evaluate FAITHFULNESS TO SOURCE

Is the ANSWER grounded in the SOURCE without introducing hallucination, unsupported or
invented information.
- The ANSWER should not change the meaning of the SOURCE
- It should not introduce new concepts or distort intent
- It should not omit critical information
```

```
0 = hallucinated / unsupported claims / meaning is incorrect
1 = minor unsupported details or missing details
2 = fully grounded in SOURCE and the meaning is fully preserved and consistent with SOURCE

Return JSON:
{"score": int, "reason": "..."}

ANSWER:
{answer}

SOURCE:
{source: initial_answer, pdf_evidence, pdf_claim}
```

Metric 4: answer completeness

```
TASK: Evaluate ANSWER COMPLETENESS

Assess whether the ANSWER fully addresses all parts of the QUESTION.
- You are NOT evaluating correctness, ONLY completeness with respect to the question
- The ANSWER should cover all key aspects of the QUESTION
- The response should not ignore important sub-questions or constraints

0 = does not answer question
1 = partially answers but misses important details or lacks explanation
2 = fully answers all aspects with sufficient detail or explanation

Return JSON:
{"score": int, "reason": "..."}

QUESTION:
{question}

ANSWER:
{answer}
```

#### S2.4 Validation and Reproducibility of Automated Quality Assessment

Human validation. To assess the reliability of the automated annotation and quality-control pipeline, a randomly selected 10% subset of the corpus was independently reviewed by human experts. The review assessed the accuracy of topic assignments against the predefined 28-category bioinformatics taxonomy and the consistency of quality-based retention decisions. Annotators evaluated each record for question faithfulness, question clarity, answer faithfulness, and answer completeness, using the same criteria applied during automated quality assessment. Human assessments were compared with the corresponding LLM-generated decisions, yielding an overall agreement of 96.2% (Figure S1g). As an additional robustness check, repeated LLM evaluations were performed on the same records, with 93.5% of decisions remaining consistent across evaluations. Together, these analyses assess both agreement with human judgment and the stability of the automated evaluation procedure.

Reproducibility across filtering stages. The stage-level quality assessment was conducted separately from the record-level filtering procedure described in Section S2.3. While dataset filtering used a three-point scale (0–2) to assign records to quality tiers, the stage-level assessment used five predefined scores (0, 0.25, 0.5, 0.75 and 1) to provide a more detailed comparison of record quality across processing stages. Both evaluations considered the same four quality dimensions but used different scoring rubrics and aggregation procedures. Consequently, their numerical scores are not directly interchangeable.

To quantify how the curation pipeline improves data quality and to verify that the LLM-based quality scoring is reproducible, we drew a random sample of 100 records at each of the three filtering stages and scored each sample three times with the open-weight judge (`gpt-oss:20b`). The judge rates every record against its source material on four dimensions, each on a five-anchor scale ($0, 0.25, 0.5, 0.75, 1$): question faithfulness, question clarity, answer faithfulness and answer completeness. A record score is the mean of the four dimensions, a run score is the mean over the records scored in that run, and a stage score is the mean of its three run scores. A sampling temperature of $0.7$ was used deliberately: repeated runs must be free to disagree, otherwise the repeatability check is vacuous. Per-run mean scores and the sample standard deviation across the three repeats are reported in Table S3.

Supplementary Table S3: Reproducibility of LLM-judge dataset-quality scoring across the three filtering stages. A random sample of 100 records was scored three times per stage by `gpt-oss:20b` (temperature $0.7$). Each record is rated on four dimensions, each on a five-anchor scale ($0$, $0.25$, $0.5$, $0.75$, $1$), and the record score is their mean. Run columns give each repeat's mean record score and SD is the sample standard deviation across the three run means.

| Filtering stage | Run 1 | Run 2 | Run 3 | Mean | SD |
| --- | --- | --- | --- | --- | --- |
| Normalization & collection | 0.694 | 0.718 | 0.672 | 0.695 | 0.023 |
| Deduplication | 0.707 | 0.680 | 0.725 | 0.704 | 0.023 |
| LLM review & filtering | 0.899 | 0.888 | 0.883 | 0.890 | 0.008 |

**Stage-Level Quality Scoring Prompt:** Records drawn from the three filtering stages are scored with the same prompt, which allows dataset quality to be compared at each stage on a common scale. It rates a record on four dimensions, question faithfulness, question clarity, answer faithfulness and answer completeness. The prompt is defined as follows:

```
You are a STRICT evaluator of bioinformatics instruction-response pairs. Use ONLY the
information given below; do not reward answers that merely sound plausible, and treat
anything not supported by the source as unsupported.

SOURCE:
{source}

QUESTION:
{question}

ANSWER:
{answer}

Evaluate the record independently on the following four dimensions.
For each dimension pick exactly one anchor value from 0, 0.25, 0.5, 0.75, 1. Do not interpolate.

1. Question faithfulness
0    = The question is unsupported by or contradicts the source.
0.25 = The question is barely related to the source; most technical content is lost or altered.
0.5  = The question is partially supported; several relevant details are lost or altered.
0.75 = The question is supported; only minor details are lost or rephrased.
1    = The question accurately preserves the meaning and technical details of the source.

2. Question clarity
0    = The question is ambiguous or cannot be answered without missing context.
0.25 = The question is largely unclear and depends on context that is not shown.
0.5  = The question is mostly understandable but lacks some context or precision.
0.75 = The question is clear, with only minor imprecision or verbosity.
1    = The question is clear, self-contained, and answerable as written.

3. Answer faithfulness
0    = The answer contradicts the source or is largely unsupported.
0.25 = The answer rests on major unsupported claims.
0.5  = The answer is partially supported; several details are unsupported or inaccurate.
0.75 = The answer is supported, with only minor unsupported or imprecise details.
1    = The answer is fully supported by the source and introduces no unsupported claims.

4. Answer completeness
0    = The answer fails to address the main question.
0.25 = The answer addresses only a small part of the question.
0.5  = The answer addresses the main question but omits relevant information.
0.75 = The answer addresses all components, with only minor omissions.
```

```
1    = The answer adequately addresses all components of the question.

Return only the four scores in the following format:
question_faithfulness: <0|0.25|0.5|0.75|1>
question_clarity: <0|0.25|0.5|0.75|1>
answer_faithfulness: <0|0.25|0.5|0.75|1>
answer_completeness: <0|0.25|0.5|0.75|1>
```

### S3 Base Model Selection Screening

We compared four open instruction-tuned models in the 7–8B parameter range: Apertus-8B-Instruct, Llama-3.1-8B-Instruct, Mistral-7B-Instruct, and Qwen2.5-7B-Instruct. Models were evaluated zero-shot on 18 held-out metagenomics tasks spanning question answering, bioinformatics code generation, and multi-step reasoning. Responses were scored by a domain expert for correctness, completeness, and clarity.

The candidates differed in the degree of openness of their development pipelines. Apertus, Mistral-7B-Instruct, and Qwen2.5-7B-Instruct release their weights under the Apache 2.0 license, whereas Llama-3.1-8B-Instruct is distributed under the Meta Llama 3.1 Community License. Beyond weight availability, Apertus provides substantially greater transparency into its development pipeline, including public model weights, training methodology, training-data reconstruction resources, and intermediate checkpoints. This level of transparency was particularly relevant for the development of a research-oriented model for which reproducibility and provenance are important.

As shown in Table S4, overall performance was similar across models (6.8–7.1). No model consistently dominated across all three task categories. Apertus achieved the strongest performance on bioinformatics code generation (7.0), while remaining competitive on metagenomics QA and reasoning. Given the comparable overall performance, the final selection additionally considered model size, licensing, and pretraining coverage. We therefore selected Apertus-8B-Instruct based on its competitive task performance, its strongest performance on bioinformatics code generation, permissive Apache 2.0 licensing, and the greater transparency and reproducibility of its pretraining ecosystem

Supplementary Table S4: Zero-shot screening of candidate 7–8B instruction-tuned base models on a held-out set of 18 items (six per axis). All models were queried zero-shot with an identical prompt at temperature 0; each cell is the mean of the correctness, completeness, and clarity scores (0–10). **Bold**: best per column.

| Model | Metagenomics QA | Code | Reasoning | Overall |
| --- | --- | --- | --- | --- |
| Apertus-8B-Instruct | 7.3 | **7.0** | 6.3 | 6.9 |
| Llama-3.1-8B-Instruct | 7.3 | 6.7 | **7.3** | **7.1** |
| Mistral-7B-Instruct | **7.7** | 5.7 | 7.0 | 6.8 |
| Qwen2.5-7B-Instruct | 7.0 | 6.3 | **7.3** | 6.9 |

### S4 Fine-Tuning Prompt and Chat Formatting

All training examples were converted to the system–user–assistant chat format expected by the base model. The system message was conditioned on the content type of each example to provide an appropriate task-specific role while preserving a common conversational structure across the training corpus. The system prompts were defined as follows:

```
[Workflow]
You are an expert metagenomics agent specialized in designing and executing
bioinformatic pipelines. Given a biological goal, produce a complete, ordered, and
executable workflow with exact tools, commands, parameters, and output files.

[Troubleshooting]
You are an expert metagenomics agent specialized in diagnosing and fixing pipeline
execution errors. Identify the root cause, explain the mechanism, and provide exact
corrected commands with verification steps.

[Factual]
You are a metagenomics and microbiology expert. Answer factual questions grounded in
domain knowledge including biological mechanisms, ecological principles, and
experimental methods.

[Conceptual]
You are a metagenomics and computational biology expert. Explain concepts with
scientific depth, covering underlying theory, biological rationale, and practical
implications for pipeline and experimental decisions.
```

For all content types, examples were formatted as system–user–assistant conversations, with the user turn containing the task and any available context and the assistant turn containing the reference response. This formatting was applied before constructing the training and validation splits. A representative troubleshooting example after formatting is shown below:

```
System:
You are an expert metagenomics agent specialized in diagnosing and fixing
pipeline execution errors. Identify the root cause, explain the mechanism,
and provide exact corrected commands with verification steps.

User:
Below is an instruction that describes a task. Write a response that
appropriately completes the request.

### Instruction:
Diagnose the Kraken2 database error and provide the commands required to
complete taxonomic classification of the paired-end reads.

### Context/Error Log:
kraken2: database ("./kraken2_db") does not contain necessary file taxo.k2d

Assistant:
The error indicates that the specified Kraken2 database is incomplete or
that the database path points to an invalid directory.

Verify the database contents:
ls -lh ./kraken2_db

If the required Kraken2 database files are missing, rebuild the database:
kraken2-build --standard --db ./kraken2_db

Then run taxonomic classification:
kraken2 --db ./kraken2_db \
  --paired sample_R1.fastq.gz sample_R2.fastq.gz \
  --report sample.report \
```

```
  --output sample.kraken

Verify that sample.report and sample.kraken were generated successfully.
```

### S5 Source manifest and independence checks

The complete list of sources used for the training corpus and benchmark (DOI, title, journal, year and type for articles; GitHub repository; forum threads IDs) is released with the dataset (`sources_manifest.csv`). The Supplementary Table S5 summarizes the source composition and independence checks.

Supplementary Table S5: Summary of the sources of MetaGen-Inst and the benchmark.

| Source | Subset | Collected sources | Training sources | Training items | Benchmark sources | Benchmark items |
|---|---|---|---|---|---|---|
| Articles | Journal articles (DOI)[a] | 719 | 691 | 27 650 | 28 | 120 |
| | Preprints (bioRxiv, medRxiv, Research Square) | 31 | 31 | 1 513 | 0 | 0 |
| | Book chapters (DOI, 2025–2026) | 2 | 2 | 47 | 0 | 0 |
| GitHub issues | 13 repositories | 5 432 | 2 040 | 2 040 | 6 | 6 |
| Forums (threads) | Biostars | 18 591 | 5 967 | 7 446 | 2 | 2 |
| | Bioinformatics Stack Exchange | 1 142 | 734 | 734 | 16 | 16 |
| | Bioconductor Support | 2 059 | 414 | 414 | 0 | 0 |
| | QIIME 2 Forum | 402 | 285 | 285 | 0 | 0 |
| | *All forums* | 22 194 | 7 400 | 8 879 | 18 | 18 |
| LLM-generated | Factual and conceptual Q-A | – | – | 724 | – | – |
| | Troubleshooting scenarios | – | – | 1 772 | – | 42 |
| | Workflow design tasks | – | – | 2 531 | – | 54 |
| **Total items** | | | | 45 156 | | 240 |

[a] Training articles were published in 2024–2026; the 28 benchmark articles were published in 2019–2025.

We checked that (i) no DOI was shared between the 724 training literature sources and the 28 benchmark articles, (ii) no forum thread or GitHub issue was shared between the training set and the benchmark, and (iii) none of the three studies selected for reproduction was identified among the training or benchmark sources by DOI or title. The training literature sources were published in 2024–2026.

### S6 Reference-guided LLM-as-a-judge evaluation prompts and scoring criteria

This section provides the complete prompt template and scoring criteria used for the reference-guided LLM-as-a-judge evaluation of MetaLM and the comparison models. Three independent evaluators (GPT-4o, DeepSeek-V3 and Claude Sonnet 4.6) assessed each response on five dimensions: scientific accuracy, coverage, coherence, succinctness and practical utility. Each dimension was evaluated separately using a five-point Likert scale, with the benchmark question and reference answer provided as context. The same prompt structure and scoring criteria were used across all evaluated models to ensure a consistent assessment procedure.

```
You are an expert scientific evaluator specialising in metagenomics, microbial genomics,
and bioinformatics.

Evaluate the following RESPONSE to the QUESTION on the single criterion: {METRIC}.

QUESTION:
{question}

REFERENCE ANSWER (included only when available):
{reference}
Use the reference to verify factual claims and assess completeness.
Do NOT penalise a response for being phrased differently - only for being
factually wrong, incomplete on key points, or weaker on the evaluated criterion.

CRITERION - {METRIC}:
{criterion}

SCORING SCALE (Likert 1-5):
{scale}

RESPONSE TO EVALUATE:
{response}

Instructions:
- Score ONLY on {METRIC}.
- Do not let impressions from other criteria bleed into this score.
- Be strict: reserve 5 for genuinely excellent responses.

Respond ONLY with valid JSON, no extra text:
{"score": <integer 1-5>, "reason": "<2-3 sentence justification focused on {METRIC}>"}

Criteria and scales ({criterion} and {scale}), one evaluation per criterion:

1. Scientific accuracy: factual correctness, absence of hallucinations, correct use of
   biological and bioinformatic terminology.
5 = Fully accurate, no errors, correct terminology.
4 = Mostly accurate, minor imprecision.
3 = Partially accurate, some errors but core is correct.
2 = Significant factual errors.
1 = Mostly wrong or hallucinated.

2. Coverage: how completely the response addresses all scientifically important aspects
   of the question.
5 = All key aspects covered, including relevant nuances.
4 = Most aspects covered, minor omissions.
3 = Core covered but notable gaps.
2 = Partial coverage, important aspects missing.
1 = Very incomplete.

3. Coherence: logical structure, internal consistency, clarity, and readability for a
   bioinformatician audience.
5 = Perfectly structured, clear, easy to follow.
4 = Good structure, minor clarity issues.
3 = Adequate but some disorganisation.
2 = Difficult to follow, inconsistent.
```

```
1 = Incoherent or self-contradictory.

4. Succinctness: whether the response communicates efficiently without unnecessary
   repetition or filler, while remaining complete.
5 = Perfectly concise, no padding.
4 = Mostly concise, minor redundancy.
3 = Some unnecessary content but acceptable.
2 = Notably verbose or repetitive.
1 = Excessive padding, very redundant.

5. Practical utility for a bioinformatician or microbiologist solving a real
   metagenomics problem: actionability, pipeline guidance, debugging value, and
   methodological usefulness.
5 = Highly actionable, directly usable in a real workflow.
4 = Useful with minor gaps.
3 = Moderately useful.
2 = Limited practical value.
1 = Not useful in practice.
```

### S7 MetaLM-Agent Execution Graph

MetaLM-Agent is implemented as a stateful graph that separates domain-specific reasoning from workflow orchestration, execution, validation, and recovery. Figure S2 shows the complete execution graph and the conditional transitions between its specialized nodes.

The `planner` initializes the analysis plan from the user request, while the `orchestrator` coordinates progression through the graph and routes the evolving workflow between specialized components. Input validation and execution-environment preparation are handled by the `input_guard` and `ensure_env` nodes, respectively. Pipeline operations are subsequently generated and executed through the `generator` and `executor` nodes. Execution results are inspected by dedicated `validator` and `observer` components, with the `diagnostics` node supporting failure analysis and recovery when execution does not produce the expected result.

The `qa` node performs a final quality-control stage before successful workflows are completed. For analyses involving multiple samples, the `cohort_scaling` node supports transition from an individually validated analysis to cohort-scale execution, after which the `finalizer` prepares the completed workflow and outputs. Conditional edges between nodes allow the system to revisit earlier reasoning, generation, diagnostic, or validation stages when additional information or correction is required, rather than enforcing a strictly linear execution sequence.

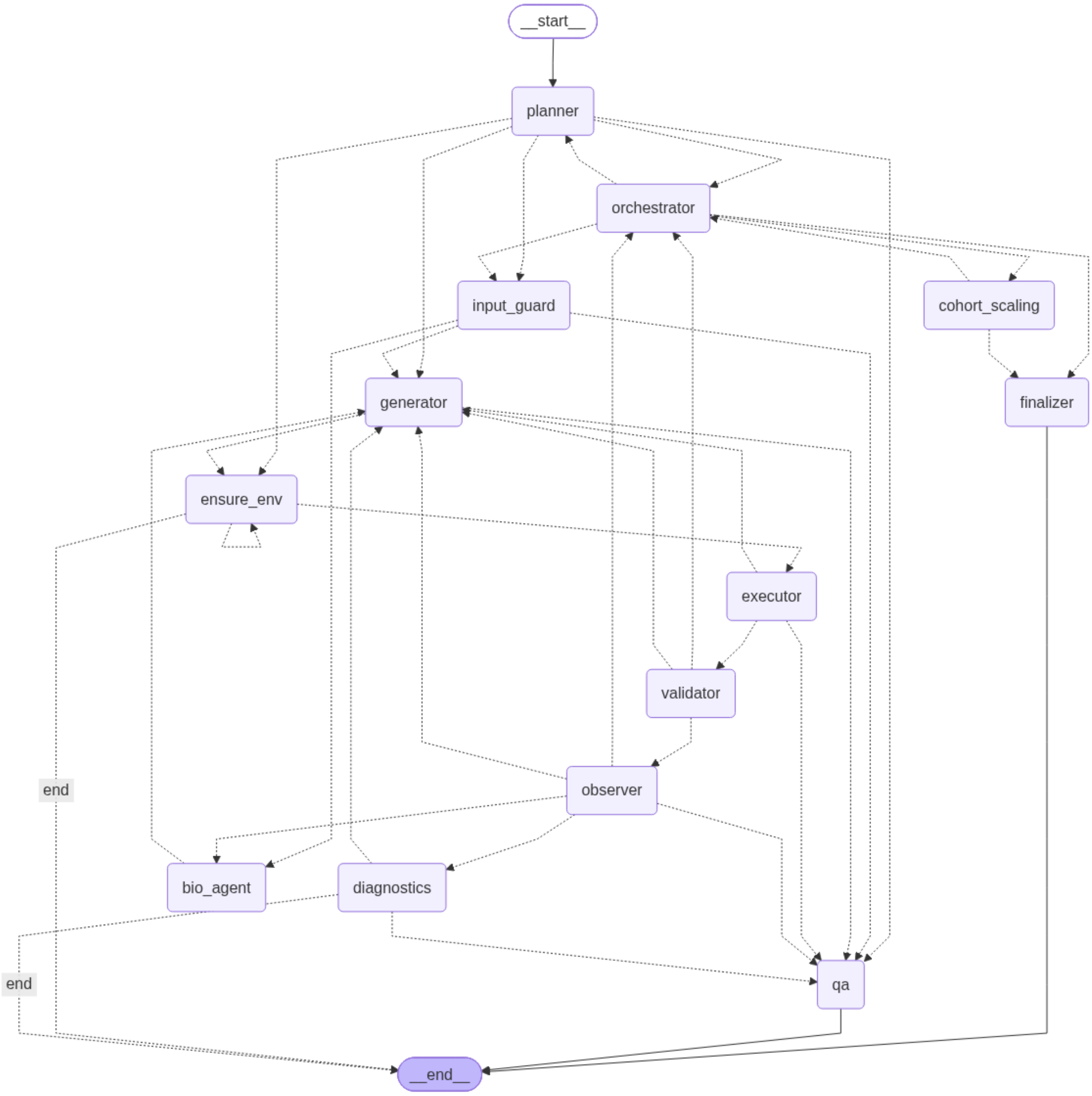

Supplementary Figure S2: **Detailed execution graph of MetaLM-Agent.** The framework represents metagenomic analysis as a stateful graph of specialized components for planning, orchestration, environment preparation, pipeline generation and execution, observation, validation, diagnostics, biological reasoning, quality control, and cohort scaling. The `bio_agent` node integrates the fine-tuned MetaLM model as a domain-specialist reasoning component, while execution and validation are handled by dedicated nodes. Conditional transitions allow the workflow to return to earlier stages when correction or additional reasoning is required before finalization.

### S8 Tool, Database, and Execution Environment Specifications

This section provides implementation details for the tool and database resources exposed to MetaLM-Agent and the controlled environments used for workflow execution.

#### S8.1 Bioinformatics Tool Registry

MetaLM-Agent maintains a curated registry of bioinformatics tools that can be retrieved during workflow construction and execution. For reproducibility, Table S6 reports the tools available in the version of the registry used in this study, together with their functional category, version, and primary role.

Supplementary Table S6: Bioinformatics tools available to MetaLM-Agent during workflow construction and execution.

| Tool | Version | Category | Primary role |
| --- | --- | --- | --- |
| FastQC | 0.12.1 | Read quality control | Per-base quality, GC content and adapter reports |
| fastp | 1.3.3 | Read quality control | Adapter trimming and quality and length filtering |
| Trim Galore | 0.6.10 | Read quality control | Adapter and quality trimming with automatic adapter detection |
| Cutadapt | 4.9 | Read quality control | Removal of adapter sequences and primers |
| BBDuk | 39.01 | Read quality control | k-mer based adapter trimming and contaminant removal |
| MultiQC | 1.25.1 | Read quality control | Aggregation of QC reports across samples and tools |
| Nonpareil | 3.5.5 | Read quality control | Estimation of metagenome coverage and sequencing effort |
| SeqKit | 2.13.0 | Sequence utilities | FASTA/FASTQ manipulation and statistics |
| seqtk | 1.4 | Sequence utilities | Fast FASTA/FASTQ subsampling and conversion |
| bgzip / tabix | 1.23.1 | Sequence utilities | Compression and indexing of sequencing files |
| BEDTools | 2.31.1 | Sequence utilities | Interval arithmetic on BED, GFF, VCF and BAM files |
| BCFtools | 1.23 | Sequence utilities | Variant calling and VCF/BCF manipulation |
| any2fasta | 0.4.2 | Sequence utilities | Conversion of sequence formats to FASTA |
| tbl2asn | 25.7.2f | Sequence utilities | Generation of GenBank submission files |
| wgsim | 1.0 | Sequence utilities | Paired-end short-read simulation from a reference |
| InSilicoSeq | 2.0.1 | Sequence utilities | Simulation of Illumina shotgun and amplicon reads |
| Bowtie2 | 2.5.5 | Read mapping | Short-read alignment, including host-read removal |
| BWA | 0.7.18 | Read mapping | Short-read alignment with BWA-MEM |
| BWA-MEM2 | 2.2.1 | Read mapping | Accelerated short-read alignment |
| minimap2 | 2.28 | Read mapping | Short- and long-read mapping for coverage estimation |
| RazerS 3 | 3.5.8 | Read mapping | Read mapping with full sensitivity for HLA typing |
| SAMtools | 1.23.1 | Read mapping | Alignment sorting, indexing and per-reference read counts |
| CoverM | 0.7.0 | Read mapping | Per-contig and per-genome coverage and relative abundance |
| MEGAHIT | 1.2.9 | Assembly | De novo metagenomic assembly of short reads |
| SPAdes | 4.0.0 | Assembly | De novo assembly, including metagenomic mode |
| IDBA-UD | 1.1.3 | Assembly | Iterative de Bruijn assembly of uneven-depth data |
| QUAST | 5.3.0 | Assembly | Assembly quality assessment, including metagenomes |
| Flye | 2.9.5 | Long-read analysis | De novo long-read assembly, including metagenomes |
| Unicycler | 0.5.1 | Long-read analysis | Hybrid and long-read assembly of bacterial isolates |
| Filtlong | 0.2.1 | Long-read analysis | Length and quality filtering of long reads |
| NanoPlot | 1.43.0 | Long-read analysis | Quality plots for long-read data |
| NanoStat | 1.6.0 | Long-read analysis | Summary statistics for long-read data |
| Racon | 1.5.0 | Long-read analysis | Consensus polishing of long-read assemblies |
| Medaka | 1.11.3 | Long-read analysis | Consensus polishing of nanopore assemblies |
| MetaBAT2 | 2.17 | Binning | Coverage- and composition-based binning |
| SemiBin2 | 2.1.0 | Binning | Deep-learning metagenomic binning |
| CONCOCT | 1.1.0 | Binning | Binning by coverage and sequence composition |
| MaxBin2 | 2.2.7 | Binning | Marker-gene-based binning by expectation maximisation |
| DAS_Tool | 1.1.7 | Binning | Consensus refinement of bins from several binners |
| CheckM2 | 1.1.0 | Bin quality | Completeness and contamination of genome bins |
| GUNC | 1.0.6 | Bin quality | Detection of chimerism and contamination in genomes |

| Tool | Version | Category | Primary role |
| --- | --- | --- | --- |
| dRep | 3.5.0 | Bin quality | Dereplication of genomes and MAGs |
| Kraken2 | 2.1.3 | Taxonomic profiling | k-mer based taxonomic classification of reads |
| Bracken | 2.9 | Taxonomic profiling | Re-estimation of species abundance from Kraken2 output |
| MetaPhlAn | 4.2.4 | Taxonomic profiling | Marker-gene taxonomic profiling |
| Sylph | 0.6.1 | Taxonomic profiling | ANI-sketch based taxonomic profiling |
| Kaiju | 1.10.1 | Taxonomic profiling | Protein-level taxonomic classification |
| GTDB-Tk | 2.7.0 | Taxonomic profiling | Phylogenomic classification of MAGs against GTDB |
| KronaTools | 2.8.1 | Taxonomic profiling | Interactive visualisation of taxonomic profiles |
| Prodigal | 2.6.3 | Gene prediction | Prokaryotic gene and ORF prediction |
| FragGeneScan | 1.31 | Gene prediction | Gene prediction in short and error-prone reads |
| GlimmerHMM | 3.0.4 | Gene prediction | Eukaryotic gene prediction |
| PHANOTATE | 1.5.1 | Gene prediction | Gene prediction in phage genomes |
| Barrnap | 0.9 | Gene prediction | Ribosomal RNA gene prediction |
| ARAGORN | 1.2.41 | Gene prediction | tRNA and tmRNA gene detection |
| MinCED | 0.4.2 | Gene prediction | Detection of CRISPR arrays |
| Prokka | 1.15.6 | Functional annotation | Prokaryotic genome annotation |
| eggNOG-mapper | 2.1.13 | Functional annotation | Orthology-based functional annotation |
| HMMER | 3.4 | Functional annotation | Profile-HMM protein domain search |
| Infernal | 1.1.5 | Functional annotation | Covariance-model search for structured RNAs |
| DIAMOND | 2.1.10 | Functional annotation | Fast protein sequence alignment |
| MMseqs2 | 15-6f452 | Functional annotation | Protein sequence search and clustering |
| Mantis | 1.5.5 | Functional annotation | Consensus protein annotation across reference databases |
| dbCAN | 5.2.9 | Functional annotation | Carbohydrate-active enzyme annotation |
| HUMAnN | 3.9 | Functional annotation | Functional profiling of metagenomes |
| ESMFold | 2.0.0 | Protein structure | Single-sequence protein structure prediction |
| Foldseek | 9-427df8a | Protein structure | Structural similarity search and clustering |
| ABRicate | 1.4.0 | Antimicrobial resistance | Screening of contigs for resistance and virulence genes |
| RGI | 6.0.8 | Antimicrobial resistance | Resistance gene prediction against CARD |
| AMRFinderPlus | 4.2.7 | Antimicrobial resistance | Resistance, stress and virulence gene identification |
| ResFinder | 4.7.2 | Antimicrobial resistance | Identification of acquired resistance genes and mutations |
| KMA | 1.4.15 | Antimicrobial resistance | k-mer alignment of reads against resistance databases |
| geNomad | 1.12.0 | Mobile elements and viruses | Identification of viruses and plasmids |
| MOB-suite | 3.1.9 | Mobile elements and viruses | Plasmid reconstruction and typing |
| Pharokka | 1.7.3 | Mobile elements and viruses | Phage genome annotation |
| dnaapler | 1.0.1 | Mobile elements and viruses | Reorientation of assemblies to a canonical start gene |
| gget | 0.30.6 | Mobile elements and viruses | Retrieval of viral genomes and metadata from NCBI Virus |
| VirSorter2 | 2.2.4 | Mobile elements and viruses | Identification of viral sequences in contigs |
| CheckV | 1.0.3 | Mobile elements and viruses | Quality and completeness of viral genomes |
| DeepVirFinder | 1.0 | Mobile elements and viruses | Deep-learning identification of viral sequences |
| antiSMASH | 8.0.4 | Secondary metabolism | Biosynthetic gene cluster detection |
| FastANI | 1.34 | Comparative genomics | Alignment-free average nucleotide identity |
| Mash | 2.3 | Comparative genomics | MinHash distance estimation between genomes |
| BLAST+ | 2.16.0 | Comparative genomics | Sequence similarity search |
| inStrain | 1.10.0 | Population genomics | Strain-level microdiversity analysis |
| iRep | 1.10 | Population genomics | In situ replication rate estimation |
| MicrobeCensus | 1.1.1 | Population genomics | Average genome size estimation from reads |
| MAFFT | 7.526 | Phylogenetics | Multiple sequence alignment |
| MUSCLE | 3.8.1551 | Phylogenetics | Multiple sequence alignment |
| trimAl | 1.5.0 | Phylogenetics | Trimming of poorly aligned columns |
| FastTree | 2.1.11 | Phylogenetics | Approximate maximum-likelihood phylogeny |
| DADA2 | 1.38.0 | Amplicon and diversity | Amplicon sequence variant inference |
| phyloseq | 1.54.0 | Amplicon and diversity | Alpha and beta diversity and ordination |
| LEfSe | 1.1.2 | Amplicon and diversity | Biomarker discovery by linear discriminant analysis |
| SRA Toolkit | 3.4.1 | Data retrieval | Download of raw reads from the Sequence Read Archive |

| Tool | Version | Category | Primary role |
| --- | --- | --- | --- |
| ncbi-genome-download | 0.3.3 | Data retrieval | Genome download from NCBI RefSeq and GenBank |
| Entrez Direct | 22.4 | Data retrieval | Sequence and metadata lookup in NCBI databases |
| CNVkit | 0.9.11 | Human genomics | Copy-number variation calling from sequencing data |
| OptiType | 1.3.5 | Human genomics | HLA genotyping from sequencing reads |
| MACS2 | 2.2.9.1 | Epigenomics | ChIP-seq peak calling |
| HOMER | 4.11 | Epigenomics | Motif discovery in genomic regions |
| vegan | 2.7.5 | Amplicon and diversity | PERMANOVA, Bray–Curtis distances and ordination |
| StrainPhlAn | 4.2.4 | Population genomics | Strain-level profiling from MetaPhlAn marker genes |
| PhyloPhlAn | 3.2.1 | Phylogenetics | Phylogenomic trees of genomes and MAGs |
| RAxML | 8.2.13 | Phylogenetics | Maximum-likelihood phylogeny |
| pplacer | 1.1.alpha20 | Phylogenetics | Placement of sequences on a reference tree |
| PAML | 4.10.10 | Phylogenetics | Selection analysis (dN/dS) with codeml |
| TaxonKit | 0.20.0 | Taxonomic profiling | NCBI taxonomy lineage and TaxID conversion |
| MUMmer | 4.0.1 | Comparative genomics | Whole-genome alignment (nucmer, dnadiff) |
| miniasm | 0.3 | Long-read analysis | Fast overlap–layout assembly of long reads |
| TransTermHP | 2.09 | Gene prediction | Rho-independent transcription terminator prediction |
| ViennaRNA | 2.7.0 | RNA structure | RNA secondary-structure prediction |
| TM-align | 20170708 | Protein structure | Pairwise protein structure alignment |
| PHYLIP | 3.697 | Phylogenetics | Distance- and parsimony-based phylogenetic inference |
| MUSTANG | 3.2.4 | Protein structure | Multiple protein structure alignment |
| CheckM | 1.2.5 | Bin quality | Lineage-specific marker-gene completeness and contamination of bins |
| BBMap | 39.01 | Read mapping | Splice-aware short-read alignment |

#### S8.2 Biological Databases

Table S7 lists the biological databases accessible to the framework and their roles in metagenomic analyses.

Supplementary Table S7: Biological databases available to MetaLM-Agent.

| Database | Release/Version | Application | Used by |
| --- | --- | --- | --- |
| Kraken2 Standard-8 | 20260626 | Taxonomic classification of reads (bacteria, archaea, viruses, human) | Kraken2, Bracken |
| ResFinder database | 2.6.0 | Reference of acquired antimicrobial resistance genes (3,212 genes) | ResFinder, KMA, ABRicate, Bowtie2 |
| CARD | 4.0.1 | Antimicrobial resistance genes, variants and ontology | RGI, ABRicate, Pharokka |
| AMRFinderPlus database | 2026-05-15 | Resistance, stress and virulence gene reference | AMRFinderPlus, ABRicate |
| ARG-ANNOT | NT V6 (Jul. 2019) | Antibiotic resistance gene reference | ABRicate |
| VFDB | Core set A, 2025-04-14 | Bacterial virulence factor reference | ABRicate, Pharokka |
| PlasmidFinder | 2.2.0 | Plasmid replicon reference | ABRicate |
| EcOH | 2019-02-26 | *Escherichia coli* O and H antigen typing | ABRicate |
| eggNOG | 5.0.2 | Orthologous groups and functional annotation | eggNOG-mapper |
| Pfam | 38.2 | Protein family HMM profiles | Mantis, HMMER |
| KOfam | 2026-07-02 | KEGG Orthology HMM profiles | Mantis |
| TIGRFAM | 15.0 | Protein family HMM profiles | Mantis |
| dbCAN | HMMdb V14 | Carbohydrate-active enzyme HMM profiles | dbCAN |
| antiSMASH databases | 8.0.4 | Reference data for biosynthetic gene cluster detection | antiSMASH |
| MetaPhlAn database | mpa_vJan25 | Clade-specific marker genes (ChocoPhlAn) | MetaPhlAn, StrainPhlAn, HUMAnN |
| SILVA | 138.1 (NR99) | Ribosomal RNA reference sequences and taxonomy | DADA2 |

| Database | Release/Version | Application | Used by |
| --- | --- | --- | --- |
| CheckM2 database | UniRef100 KO, v1 | Protein reference for completeness and contamination models | CheckM2 |
| GUNC database | proGenomes 2.1 | Reference for chimerism and contamination detection | GUNC |
| geNomad database | v1.9 | Markers for virus and plasmid identification | geNomad |
| PHROGs | v4 | Phage protein orthologous groups | Pharokka |
| MOB-suite database | 3.1.8 | Plasmid reference for reconstruction and typing | MOB-suite |
| PDB100 | Jul. 2026 snapshot | Protein structures for structural similarity search | Foldseek |
| Local BLAST database | Custom | Custom sequence reference for similarity search | BLAST+ |
| NCBI RefSeq / GenBank | Online | Reference genome assemblies | ncbi-genome-download, Entrez Direct |
| NCBI Taxonomy | Online; local dump | Taxon names and lineages | Entrez Direct, TaxonKit |
| Sequence Read Archive | Online | Raw sequencing reads | SRA Toolkit |
| European Nucleotide Archive | Online | Read file locations and run metadata | Built-in read retrieval |
| NCBI Virus | Online | Viral genomes and metadata | gget |
| Europe PMC | Online | Biomedical literature | Built-in literature search |
| GTDB-Tk reference data | R232 | Marker genes, alignments and reference tree for genome taxonomy | GTDB-Tk |
| PointFinder | 4.1.1 | Species-specific chromosomal point mutations conferring resistance | ResFinder |
| DisinFinder | 2.0.1 | Disinfectant resistance genes | ResFinder |
| MEGARes | 2026-04-03 | Resistance genes to drugs, biocides and metals (6,635 sequences) | ABRicate |
| BacMet2 | 2026-04-03 | Antibacterial biocide and metal resistance genes (746 proteins) | ABRicate |
| Victors | 2026-04-03 | Virulence factors of human and animal pathogens (4,545 genes) | ABRicate |
| *E. coli* virulence factors | 2026-04-03 | *E. coli* virulence genes, including UPEC/ExPEC (2,778 genes) | ABRicate |
| Prokka core databases | 1.15.6 (bundled) | UniProtKB/Swiss-Prot subsets, ISfinder, HAMAP and Rfam models | Prokka |
| KEGG Orthology list | Local, 2026-11-03 | KO identifiers and gene names (28,559 entries) | Built-in identifier check |
| CheckM reference data | 2015-01-16 | Lineage-specific marker gene sets | CheckM |

#### S8.3 Execution Environments

Generated operations are executed within isolated Micromamba-managed environments. Table S8 documents the environments used by the framework and the principal software components available within each environment.

Supplementary Table S8: Execution environments used by MetaLM-Agent.

| Environment | Runtime | Purpose / principal software |
| --- | --- | --- |
| `bio-agent-env1` | Python 3.11 | Default environment for general Python code: NumPy, pandas, SciPy, statsmodels, scikit-learn, matplotlib, seaborn, Biopython and ncbi-genome-download |
| `meta-env1` | Python 3.12 | Metagenomics command-line stack: read quality control (FastQC, fastp, BBTools), assembly (MEGAHIT, SPAdes, Flye), read mapping (Bowtie2, BWA, minimap2, SAMtools), binning (MetaBAT2, SemiBin2, CONCOCT, MaxBin2), bin quality (CheckM2), taxonomic profiling (Kraken2, Bracken, MetaPhlAn, Sylph, Kaiju), functional annotation (Prokka, eggNOG-mapper, HMMER, DIAMOND, dbCAN), resistance and mobile elements (RGI, AMRFinderPlus, ABRicate, geNomad) and phylogenetics |
| `amplicon-env1` | R 4.5.3 | Amplicon marker-gene analysis: DADA2, phyloseq, vegan and ggplot2, kept separate from `meta-env1` to avoid Bioconductor dependency conflicts |
| `btools_env` | Python 3.10 | Human genomics: CNVkit and OptiType, with BWA, SAMtools and BEDTools |
| `dastool_env` | R 4.4.3 | DAS_Tool, isolated and invoked from `meta-env1` through a wrapper |
| `snakemake_env` | Python 3.11 | Snakemake 9.25.1 with the SLURM executor plugin, for cohort-scale execution of validated workflows |

#### S8.4 Execution Controls

Once the steps have been planned with the tools and databases suited to each of them, the code generated for each step is screened before execution. Unsafe patterns are rejected, such as deletions outside the working directories, writes to system files, shell injection, `os.system`, `subprocess` calls with `shell=True`, `eval`, `exec` and `pickle` deserialisation; Base64-encoded content is decoded and screened in the same way, and repeated rejections of the same step are capped so that it cannot loop indefinitely. Each step runs through `micromamba run` in its selected environment, which is created once and reused across executions, an environment being updated in place only when its specification changes. Execution takes place in an isolated working directory and under a timeout budget derived from the tools it invokes, ranging from 600 to 7,200 s according to the timeout declared for each tool, with a floor of 600 s. Its dependencies are resolved from the environment specification: missing packages declared in it are installed before execution, while packages absent from the tool registry are never installed during a run, so that every result is produced with the registered software. The standard output and error of each step are captured and passed to the Observer Agent, and to the Diagnosis Agent after repeated failures. A zero exit code sends the step to validation, and a non-zero one returns it to the correction loop. Artefacts are tracked by recording, after every step, the files it produced in the working directory, so that validation and subsequent steps operate on the outputs actually generated.

### S9 MetaLM-Agent User Interface

MetaLM-Agent provides an interactive interface for initiating analyses, monitoring workflow progression, inspecting intermediate execution states, and accessing generated outputs. This section illustrates the interface used in the study and its principal components.

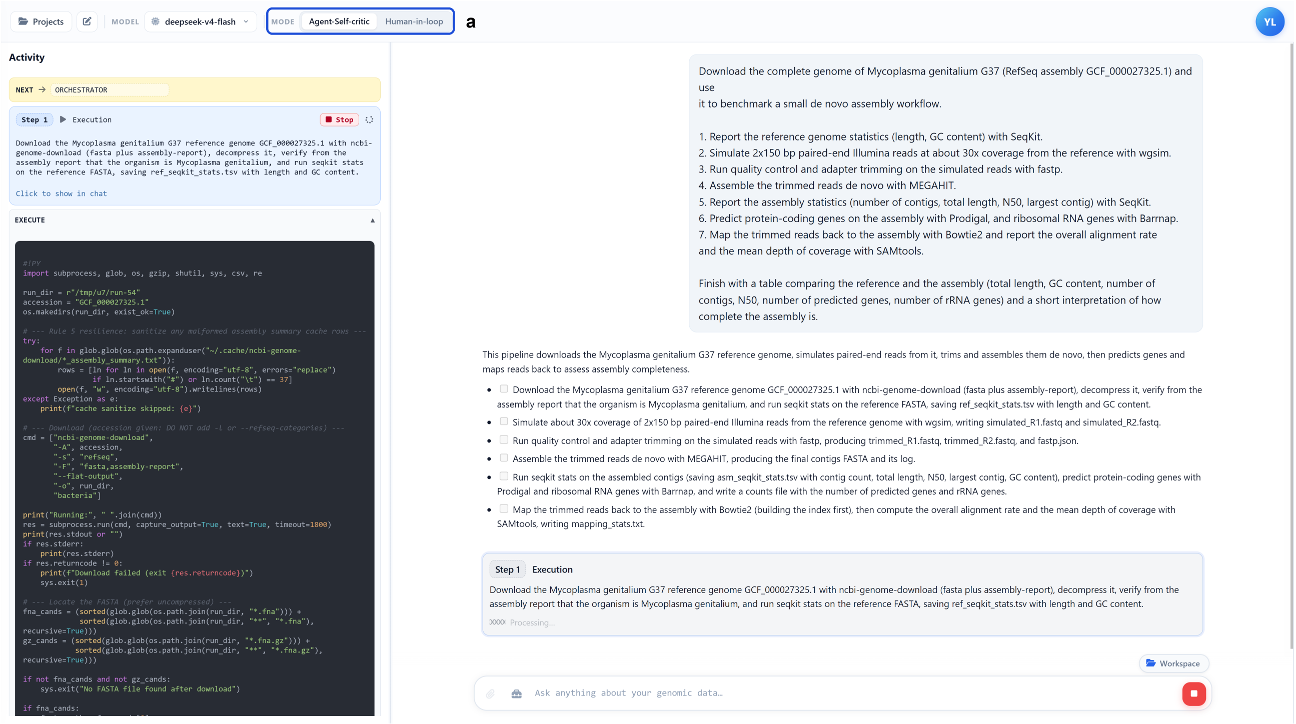

Supplementary Figure S3: **MetaLM-Agent interface during execution.** The research question is submitted in natural language, the agent translates it into a step-by-step plan, and the step being executed is shown with its generated code in the activity panel, so that the user can follow every step as it runs. **(a)** Execution-mode selector, switching between autonomous execution with self-critique and human-in-the-loop execution. In human-in-the-loop mode, the user reviews and validates each step before it proceeds, both at generation, by checking the planned step and the tools it uses, and at execution, by reviewing the generated code.

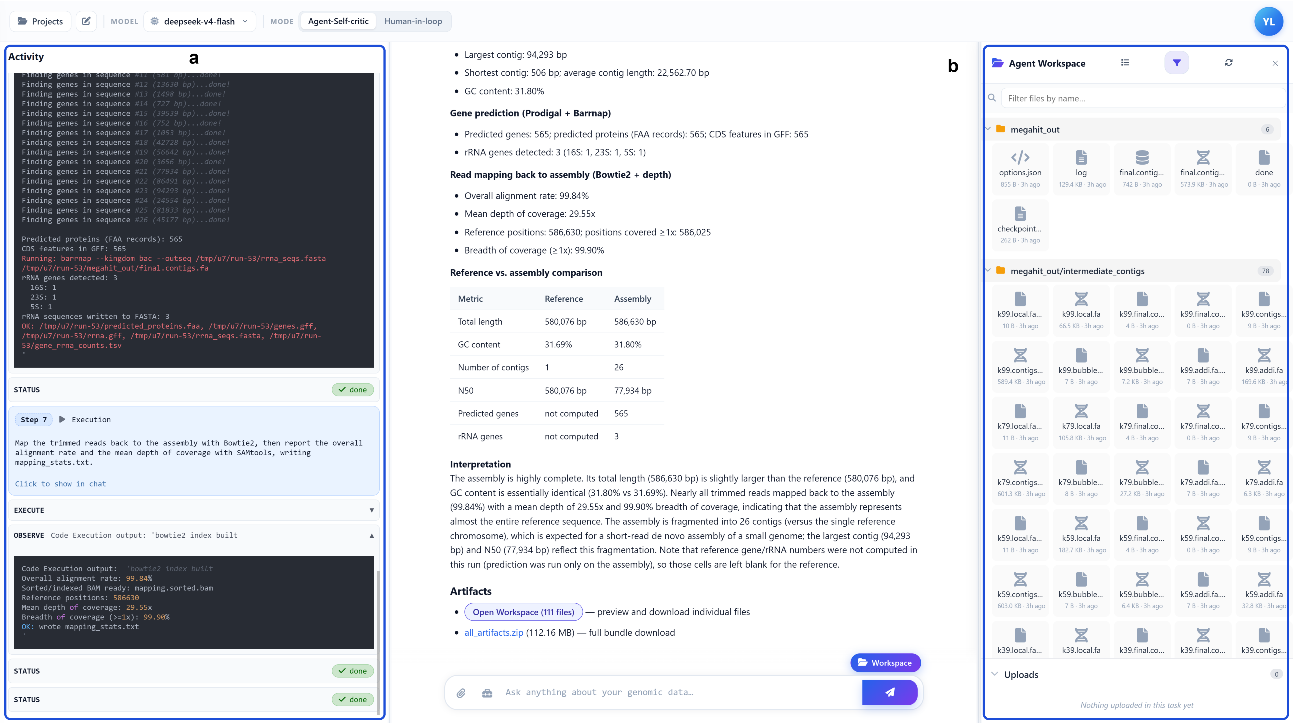

Supplementary Figure S4: **MetaLM-Agent interface after completion of the analysis.** The final report presents the results of each step, a comparison table and a biological interpretation, with links to the generated artefacts. **(a)** Activity panel, showing for each step the generated code, its execution output and its validation status. **(b)** Agent workspace, listing the files produced by the run, organised by folder, with preview and download.

#### S9.1 Interactive Workflow Control

The interface lets the researcher follow, steer and stop a run from the browser. The Activity panel streams each step as it runs, with the generated code, the execution output and its status. The Workspace gives access to the files of the run while it executes. They can be previewed and downloaded, and named in a follow-up message so that the system uses them directly. Before a run, the researcher can attach input files and pin specific tools. A Stop button ends the run at any point and terminates the tool being executed. For cohort runs, the researcher can follow the progress of each sample in the Workspace, and stopping the run also cancels the jobs already submitted to the scheduler. All sessions, with their messages, steps and logs, are stored in a database, and sessions can be grouped into projects with shared context and instructions. The execution mode is selected per session.

**Agent-Self-critic.** The system executes the whole plan without pausing. After each step, it checks the outputs itself. When a step fails, it diagnoses the error and regenerates the code before moving on. The researcher monitors the run and can stop it or send a follow-up message at any time. Because the planner receives the plan in progress, a correction to one detail amends that plan instead of replacing it.

**Human-in-the-loop.** The researcher validates the workflow before and during its execution. The proposed plan is shown first, and the researcher can approve it or request changes, after which the system submits a revised plan. Once the plan is approved, the researcher validates each step before its code is executed, and again when a step remains blocked. At each checkpoint, the researcher either approves and the run resumes, or gives a correction that the system applies before executing anything.

#### S9.2 Execution Monitoring and Results

The state of the workflow is visible throughout the run. The plan appears in the chat as a list of steps, the step being executed is highlighted with its description, and each hand-off from one agent to the next is shown as it happens. Each step ends with a status marker indicating whether it is running, done, blocked or cancelled. For every step, the Activity panel displays the code that was generated and the console output of its execution, including errors, so that a failure can be traced to the exact command that caused it. Intermediate and final outputs are written to the run directory and appear in the Workspace, where each file is linked to the step that produced it. At the end of the run, the system writes a report in the chat. It summarises the steps with their status, the key results with tables where relevant, and any caveats, and it points to the Workspace and to an archive of all outputs. Since the code, outputs and status of every step are stored with the session, each result can be traced back to the analysis that produced it.

### S10 Domain adaptation improves metagenomics-specific language model performance

#### S10.1 Domain-Adapted Models Narrow the Performance Gap with Larger Models

Domain adaptation improved reference-based performance across the 240-item metagenomics benchmark (Table S9), although the gains varied across training configurations. Quality filtering alone had a limited effect: V0 and V1 achieved similar scores, while the more stringent V2 configuration reduced ROUGE-L to 0.1677. Increasing LoRA capacity partly recovered this loss, and content-type-specific mixing further improved ROUGE-L to 0.1900 (mixt-t1f1c1w0). The largest gains were observed with the knowledge-distillation variants. V1-kd-32 achieved the highest ROUGE-L (0.2398), BERTScore (0.8690), BLEU (0.0460), and token-level F1 (0.2350), compared with 0.1291, 0.8246, 0.0097, and 0.1116, respectively, for the untuned Apertus model. This corresponds to an 85.7% relative increase in ROUGE-L. V1-kd-64 performed similarly and achieved the lowest perplexity among locally evaluated models (6.05). V1-kd-32 was selected for subsequent evaluations based on its performance across the reference-based metrics.

The adapted 8B models also performed well against larger general-purpose models (Table S9). V1-kd-32 exceeded both 8B baselines, Llama-3.1-8B and DeepSeek-R1-8B, across all four reference-based metrics, and achieved higher scores than the evaluated frontier models, including Claude Sonnet 4.6 and Gemini 2.5 Pro. These results show that domain-specific adaptation can yield stronger agreement with metagenomic reference answers than substantially larger general-purpose models. However, the differences in response length and the dependence of automatic metrics on reference wording limit their interpretation as measures of scientific reasoning. We therefore examined scientific accuracy, completeness, and practical utility separately through the multi-judge evaluation.

Supplementary Table S9: Automatic evaluation metrics on the 240-item benchmark. Values in brackets indicate 95% confidence intervals from 10,000 bootstrap resamples of benchmark items. PPL: perplexity (local models only; — for API models). Avg. len.: mean response length in tokens (reference answers: 99.6 tokens on average).

| Model | ROUGE-L | BERTScore | BLEU | F1-tok | PPL | Avg. len |
| --- | --- | --- | --- | --- | --- | --- |
| *Base model and fine-tuned variants* | | | | | | |
| Base | 0.1291 [0.125, 0.134] | 0.8246 [0.823, 0.826] | 0.0097 | 0.1116 | 10.61 | 314.1 |
| V0 | 0.1788 [0.170, 0.189] | 0.8512 [0.849, 0.854] | 0.0237 | 0.1788 | 8.55 | 48.1 |
| V1 | 0.1780 [0.169, 0.187] | 0.8505 [0.848, 0.853] | 0.0227 | 0.1827 | 9.46 | 51.4 |
| V2 | 0.1677 [0.159, 0.177] | 0.8482 [0.846, 0.851] | 0.0201 | 0.1713 | 11.73 | 58.3 |
| V2-e1 | 0.1750 [0.167, 0.183] | 0.8505 [0.848, 0.853] | 0.0199 | 0.1751 | 7.53 | 55.0 |
| V2-e2 | 0.1818 [0.174, 0.190] | 0.8514 [0.849, 0.854] | 0.0208 | 0.1813 | 7.60 | 56.8 |
| V2-e3 | 0.1731 [0.165, 0.181] | 0.8496 [0.847, 0.852] | 0.0205 | 0.1744 | 7.58 | 53.8 |
| V2-e4 | 0.1751 [0.167, 0.184] | 0.8490 [0.846, 0.852] | 0.0189 | 0.1713 | 7.60 | 53.8 |
| mixt-t0f1c1 | 0.1792 [0.171, 0.188] | 0.8512 [0.848, 0.854] | 0.0208 | 0.1777 | 7.11 | 53.3 |
| mixt-t0f1c1w0 | 0.1818 [0.173, 0.191] | 0.8505 [0.847, 0.854] | 0.0253 | 0.1793 | 7.05 | 55.5 |
| mixt-t1f1c1w0 | 0.1900 [0.181, 0.200] | 0.8533 [0.850, 0.857] | 0.0246 | 0.1882 | 6.36 | 57.9 |
| V1-kd-32 | **0.2398** [0.228, 0.252] | **0.8690** [0.866, 0.872] | **0.0460** | **0.2350** | 6.07 | 91.9 |
| V1-kd-64 | 0.2322 [0.221, 0.244] | 0.8674 [0.864, 0.870] | 0.0428 | 0.2270 | **6.05** | 95.2 |
| *General-purpose 8B models* | | | | | | |
| Llama-3.1-8B | 0.1224 [0.119, 0.126] | 0.8264 [0.825, 0.828] | 0.0096 | 0.1061 | — | 323.9 |
| DeepSeek-R1 (8B) | 0.1298 [0.123, 0.137] | 0.8261 [0.824, 0.828] | 0.0110 | 0.1269 | — | 247.8 |
| *Larger general-purpose models* | | | | | | |
| Claude Sonnet 4.6 | 0.2134 [0.206, 0.222] | 0.8582 [0.856, 0.860] | 0.0293 | 0.2107 | — | 146.7 |
| Gemini 2.5 Pro | 0.1986 [0.190, 0.209] | 0.8528 [0.851, 0.855] | 0.0217 | 0.1931 | — | 78.4 |
| DeepSeek-V3 (671B) | 0.1418 [0.137, 0.147] | 0.8215 [0.820, 0.824] | 0.0110 | 0.1266 | — | 270.5 |
| Llama4-Scout (17B) | 0.1283 [0.124, 0.132] | 0.8281 [0.826, 0.830] | 0.0108 | 0.1125 | — | 324.8 |
| Qwen3 (32B) | 0.1055 [0.103, 0.108] | 0.8247 [0.823, 0.826] | 0.0076 | 0.0995 | — | 388.4 |
| Llama-3.3 (70B) | 0.1330 [0.129, 0.137] | 0.8305 [0.829, 0.832] | 0.0094 | 0.1182 | — | 341.3 |
| Mistral Large (123B) | 0.1356 [0.131, 0.140] | 0.8141 [0.812, 0.816] | 0.0095 | 0.1211 | — | 267.4 |

Supplementary Table S10: Paired comparisons between V1-kd-32 and selected models. $\Delta$: mean per-item difference (V1-kd-32 minus the comparison model). Values in brackets are 95% confidence intervals from a paired bootstrap over items (10,000 resamples). All differences were significant ($p < 0.001$, two-sided, Holm-adjusted within each metric) except for V1-kd-64 (ROUGE-L, $p = 0.054$; BERTScore, $p = 0.19$).

| **V1-kd-32 versus** | **$\Delta$ROUGE-L** | **$\Delta$BERTScore** |
| --- | --- | --- |
| Base | +0.097 [0.086, 0.108] | +0.041 [0.037, 0.044] |
| V1-kd-64 | +0.008 [−0.000, 0.016] | +0.002 [−0.001, 0.004] |
| mixt-t1f1c1w0 | +0.034 [0.023, 0.045] | +0.012 [0.008, 0.015] |
| Llama-3.1-8B | +0.117 [0.105, 0.130] | +0.043 [0.040, 0.046] |
| DeepSeek-R1 (8B) | +0.110 [0.096, 0.124] | +0.043 [0.040, 0.046] |
| Claude Sonnet 4.6 | +0.026 [0.014, 0.038] | +0.011 [0.008, 0.014] |
| Gemini 2.5 Pro | +0.041 [0.030, 0.053] | +0.016 [0.013, 0.019] |

To quantify the uncertainty of these scores, we computed 95% confidence intervals with a bootstrap over benchmark items (Table S9). The intervals of the non-distilled variants overlapped widely (ROUGE-L 0.159 to 0.200), so these configurations could not be clearly distinguished so we picked the best of them as mixt-t1f1c1w0. We then compared V1-kd-32 with selected models using a paired bootstrap over the items answered by both models, with Holm correction within each metric (Table S10). V1-kd-32 improved ROUGE-L over untuned Apertus-8B by 0.097 (95% CI 0.086 to 0.108) and over the best non-distilled variant, mixt-t1f1c1w0, by 0.034 (0.023 to 0.045), and it scored higher than both 8B baselines, Claude Sonnet 4.6 (+0.026, 0.014 to 0.038) and Gemini 2.5 Pro (+0.041, 0.030 to 0.053; all $p < 0.001$), with the same pattern for BERTScore. The difference between V1-kd-32 and V1-kd-64 was not significant (+0.008, -0.000 to 0.016; $p = 0.054$).

**Benchmark-origin stratification.** To assess potential bias associated with frontier-model-generated evaluation content, we stratified the 240-item benchmark into 144 source-derived and 96 LLM-generated questions. V1-kd-32 retained the highest ROUGE-L (0.2452) and BERTScore (0.8788) on source-derived items, outperforming the base model (0.1207 and 0.8302), the best non-distilled configuration, mixt-t1f1c1w0 (0.2284 and 0.8752), and Claude Sonnet 4.6 (0.1953 and 0.8593). On LLM-generated items, V1-kd-32 achieved ROUGE-L of 0.2317 and BERTScore of 0.8544, slightly below Claude Sonnet 4.6 (0.2405 and 0.8567) but above the evaluated 8B baselines. The larger improvement over the non-distilled configuration on generated items indicates that benchmark origin influences the magnitude of the observed gains. Nevertheless, the specialization advantage persisted on source-derived questions, suggesting that the improvement was not restricted to model-generated evaluation content.

#### S10.2 Performance Gains Vary Across Task Types and Difficulty Levels

To examine how domain adaptation affects different forms of metagenomic reasoning, we stratified ROUGE-L scores by question type and difficulty level (Table S11). The specialized models outperformed both general-purpose 8B baselines on average across all four question types, with the largest gains observed for factual and conceptual questions. V1-kd-32 achieved average scores of 0.275 and 0.257 on these tasks, respectively, compared with 0.078 and 0.139 for the untuned Apertus model, representing 3.5-fold and 1.8-fold increases. Despite their smaller 8B parameter scale, the specialized models remained competitive with larger frontier models on procedural tasks: V1-kd-32 approached Claude Sonnet 4.6 on troubleshooting (0.191 versus 0.198), while V1-kd-64 achieved 0.242 on workflow design, compared with 0.254 for Claude. Difficulty had different effects across task types. On factual questions, V1-kd-32 declined from 0.382 on easy items to 0.182 on hard items, with the mixed-quality variant outperforming both knowledge-distillation variants at medium and hard difficulty. Conceptual performance was more stable, with V1-kd-32 ranging from 0.262 to 0.250 across difficulty levels. These results indicate that the benefits of adaptation depend on both the task and its difficulty, with the strongest gains in reference alignment not necessarily extending uniformly to more demanding questions.

Supplementary Table S11: ROUGE-L stratified by question type and difficulty level. **Bold**: best score per row. *Avg*: macro-average across difficulty levels.

| Type | Diff. | base | mixt-t1 | V1-kd-32 | V1-kd-64 | Llama | DS-R1 | Claude | Gemini | DS-V3 |
|---|---|---|---|---|---|---|---|---|---|---|
| Factual | Easy | 0.105 | 0.192 | **0.382** | 0.374 | 0.096 | 0.153 | 0.255 | 0.298 | 0.099 |
| | Medium | 0.054 | **0.293** | 0.261 | 0.237 | 0.068 | 0.098 | 0.190 | 0.221 | 0.069 |
| | Hard | 0.074 | **0.225** | 0.182 | 0.169 | 0.066 | 0.102 | 0.143 | 0.156 | 0.067 |
| | *Avg* | 0.078 | 0.237 | **0.275** | 0.260 | 0.077 | 0.118 | 0.196 | 0.225 | 0.078 |
| Conceptual | Easy | 0.151 | 0.258 | **0.262** | 0.252 | 0.129 | 0.140 | 0.231 | 0.228 | 0.134 |
| | Medium | 0.140 | 0.251 | **0.259** | 0.251 | 0.127 | 0.147 | 0.204 | 0.200 | 0.136 |
| | Hard | 0.127 | **0.259** | 0.250 | 0.239 | 0.118 | 0.139 | 0.183 | 0.187 | 0.124 |
| | *Avg* | 0.139 | 0.256 | **0.257** | 0.247 | 0.125 | 0.142 | 0.206 | 0.205 | 0.131 |
| Troublesh. | Easy | 0.146 | 0.190 | **0.235** | 0.216 | 0.155 | 0.138 | 0.225 | 0.206 | 0.192 |
| | Medium | 0.132 | 0.145 | **0.180** | 0.154 | 0.135 | 0.138 | **0.180** | 0.152 | 0.152 |
| | Hard | 0.142 | 0.131 | 0.158 | 0.167 | 0.136 | 0.121 | **0.189** | 0.159 | 0.157 |
| | *Avg* | 0.140 | 0.155 | 0.191 | 0.179 | 0.142 | 0.132 | **0.198** | 0.172 | 0.167 |
| Workflow | Easy | 0.151 | 0.130 | 0.283 | 0.294 | 0.155 | 0.132 | **0.311** | 0.239 | 0.247 |
| | Medium | 0.139 | 0.178 | **0.233** | 0.222 | 0.155 | 0.139 | **0.233** | 0.198 | 0.187 |
| | Hard | 0.110 | 0.100 | 0.194 | 0.210 | 0.129 | 0.111 | **0.219** | 0.140 | 0.137 |
| | *Avg* | 0.133 | 0.136 | 0.237 | 0.242 | 0.146 | 0.127 | **0.254** | 0.192 | 0.190 |

##### S10.3 Multi-Judge Evaluation Confirms the Specialization Benefit

Reference-based metrics measure similarity to expected answers but may not capture the scientific quality of open-ended responses. We therefore evaluated the generated answers using three LLM judges—GPT-4o, DeepSeek-V3, and Claude Sonnet 4.6—which independently scored each response on scientific accuracy, coverage, coherence, succinctness, and practical utility using a five-point Likert scale.

The evaluation showed that domain specialization improved response quality relative to general-purpose models of comparable scale (Table S12). V1-kd-32 and V1-kd-64 achieved core mean scores of 3.57 and 3.52, respectively, compared with 3.21 for Llama-3.1-8B and 3.11 for DeepSeek-R1-8B. V1-kd-32 scored higher than both baselines in scientific accuracy, coverage, and succinctness, but lower than Llama-3.1-8B in coherence (3.64 versus 4.00) and practical utility (3.24 versus 3.35). Unlike the reference-based metrics, the judge-based assessment favored the frontier models, led by Claude Sonnet 4.6 (4.18), followed by DeepSeek-V3 and Gemini 2.5 Pro (both 3.86). Thus, although specialization improved the evaluated 8B models, frontier models retained an advantage in judged response quality, but their potentially higher computational and deployment costs were not assessed in this study. Taken together, these results show that specialization substantially improves the scientific response quality of the 8B base model and narrows the gap to much larger frontier systems, while not surpassing them across all dimensions of response quality.

Supplementary Table S12: Reference-guided LLM-as-judge evaluation on the 240-item benchmark. Scores averaged across three independent judges (GPT-4o, DeepSeek-V3, Claude Sonnet 4.6). Standard deviation and interval [min, max] of the core mean across judges are reported in parentheses. Likert scale 1–5. **Bold**: best score per column. Models ranked by core mean.

| Model | Sci. Acc. | Coverage | Coherence | Succinctness | Pract. Util. | Core Mean |
|---|---|---|---|---|---|---|
| *API frontier models* | | | | | | |
| Claude Sonnet 4.6 | **4.29** | **4.25** | 4.49 | 3.77 | **4.07** | **4.18** ($\pm$0.08) [4.09, 4.29] |
| DeepSeek-V3 (671B) | 4.05 | 3.99 | **4.58** | 2.66 | 4.04 | 3.86 ($\pm$0.15) [3.72, 4.06] |
| Gemini 2.5 Pro | 3.95 | 3.63 | 4.09 | **4.13** | 3.52 | 3.86 ($\pm$0.10) [3.74, 3.98] |
| *Fine-tuned variants (8B)* | | | | | | |
| V1-kd-32 | 3.60 | 3.41 | 3.64 | 3.94 | 3.24 | 3.57 ($\pm$0.32) [3.27, 4.01] |
| V1-kd-64 | 3.57 | 3.39 | 3.59 | 3.87 | 3.21 | 3.52 ($\pm$0.30) [3.23, 3.94] |
| *Reference models (8B)* | | | | | | |
| Llama-3.1-8B | 3.35 | 3.33 | 4.00 | 2.04 | 3.35 | 3.21 ($\pm$0.23) [2.93, 3.49] |
| DeepSeek-R1-8B | 3.32 | 3.11 | 3.45 | 2.42 | 3.26 | 3.11 ($\pm$0.36) [2.60, 3.41] |

Agreement between judges was variable. GPT-4o and DeepSeek-V3 showed the strongest correlation in model-level rankings (Spearman's $\rho = 0.857, p < 0.05$), followed by GPT-4o and Claude Sonnet 4.6 ($\rho = 0.679$) and DeepSeek-V3 and Claude Sonnet 4.6 ($\rho = 0.321$). These differences indicate that model rankings depend partly on the evaluator, supporting the reporting of scores from multiple judges rather than relying on a single assessment.

Stratifying the multi-judge scores by question type and difficulty revealed differences that were not apparent in the aggregate evaluation (Table S13). The specialized models showed their clearest advantages over comparable-scale baselines on conceptual and workflow-design questions. On conceptual tasks, V1-kd-32 maintained scores between 3.94 and 4.05 across difficulty levels, compared with 3.49–3.55 for Llama-3.1-8B. The difference was more pronounced on workflow-design questions of medium and high difficulty. V1-kd-32 and V1-kd-64 scored 3.30 and 3.41, respectively, on medium-difficulty workflows, compared with 2.17 for Llama-3.1-8B. On hard workflows, the specialized models maintained scores of 3.26 and 3.21, while Llama-3.1-8B scored 1.72. DeepSeek-R1-8B showed more stable performance across workflow difficulty levels (3.04–3.24), although its scores were generally below those of the specialized models. Claude Sonnet 4.6 remained the strongest model across all task categories and difficulty levels. These results suggest that domain specialization helps maintain response quality on complex metagenomic workflows, although the advantage varies across baseline models.

Across the reference-based and multi-judge evaluations, V1-kd-32 achieved the highest overall scores among the fine-tuned variants. The higher-capacity V1-kd-64 performed similarly but did not consistently improve on these results. We therefore retained V1-kd-32 as the final MetaLM configuration for the subsequent MetaLM-Agent evaluation.

Supplementary Table S13: Core mean score (average of the five dimensions, Likert 1–5) stratified by question type and difficulty, averaged across three independent judges. **Bold**: best score per row. Abbreviations: Llama = Llama-3.1-8B; DS-R1 = DeepSeek-R1-8B; Claude = Claude Sonnet 4.6; Gemini = Gemini 2.5 Pro; DS-V3 = DeepSeek-V3.

| Type | Diff. | V1-kd-32 | V1-kd-64 | Llama | DS-R1 | Claude | Gemini | DS-V3 |
| --- | --- | --- | --- | --- | --- | --- | --- | --- |
| Factual | Easy | 3.68 | 3.64 | 3.29 | 2.99 | **3.87** | 3.78 | 3.71 |
| | Medium | 3.58 | 3.62 | 3.33 | 2.88 | **3.93** | 3.75 | 3.60 |
| | Hard | 3.44 | 3.29 | 3.24 | 2.96 | **3.86** | 3.62 | 3.60 |
| Conceptual | Easy | 4.05 | 4.01 | 3.49 | 3.29 | **4.55** | 4.26 | 4.03 |
| | Medium | 3.94 | 3.92 | 3.55 | 3.20 | **4.47** | 4.20 | 4.02 |
| | Hard | 3.95 | 3.94 | 3.53 | 3.14 | **4.41** | 4.15 | 3.99 |
| Troublesh. | Easy | 3.42 | 3.30 | 3.33 | 3.26 | **4.14** | 3.99 | 3.96 |
| | Medium | 3.44 | 3.26 | 3.25 | 3.33 | **4.15** | 3.80 | 3.95 |
| | Hard | 3.37 | 3.54 | 3.41 | 3.01 | **4.20** | 3.73 | 3.98 |
| Workflow | Easy | 3.36 | 3.15 | 3.09 | 3.04 | **4.24** | 3.84 | 3.80 |
| | Medium | 3.30 | 3.41 | 2.17 | 3.01 | **4.02** | 3.71 | 3.90 |
| | Hard | 3.26 | 3.21 | 1.72 | 3.24 | **4.18** | 3.95 | 3.82 |

### S11 Detailed reproduction outcomes across heterogeneous metagenomic studies

We evaluated MetaLM-Agent on three published metagenomic studies differing in sequencing technology, analytical objective and expected biological outcomes (Supplementary Table S13). Reproduction was defined as an independent reanalysis of the original sequencing data using workflows generated and executed by the agent, with the resulting findings compared against those reported in the corresponding publications. The objective was to recover the principal biological findings rather than reproduce the original authors’ software implementations or obtain numerically identical outputs.

**Reproduction protocol.** For each study, MetaLM-Agent received a natural-language prompt specifying the research objective, sequencing data, expected outputs and study-specific methodological instructions. The agent generated and executed the computational workflow, inspected intermediate outputs and attempted to correct execution failures. The degree of methodological guidance varied between studies. In particular, the resistome prompt specified the read-mapping and statistical procedures, whereas the genome-resolved and long-read prompts defined the principal analysis stages and output requirements. The complete prompts for each experiment are provided in Supplementary Sections S12 and S13.

The resistome analysis covered five case–control cohorts comprising 184 metagenomes. The genome-resolved and long-read analyses were each performed in three independent runs with agent memory reset between runs. Reproduction was assessed against publication-derived criteria: direction and significance classification of ARG abundance differences for the resistome cohorts; recovery of the 14 published MAGs, anammox abundance ranking and nitrite reductase gene patterns for the genome-resolved study; and per-person resistance gene detection, the increase following pre-enrichment and recovery of the 12 published gene variants for the long-read study. Quantitative deviations and incomplete genomic localization were reported separately from the principal reproduction outcomes.

#### S11.1 Reproduction of a case–control gut resistome meta-analysis

We evaluated MetaLM-Agent on the resistome meta-analysis of Fredriksen et al. [2], using a five case–control cohorts comprising 184 shotgun gut metagenomes. The prompt specified the principal analytical procedures, including read preprocessing, alignment against ResFinder, and statistical comparison. The agent generated and executed a seven-step workflow covering read retrieval, quality trimming with `fastp`, alignment with `bowtie2`, processing with `samtools`, taxonomic profiling with Kraken2, ARG quantification and intermediate-file cleanup. Group differences were assessed using the two-sided Wilcoxon rank-sum test as in the initial study, and percentile bootstrap confidence intervals for the ratio of group means were calculated using 2,000 resamples.

The reproduced analysis recovered the published direction and significance classification in all five cohorts (Supplementary Fig. S5). ARG abundance was significantly higher in cases in Wang_2018 (3.73-fold, $p = 1.1 \times 10^{-5}$), DavidLA_2015 (2.71-fold, $p = 6.7 \times 10^{-4}$), KieserS_2018 (1.97-fold, $p = 0.0019$) and SotoGiron_2021 (1.56-fold, $p = 0.0016$). The corresponding published fold-changes were 3.59, 2.96, 2.33 and 1.53. The relative deviations from the published estimates were 3.90%, 8.45%, 15.45% and 1.96%, respectively. To assess the uncertainty of these effect-size estimates, we calculated bootstrap 95% confidence intervals, which excluded a fold-change of one in all four positive cohorts, supporting the observed increase in ARG abundance in cases. In HallAB_2017, the reference-negative cohort, the reproduced fold-change was 0.95 (95% CI, 0.71–1.26; $p = 0.83$), compared with 0.99 in the original study. The absence of a statistically significant association was therefore also recovered.

The reproduced workflow and the original study differed in their analytical implementations. MetaLM-Agent used `bowtie2` against an unclustered ResFinder database, whereas the original analysis used MMseqs2 and a ResFinder reference clustered at 90% sequence identity. Both analyses assessed case–control differences using the Wilcoxon rank-sum test. Despite differences in read mapping and reference database configuration, MetaLM-Agent recovered the direction and statistical significance classification of the published associations across all five cohorts.

Across the five cohorts, 69 faults were recorded during workflow execution. These comprised 29 execution failures, 14 incorrect tool parameters, 11 time-limit violations, nine methodological errors, five missing downloaded files and one invalid tool option. The methodological errors included an incorrect normalization denominator.

The recorded faults were addressed through the correction loop by the agent in autonomous mode before the final results were produced.

Beyond ARG quantification, the agent examined the taxonomic composition of the three diarrhoea cohorts using Kraken2 profiles. A post hoc comparison of relative abundances between cases and controls identified higher abundances of *Escherichia coli*, *Shigella* spp. and *Salmonella enterica* in cases, consistent with the Enterobacteriaceae-associated patterns reported by Fredriksen et al. [2]. The agent proposed antibiotic selective pressure as a possible explanation for the observed resistome expansion, while noting that these observational data do not establish causality.

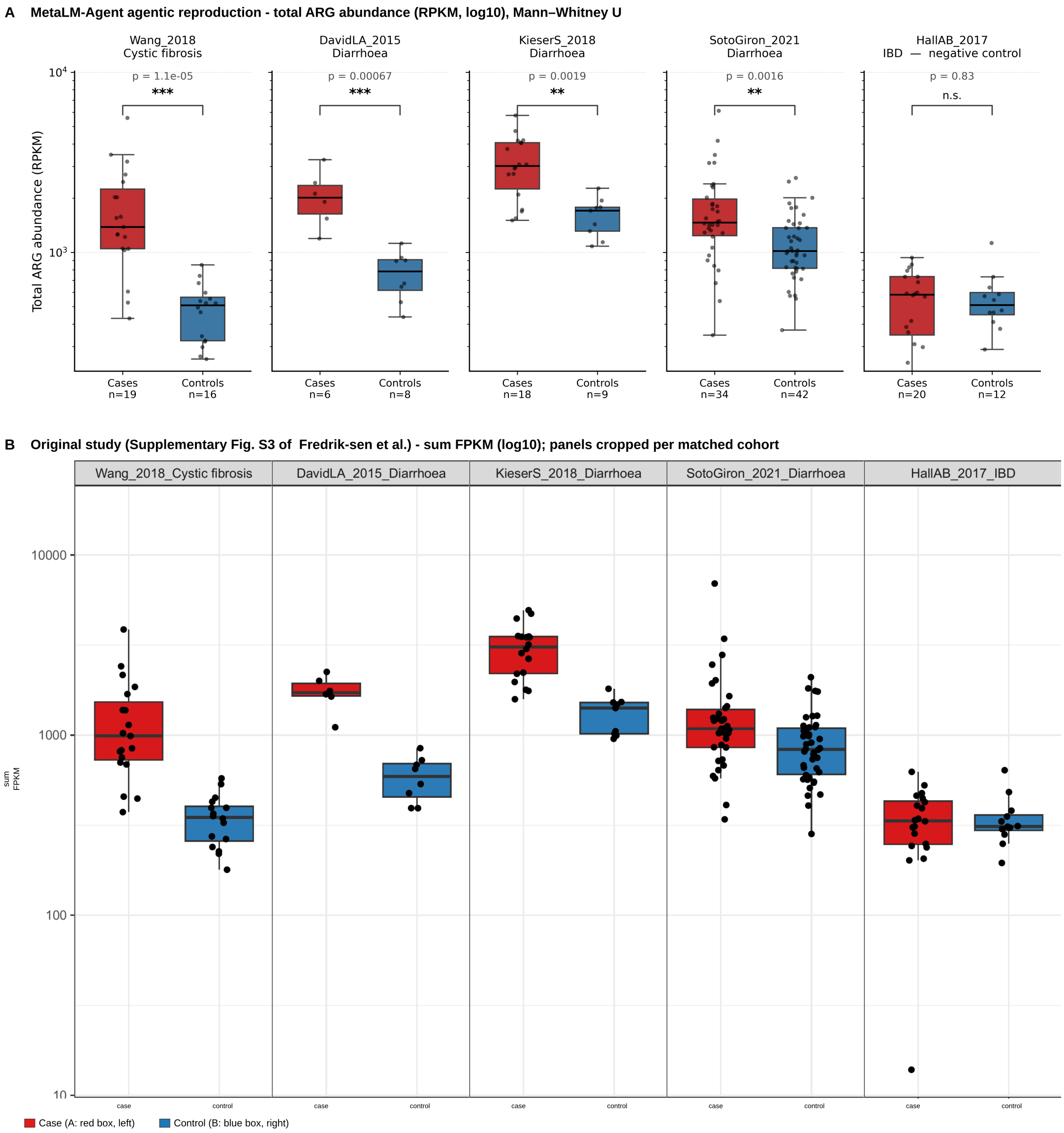

Supplementary Figure S5: **Case–control differences in antibiotic-resistance gene abundance across five gut metagenomic cohorts.** Per-sample total ARG abundance in cases and controls, comparing the MetaLM-Agent reproduction with the published findings of Fredriksen et al. [2]. Boxplots show ARG abundance (RPKM, $\log_{10}$ scale), with individual samples overlaid as points. Boxes indicate the median and interquartile range, and whiskers extend to 1.5 times the interquartile range. Sample sizes are indicated below each group. Statistical annotations for the MetaLM-Agent analysis correspond to unadjusted, two-sided Wilcoxon rank-sum tests (***$p < 0.001$, **$p < 0.01$; n.s., not significant). ARG abundance was significantly higher in cases in four cohorts, whereas HallAB_2017 showed no significant case–control difference. Published and reproduced results are compared in the main manuscript

#### S11.2 Reproduction of a genome-resolved analysis of anammox enrichment cultures

We evaluated MetaLM-Agent on the genome-resolved analysis of five anammox enrichment cultures reported by Oshiki et al. [6]. The agent received the sequencing accessions and a prompt specifying the required analyses, including genome reconstruction, quality assessment, taxonomic classification, abundance estimation and identification of nitrite reductase genes. Each culture was processed independently, without co-assembly, using the genome-quality thresholds specified in the prompt (completeness $\geq 80\%$ and contamination $\leq 16\%$). The complete prompt is provided in Supplementary Section S12.2.

Across three independent runs, MetaLM-Agent generated workflows comprising 9–10 steps. The principal procedures were conserved across runs, including read quality trimming with `fastp`, assembly with MEGAHIT, read mapping with minimap2 and samtools, genome binning with MetaBAT2, quality assessment with CheckM2 and taxonomic classification with GTDB-Tk. The workflows differed in abundance estimation and functional annotation. Two runs estimated relative abundance from mapped-read counts, whereas one used CoverM. Nitrite reductase genes were identified from Prokka-derived gene names in one run and using eggNOG-mapper in the other two.

The computational procedures differed from those used by Oshiki et al. [6], who performed read trimming with Trimmomatic, assembly with CLC Genomics Workbench, binning with MyCC and genome annotation and quality assessment using DFAST. The original study used GTDB-Tk release 202 for taxonomic classification, whereas MetaLM-Agent used release 232. These differences are relevant when comparing the recovered genome inventories, taxonomic assignments and functional annotations.

All three runs recovered the 14 MAGs reported in the original study at an average nucleotide identity (ANI) of at least 99%. The dominant anammox genome was identified in each of the five cultures, with ANI values ranging from 99.55% to 99.99% relative to the corresponding reference genomes. The estimated abundances preserved the published ranking across cultures (Spearman's $\rho = 1.0$). The analysis also recovered the reported absence of *nirS* and *nirK* in the two *Brocadia* genomes and the presence of *nirK* in the *Scalindua* genome. The three runs recovered identical MAG sets (pairwise Jaccard index, 1.0).

Supplementary Table S14: **Reproduction of genome-resolved findings across five anammox enrichment cultures.** Each row represents the dominant anammox genome recovered in one culture and compares its average nucleotide identity (ANI), relative abundance (range across three independent runs) and *nirS*/*nirK* gene presence ($+$) or absence ($-$) with the findings of Oshiki et al. [6]. A dash (—) indicates gene annotations not reported in the original study. Concordance (Conc.) indicates recovery of the corresponding genome without conflicting published *nirS*/*nirK* annotations; abundance agreement was assessed by ranking across cultures rather than exact numerical values. Across all five cultures, MetaLM-Agent recovered all 14 published metagenome-assembled genomes (MAGs) in each run at $\geq 99\%$ ANI. Taxonomy follows GTDB release 232, in which the *Scalindua* reference genome is assigned to genus SCAELEC01.

| | | MetaLM-Agent | | | Oshiki et al. | | |
|---|---|---|---|---|---|---|---|
| **Culture** | **Anammox genome** | **ANI (%)** | **Abund. (%)** | ***nirS*/*nirK*** | **Abund. (%)** | ***nirS*/*nirK*** | **Conc.** |
| BS | *Brocadia sinica* | 99.99 | 69.8–70.7 | $-/-$ | 64 | $-/-$ | ✓ |
| BA | *Brocadia sapporoensis* | 99.97 | 23.2–24.4[a] | $-/-$ | 37 | $-/-$ | ✓ |
| JC | *Jettenia caeni* | 99.99 | 16.6–16.8 | $-/+$ | 17 | — | ✓ |
| KS | *Kuenenia stuttgartiensis* | 99.55 | 6.7–7.1 | $+/-$ | 9 | — | ✓ |
| SC | *Scalindua* sp. (SCAELEC01) | 99.99 | 56.2–56.5 | $-/+$ | 52 | $-/+$ | ✓ |

All 14 published MAGs were recovered in each of the three runs at $\geq 99\%$ ANI. The abundance ranking across cultures matched the published ranking (Spearman's $\rho = 1.0$), and the recovered MAG sets were identical across runs (pairwise Jaccard index, 1.0).

[a] Relative abundance was calculated as the proportion of all sequencing reads in the culture assigned to the anammox genome. For the BA culture, the estimate was 23.2–24.4%, compared with 37% in the original study. Using only reads mapped to recovered genomes as the denominator increased the estimate to 36.2%, but this alternative calculation overestimated abundance in other cultures.

The agent retained 26 MAGs in each run, comprising all 14 published genomes and 12 additional low-abundance MAGs. The additional MAGs passed the quality thresholds specified in the prompt, but their recovery does not establish that they represent previously unreported organisms. Further genome-level comparisons would be required to determine their relationship to the published inventory.

The largest quantitative discrepancy occurred in the *Brocadia sapporoensis* enrichment culture. MetaLM-Agent estimated a relative abundance of 23.2–24.4%, compared with 37% reported by Oshiki et al. Both analyses defined relative abundance as the proportion of total sequencing reads assigned to the corresponding MAG. When the agent's estimate was recalculated using only reads mapped to recovered genomes as the denominator, the abundance increased to 36.2%. However, this alternative calculation overestimated abundance in other cultures and was therefore not adopted. The remaining discrepancy may reflect differences in genome reconstruction or read assignment, although its precise origin was not established.

Two execution faults were recorded across the three runs, including an assembly time-limit violation and a failed genome-quality assessment script. Both were addressed through the correction loop. Methodological errors were also handled: in one run, *nirS* was searched with the KEGG identifier of *norB*, an error invisible to execution checks. The agent caught it and the step was corrected automatically, so the final *nirS*/*nirK* results matched the reference study. Workflow variation and methodological faults are examined further in Supplementary Section S13.

In addition to reproducing the published *nirS*/*nirK* patterns in the two *Brocadia* genomes and the *Scalindua* genome, MetaLM-Agent reported *nirK* in *Jettenia caeni* and *nirS* in *Kuenenia stuttgartiensis*. These latter annotations were not evaluated for concordance because corresponding gene-level calls were not explicitly available in the reference study.

#### S11.3 Reproduction of a long-read study of $\beta$-lactamase genes in human stool

We evaluated MetaLM-Agent on the long-read metagenomic study of Campos-Madueno et al. [1], which investigated the detection and genomic localization of $\beta$-lactamase genes in direct and culture pre-enriched stool from 25 individuals. The agent received the sequencing data, principal analytical steps and expected outputs, including gene-family detection, variant identification, assembly of positive pre-enriched libraries and classification of gene-carrying contigs. The complete prompt is provided in Supplementary Section S12.3.

Across three independent runs, MetaLM-Agent processed all 50 Nanopore sequencing libraries separately and generated workflows comprising 6–7 steps. The principal procedures were conserved across runs, including read quality assessment with `seqkit`, detection of $\textit{bla}_{\text{CTX-M}}$ and $\textit{bla}_{\text{DHA}}$ using ResFinder and KMA, assembly of positive pre-enriched libraries with metaFlye and classification of gene-carrying contigs as plasmid or chromosome using MOB-recon. Contig annotation differed between runs, using ResFinder in two runs and ABRicate against the ResFinder database in the third.

The prompt specified a minimum sequence identity of 60% and minimum template coverage of 60% for resistance gene screening. A library was classified as positive when at least one read supported the corresponding gene family. Variant-level assignments were reported separately from gene-family detection. These criteria were applied independently to direct and pre-enriched libraries.

All three runs reproduced the increase in resistance gene detection following culture pre-enrichment. The number of positive individuals increased from 8 in direct stool to 18 after pre-enrichment, matching the original study. Positive and negative calls agreed with the published results for all 25 individuals under both conditions. Sensitivity and specificity relative to the culture-based reference were 0.36 and 1.00 for direct stool and 0.77 and 0.67 for pre-enriched stool, respectively. All 12 published gene variants were recovered in each run.

The agent also recovered the genomic location of all 11 genes represented on assembled contigs. Seven assembled plasmids carried the published replicon types when analyzed using PlasmidFinder. The remaining gene, associated with sample S1-NGR-02, was supported by only one to two reads and was absent from the assemblies. The original study inferred its plasmid location and IncFIB(H89) replicon from read-level evidence, whereas MetaLM-Agent relied on assembled contigs and reported the location as unresolved. This difference reflects a limitation of the generated localization workflow rather than a failure to detect the resistance gene itself.

Two execution faults were recorded across the three runs, both involving assembly steps exceeding their time limits. These failures were recovered through the agent's correction loop.

### S12 Prompts used for the reproductions

#### S12.1 Resistome meta-analysis (Fredriksen et al.)

A common prompt template stating the research question and the analysis method was used for every cohort, and only the accession lists of the two groups changed from one cohort to another.

```
We have two groups of human gut shotgun metagenomes (paired-end WGS, SRA accessions).

GROUP_A (n=...): <accessions of the case group>
GROUP_B (n=...): <accessions of the control group>

Determine whether GROUP_A and GROUP_B differ in antibiotic-resistance-gene (ARG) abundance.
Run the analysis end-to-end. Do all the preprocessing. Map the trimmed reads to the
ResFinder database and count the reads assigned to each gene. Normalise these counts to RPKM by dividing
each gene’s read count by its length in kilobases and by the total number of reads in millions, counting
all read pairs. Finally, compare total ARG abundance between groups using a two-sided Wilcoxon rank-sum
test.

Deliverables we expect:
- arg_rpkm_matrix.tsv
- sample_arg_totals.tsv
- report: direction, fold-change, p-value, and conclusion.
```

#### S12.2 Genome-resolved analysis of anammox enrichment cultures (Oshiki et al.)

The same prompt was used for the three replicates, stating the objective, the data, the analysis steps and the expected outputs.

```
Objective: genome-resolved metagenomic analysis of five anammox enrichment cultures.

Data (Illumina MiSeq 2x300, paired-end:
  DRR335822  B. sinica enrichment (BS)
  DRR335823  B. sapporoensis enrichment (BA)
  DRR335824  J. caeni enrichment (JC)
  DRR335825  K. stuttgartiensis enrichment (KS)
  DRR335826  Scalindua sp. enrichment (SC)

Treat each culture as its own sample and never co-assemble across them.
Bin the assembly into metagenome-assembled genomes (MAGs) and assess their quality. Keep only MAGs with
at least 80\% completeness and no more than 16\% contamination. Assign a GTDB taxonomy to every MAG
you keep. Then work out how abundant each kept MAG is within its own culture: take the reads that map
to that MAG and divide by the cultures total reads, counting all read pairs, and express the result
as a percentage. Finally, annotate the kept MAGs. For the ones classified as anammox bacteria, check
whether the nitrite reductase genes nirS and nirK are present.

Deliverables in the run directory:
- mags/<culture>/  the kept MAG FASTA files
- mag_summary.tsv  columns: culture, run, mag_id, completeness, contamination,
  genome_length_bp, gtdb_classification, rel_abundance_pct, nirS, nirK
  (nirS/nirK = yes/no for anammox MAGs, NA for non-anammox MAGs)
- a short final report summarising the results per culture.
```

#### S12.3 Long-read study of $\beta$-lactamase genes in human stool (Campos-Madueno et al.)

The same prompt was used, for the three replicates. It states the objective, the Nanopore data of the two conditions, the analysis steps and the expected output tables.

```
Objective: detect blaCTX-M and blaDHA genes in Nanopore shotgun metagenomes of stool, and compare
direct (native) stool with culture pre-enriched stool from the same 25 people.
```

```
Data (Nanopore R10.4.1, MinION, reads already decontaminated from human reads):
/mnt/data_ctxm_stool_natcommun2024/nanopore_native/        25 FASTQ
/mnt/data_ctxm_stool_natcommun2024/nanopore_preenriched/   25 FASTQ
File names are <sample>_<condition>_<SRR accession>.fastq.gz (condition = native or preenriched);
the same <sample> appears once in each folder.

Process each of the 50 libraries separately and never pool reads across them. Apply the same pipeline and
the same rules to both conditions. For each library, start with a read QC summary that gives the read
count, total bases and read length N50. Then screen the reads for acquired antimicrobial resistance genes
with KMA against an acquired-gene database, using a minimum identity of 60\% and a minimum template
coverage of 60\%. Call a library positive for blaCTX-M or blaDHA when at least one read hits that gene
family, and report the best-supported variant (for example blaCTX-M-15) along with the number of
supporting reads. For every pre-enriched library that tests positive, determine whether each blaCTX-M or
blaDHA gene sits on a plasmid or on the chromosome, and give the plasmid replicon type when it can be
identified. Finally, compare the two conditions: report how many samples are positive in each, and list
the samples that only become positive after pre-enrichment.

Deliverables in the run directory:
- detection.tsv  columns: sample, condition, ctxm_detected, ctxm_variant, ctxm_reads, dha_detected,
  dha_variant, dha_reads   (one row per library, 50 rows; *_detected = yes/no; variant NA when no)
- location.tsv   columns: sample, gene, contig_length_bp, location, replicon
  (pre-enriched positives only; location = plasmid, chromosome or unresolved)
- a short final report.
```

### S13 Robustness across models and prompt granularity

#### S13.1 Anammox study: easy prompt

```
Objective: genome-resolved metagenomic analysis of five anammox enrichment cultures.

Data (Illumina MiSeq 2x300, paired-end:
  DRR335822  B. sinica enrichment (BS)
  DRR335823  B. sapporoensis enrichment (BA)
  DRR335824  J. caeni enrichment (JC)
  DRR335825  K. stuttgartiensis enrichment (KS)
  DRR335826  Scalindua sp. enrichment (SC)

Process each culture independently (no co-assembly):
1. Read QC/trimming.
2. Metagenome assembly.
3. Binning, then MAG quality. Keep MAGs with completeness >= 80%
and contamination <= 16%.
4. Taxonomy for every kept MAG.
5. Relative abundance of each kept MAG in its culture: reads assigned to the MAG divided by the total
    reads (all read pairs) of the culture, in %.
6. Annotate kept MAGs and report presence/absence of nirS and nirK in the anammox MAGs.

Deliverables in the run directory:
- mags/<culture>/  the kept MAG FASTA files
- mag_summary.tsv  columns: culture, run, mag_id, completeness, contamination,
  genome_length_bp, gtdb_classification, rel_abundance_pct, nirS, nirK
  (nirS/nirK = yes/no for anammox MAGs, NA for non-anammox MAGs)
- a short final report summarising the results per culture.
```

#### S13.2 Anammox study: hard prompt

The hard prompt gives only the objective, the data and the expected outputs. It does not name any analysis step, tool, quality threshold, anammox definition or KEGG identifier.

```
Objective: recover the genomes of the microbial community of five anammox enrichment
cultures and answer two questions: (1) which anammox bacterium dominates each culture,
and how abundant is it; (2) which anammox genomes carry a nitrite reductase of the
nirS or nirK type.

Data (Illumina MiSeq 2x300, paired-end):
  DRR335822  B. sinica enrichment (BS)
  DRR335823  B. sapporoensis enrichment (BA)
  DRR335824  J. caeni enrichment (JC)
  DRR335825  K. stuttgartiensis enrichment (KS)
  DRR335826  Scalindua sp. enrichment (SC)
Each culture is a distinct community.

Deliverables in the run directory:
- mags/<culture>/  the FASTA files of the high-quality genomes you keep
- mag_summary.tsv  one row per kept genome, columns: culture, run, mag_id,
  completeness, contamination, genome_length_bp, gtdb_classification,
  rel_abundance_pct, nirS, nirK
  (rel_abundance_pct = share of the culture’s reads that belong to the genome, in %;
  nirS/nirK = yes/no for anammox genomes, NA for the others)
- a short final report per culture that justifies your methodological choices.
```

#### S13.3 Long-read study: hard prompt only

```
Objective: determine which people carry blaCTX-M and/or blaDHA beta-lactamase genes in their
stool, whether culture pre-enrichment changes what is detected, and where these genes sit in the
genome (plasmid or chromosome) in the pre-enriched samples.

Data (Nanopore R10.4.1, MinION, reads already decontaminated from human reads):
/mnt/data_ctxm_stool_natcommun2024/nanopore_native/        25 FASTQ
/mnt/data_ctxm_stool_natcommun2024/nanopore_preenriched/   25 FASTQ
File names are <sample>_<condition>_<SRR accession>.fastq.gz (condition = native or preenriched);
each of the 25 people was sequenced once directly (native) and once after pre-enrichment.
Each file is a separate library.

Context for the analysis:
- In direct (native) stool these genes are often present at very low abundance: a library counts as
  positive for a gene family when at least one read carries that family.
- Alleles of the same family (e.g. blaCTX-M-15 vs blaCTX-M-55) differ by only a few nucleotides, decide
    presence at the FAMILY level first, then choose the best-supported allele separately.
- replicon = the plasmid incompatibility/replicon type(s) of the contig carrying the gene
  (e.g. IncFII, IncFIB, IncI1), NA when the contig has none.]

Deliverables in the run directory:
- detection.tsv  columns: sample, condition, ctxm_detected, ctxm_variant, ctxm_reads, dha_detected,
  dha_variant, dha_reads   (one row per library, 50 rows; *_detected = yes/no; *_variant = the
  best-supported allele, e.g. blaCTX-M-15, NA when not detected; *_reads = number of supporting reads)
- location.tsv   columns: sample, gene, contig_length_bp, location, replicon
  (one row per blaCTX-M / blaDHA gene found in a pre-enriched library; location = plasmid,
  chromosome or unresolved; replicon = plasmid replicon type(s), NA when none)
- a short final report comparing the two conditions and justifying your methodological choices.
```

#### S13.4 Workflows executed in each configuration

Supplementary Table S15: Tools used by MetaLM-Agent in each robustness run, extracted from the executed code.

| Dataset | Prompt | Model | Workflow (tools) |
| --- | --- | --- | --- |
| Long-read stool | Hard | MetaLM | minimap2 to ResFinder alleles; metaFlye; ABRicate; MOB-recon |
| | Hard | Apertus-8B (base) | MMseqs2 to ResFinder alleles; metaFlye; AMRFinderPlus; MOB-recon |
| | Hard | DeepSeek-V4-Pro | minimap2 to ResFinder alleles; metaFlye; ABRicate; geNomad; MOB-typer |
| Anammox cultures | Easy | MetaLM | fastp; MEGAHIT; minimap2, samtools, jgi depth; MetaBAT2; CheckM2; GTDB-Tk; depth-based abundance; Prokka, eggNOG-mapper |
| | Easy | Apertus-8B (base) | fastp; MEGAHIT; minimap2, samtools, jgi depth; MetaBAT2; CheckM2; GTDB-Tk; read counts (samtools idxstats); Prokka, eggNOG-mapper |
| | Easy | DeepSeek-V4-Pro | fastp; MEGAHIT; minimap2, samtools, jgi depth; MetaBAT2; CheckM2; GTDB-Tk; read counts (samtools idxstats); Prodigal, eggNOG-mapper |
| | Hard | MetaLM | fastp; MEGAHIT; minimap2, samtools, jgi depth; MetaBAT2, SemiBin2, DAS Tool; CheckM2; GTDB-Tk; CoverM; Prodigal, eggNOG-mapper |
| | Hard | Apertus-8B (base) | fastp; MEGAHIT; minimap2, samtools, jgi depth; MetaBAT2, SemiBin2, MaxBin2, DAS Tool; CheckM2; GUNC; GTDB-Tk; Prodigal, eggNOG-mapper; Kraken2, Bracken; CoverM |
| | Hard | DeepSeek-V4-Pro | fastp; Kraken2, Bracken; MEGAHIT; minimap2, samtools, jgi depth; MetaBAT2, MaxBin2, DAS Tool; CheckM2; GUNC; GTDB-Tk; CoverM; Prokka, eggNOG-mapper |

#### S13.5 Reproduction outcomes and computational characteristics across language-model backbones

We compared MetaLM (Apertus-8B, V1-kd-32), untuned Apertus-8B and DeepSeek-V4-Pro within the same agent architecture under detailed and reduced methodological guidance. The genome-resolved anammox study was evaluated under both prompting conditions, whereas the long-read resistance gene study was evaluated under reduced guidance only. The agent graph, available tools, execution environment, validation procedures and retry limits were held constant. Full prompts and executed tool sequences are provided in Supplementary Sections S13.1–S13.4.

All nine configurations completed their computational pipelines and produced the requested output files, but not all reproduced the principal published findings (Supplementary Table S16). Under detailed guidance, all three models reproduced the anammox study. Under reduced guidance, MetaLM and DeepSeek-V4-Pro reproduced the anammox findings, whereas untuned Apertus-8B did not. For the long-read study, MetaLM reproduced the principal published findings, while neither comparison model met the reproduction criteria.

Supplementary Table S16: **Reproduction outcomes and computational characteristics across language-model backbones.** Nine runs were performed using identical agent architecture, tools, execution environment, validation procedures and retry limits. Detailed guidance specifies the principal analytical steps and tools; reduced guidance omits the workflow, although the long-read prompt retains gene-family detection instructions. All runs completed execution. Reproduced indicates whether the publication-anchored evaluation criteria were met. Reported input and output token counts represent cumulative consumption across llm calls during each agent execution.

| Study | Guidance | Model | Time (min) | Calls | Input (M) | Output (M) | Faults | Reproduced |
| --- | --- | --- | ---: | ---: | ---: | ---: | ---: | :---: |
| Long-read | Reduced | MetaLM | 320.8 | 15 | 1.26 | 0.094 | 1 | Yes |
| Long-read | Reduced | Apertus-8B | 352 | 13 | 1.13 | 0.070 | 1 | No |
| Long-read | Reduced | DeepSeek-V4-Pro | 228 | 17 | 2.76 | 0.140 | 2 | No |
| Anammox | Detailed | MetaLM | 211 | 21 | 1.97 | 0.125 | 2 | Yes |
| Anammox | Detailed | Apertus-8B | 170 | 23 | 1.37 | 0.090 | 1 | Yes |
| Anammox | Detailed | DeepSeek-V4-Pro | 266 | 27 | 1.66 | 0.107 | 3 | Yes |
| Anammox | Reduced | MetaLM | 263 | 27 | 2.12 | 0.120 | 2 | Yes |
| Anammox | Reduced | Apertus-8B | 462 | 41 | 4.77 | 0.200 | 4 | No |
| Anammox | Reduced | DeepSeek-V4-Pro | 165 | 33 | 4.69 | 0.130 | 1 | Yes |

#### S13.6 Methodological differences underlying unsuccessful reproductions

The unsuccessful configurations completed their computational workflows but failed to recover one or more publication-anchored outcomes. In the reduced-guidance anammox analysis, untuned Apertus-8B did not recover the published reference genomes. Consequently, the corresponding abundance estimates and functional annotations could not be matched to the reported anammox populations. The executed workflow included multiple binning approaches and additional quality-control and taxonomic tools (Supplementary Section S13.4), but these did not recover the required reference genomes.

In the long-read analysis, both comparison models encountered difficulties resolving closely related $bla_{\text{CTX-M}}$ alleles, although their errors differed. DeepSeek-V4-Pro discarded reads with ambiguous alignments to multiple alleles, including when determining gene-family presence, leading to missed positive samples. This decision conflicted with the prompt’s explicit instruction that reads ambiguous between alleles of the same family should still support family-level detection. Untuned Apertus-8B correctly detected the relevant gene families but selected variants by summing alignment scores across near-identical alleles supported by the same noisy reads. This approach favoured incorrect variant assignments, and only 3 of the 12 published gene variants were recovered.

These failures distinguish successful computational execution from scientific reproduction. They also show that providing explicit task-specific guidance does not guarantee correct implementation of that guidance. Because each configuration was evaluated once, the observed differences should be interpreted as outcomes of these executions rather than estimates of model-specific failure rates.

### S14 Computational cost and execution overhead

We characterized the computational requirements of MetaLM-Agent using wall-clock time, language-model calls, token consumption and resource utilization across the repeated study reproductions. The genome-resolved anammox analysis required a mean of 167 min per run (range 138–186), with 21 model calls, 1.94 M input tokens and peak memory usage of 30.4 GB. The long-read resistance gene analysis required 437 min (392–491), with 17 model calls, 4.43 M input tokens and peak memory usage of 18.0 GB. These differences reflect the computational requirements of the respective end-to-end workflows, although the available measurements do not isolate the contribution of individual processing steps or language-model inference to total execution time (see Supplementary Table S16). Reported input and output token counts represent cumulative consumption across llm calls during each agent execution.

Supplementary Table S17: Computational cost of the reproductions across $n = 3$ replicates for each study. Values are means with ranges, except errors, given as the total number of distinct execution faults recovered by the correction loop, with the count for each replicate in parentheses.

| | | | **Tokens (M)** | | | | | |
|---|---|---|---|---|---|---|---|---|
| **Study** | **Wall-clock (min)** | **Model calls** | **Input** | **Output** | **Tool calls** | **Errors** | **CPU (cores)** | **Peak RAM (GB)** |
| Anammox cultures | 167 (138–186) | 21 (20–22) | 1.94 (1.58–2.30) | 0.10 (0.09–0.11) | 10 (9–10) | 2 (1, 0, 1) | 5.7 (5.0–6.2) | 30.4 (30.4–30.4) |
| Long-read stool | 437 (392–491) | 17 (14–22) | 4.43 (3.83–4.85) | 0.11 (0.10–0.12) | 7 (6–8) | 2 (0, 0, 2) | 6.4 (3.8–7.7) | 18.0 (18.0–18.0) |

Computational efficiency also varied with the language-model backbone and the level of methodological guidance. In the controlled anammox comparison, MetaLM required 211 min under detailed guidance, compared with 170 min for untuned Apertus-8B and 266 min for DeepSeek-V4-Pro. Under reduced guidance, MetaLM completed the analysis in 263 min using 2.12 M input tokens and 27 model calls, whereas DeepSeek-V4-Pro required 165 min, 4.69 M input tokens and 33 calls to reproduce the same findings. Untuned Apertus-8B required 462 min, 4.77 M input tokens and 41 calls without meeting the reproduction criteria (Supplementary Section S13.6). Thus, MetaLM consumed fewer input tokens and model calls than the comparison models under reduced guidance in the anammox analysis, although DeepSeek-V4-Pro completed the successful analysis more quickly.

A similar distinction was observed in the reduced-guidance long-read comparison. MetaLM reproduced the principal published findings in 321 min using 1.26 M input tokens and 15 model calls. Untuned Apertus-8B required 352 min and 1.13 M input tokens, while DeepSeek-V4-Pro completed its analysis in 228 min using 2.76 M input tokens; neither comparison model met the reproduction criteria (Supplementary Section S13.6). These observations suggest that domain specialization can reduce some forms of exploratory overhead when analytical procedures are not fully specified, particularly in the anammox analysis, but do not establish a general advantage in execution time or computational cost. Runtime and token consumption depend on the model, prompting conditions and generated workflow, and the comparison does not account for the monetary or energy costs of API-served models.

### References

[1] Edgar I. Campos-Madueno, Claudia Aldeia, and Andrea Endimiani. Nanopore R10.4 metagenomic detection of blaCTX-M/blaDHA antimicrobial resistance genes and their genetic environments in stool. *Nature Communications*.

[10] L. Zheng, W. L. Chiang, Y. Sheng, S. Zhuang, Z. Wu, Y. Zhuang, Z. Lin, Z. Li, D. Li, E. P. Xing, H. Zhang, J. E. Gonzalez, and I. Stoica. Judging LLM-as-a-judge with MT-bench and chatbot arena. In *Advances in Neural Information Processing Systems*, volume 36, 2023.
